# STAG2-cohesin maintains enhancer coherence

**DOI:** 10.64898/2026.12.10.772900

**Authors:** Yi Chen, Jane J. Xu, Yingqian Zhan, Besmira Alija, Viviana Scoca, Rong Deng, Edna Stewart, Varun Sudunagunta, Sebastian Fernando, Amy Song, Kalliopi Chatzis, Meagan Sherlock, John Pantazi, Luminita Ruje, Hulkar Mamayusupova, Vladimir B. Teif, Eric Pietras, Richard Koche, Aaron D. Viny

**Affiliations:** Departments of Medicine, Division of Hematology & Oncology, Columbia University Irving Medical Center, New York, NY 10032, USA; Herbert Irving Comprehensive Cancer Center, Columbia University Irving Medical Center, New York, NY 10032, USA; Columbia Stem Cell Initiative, Department of Genetics & Development, Columbia University Irving Medical Center, New York, NY 10032, USA; Center for Epigenetics Research, Memorial Sloan Kettering Cancer Center, New York, NY 10065, USA; Department of Biomedical Engineering, Columbia University, New York, NY 10027, USA; Columbia University Vagelos College of Physicians and Surgeons, New York, NY 10032, USA; Department of Medicine, Massachusetts General Hospital, Boston, MA 02114, USA; School of Life Sciences, University of Essex, Colchester CO4 3SQ, UK; Department of Medicine, University of Colorado Anschutz Medical Campus, Aurora, CO 80045, USA

**Keywords:** Enhancers, enhancer coherence, cohesin, *STAG2*, hematopoietic stem and progenitor cells, IL-1 signaling, acute myeloid leukemia

## Abstract

Enhancers are defined by multiple chromatin features, yet whether these function independently or collectively as a unified regulatory state remains unknown. Here, we identify enhancer coherence, a coordinated enhancer state linking chromatin accessibility, histone acetylation, and DNA methylation. Using integrated multiomic profiling across hematopoietic differentiation, we find that loss of the cohesin subunit STAG2 disrupts enhancer coherence despite limited effects on chromosome organization. Enhancer coherence is concentrated in primitive hematopoietic populations, organized into sequence-defined regulatory modules, and preferentially engages stem-cell transcriptional programs. One coherence module links enhancer organization to inflammatory signaling and is sensitive to STAG2 loss, resulting in attenuated IL-1-responsive transcriptional programs and suppression of *IL1RAP*- and *IL18R1*-associated networks in *STAG2*-mutant AML. Restoration of STAG2 re-establishes coherence-associated enhancer states. These findings identify enhancer coherence as a previously unrecognized layer of epigenomic regulation and reveal that cohesin preserves cell identity through maintenance of coordinated enhancer states.

**Highlights:**

- Enhancer coherence links accessibility, acetylation and methylation at one enhancer
- STAG2 loss disrupts enhancer coherence; loops and boundaries move under 3%
- Coherence organizes into modules, one selectively wired to inflammatory signaling
- Reversible genetic restoration of STAG2 returns enhancer accessibility to wild type

**eTOC blurb:** Chen et al. show that chromatin accessibility, histone acetylation and DNA methylation at an enhancer behave as one coordinated state, enhancer coherence, concentrated in primitive hematopoietic progenitors. Loss of the cohesin subunit STAG2 disrupts that state while leaving chromosome organization largely intact and blunts the IL-1 response through a single coherence module. Reversible restoration of STAG2 in vivo returns enhancer accessibility to wild type.

## Introduction

Cell identity is established and maintained through the activity of distal regulatory elements that coordinate lineage-specific gene expression programs. Enhancers are commonly defined by multiple molecular features, including chromatin accessibility, transcription factor occupancy, histone modifications, and DNA methylation ^1–4^. Advances in functional genomics have enabled each of these regulatory layers to be measured at increasing resolution, leading to detailed descriptions of enhancer landscapes across development, homeostasis, and disease. Yet despite extensive characterization of individual chromatin features, it remains unclear whether enhancer-associated epigenomic layers operate independently or are coordinated as components of a unified regulatory state.

Studies of active and inactive enhancers have suggested substantial coupling between chromatin accessibility, histone acetylation, and DNA methylation. Accessible enhancers are frequently marked by H3K27 acetylation and hypomethylation ^2,5^, and enhancer silencing has been reported to be accompanied by loss of accessibility and by methylation gain ^3,5^. As shown below, the second half of that symmetry does not hold in our own data, consistent with the hypomethylation retained at dormant enhancers in adult mouse tissues ^6^. However, these observations are largely descriptive and do not address whether coordinated enhancer remodeling is actively maintained or simply reflects parallel downstream consequences of transcription factor binding and gene activity. As a result, a fundamental question remains unresolved: do enhancers possess an intrinsic regulatory state that integrates multiple epigenomic layers, and if so, what mechanisms preserve that state?

The cohesin complex provides a unique opportunity to address this question. Cohesin has been studied extensively as a structural organizer of the genome, regulating chromosome segregation, chromatin looping, and higher-order genome architecture ^7–10^. In mammalian cells, cohesin cooperates with CTCF to establish topologically associating domains and long-range chromosomal interactions that influence gene regulation ^11–16^. Mutations affecting members of the cohesin complex are among the most common lesions in myeloid malignancies, with recurrent alterations in *STAG2* occurring in myelodysplastic syndromes and acute myeloid leukemia ^17–23^. These observations have led to a prevailing view that cohesin-associated transcriptional phenotypes arise primarily through disruption of genome architecture.

However, several observations challenge a purely architectural model. Cohesin perturbation produces marked effects on cell identity and differentiation with comparatively modest structural change (Viny et al., 2015; Mullenders et al., 2015; Viny et al., 2019), whereas acute cohesin depletion leaves most transcription and the emergence of cell types largely intact despite severe structural disruption (Rao et al., 2014; Hsieh et al., 2022; Hansen et al., 2026). Most directly, cohesin is dispensable for steady-state enhancer activity yet required for inducible enhancer activity and for the inflammatory transcriptional response, and cohesin-mutant hematopoietic progenitors show reduced inflammatory gene expression and resist inflammation-driven differentiation (Cuartero et al., 2018). That work attributed failed enhancer induction largely to loss of the upstream transcription factors that activate those enhancers — the parallel-consequence model above — leaving open whether cohesin also acts at the enhancers themselves. STAG2 is a useful setting in which to ask this, because its loss is partially compensated by STAG1, which preserves boundary integrity in its absence (Viny et al., 2019). The architectural arm of the system is buffered, so enhancer-level effects can be examined without large concurrent changes in looping.

Here, we integrate chromatin accessibility, histone acetylation, DNA methylation, chromosome conformation, and transcriptional profiling to investigate how cohesin regulates enhancer state in hematopoietic stem and progenitor cells. We identify enhancer coherence, a coordinated enhancer state in which chromatin accessibility, histone acetylation, and DNA methylation respond in concert at individual enhancers. We hypothesized that enhancer coherence is itself a regulated layer of the epigenome and used STAG2-cohesin as a genetic system to test how such coordinated enhancer states are established and maintained.

Using genetic deletion and restoration of STAG2, we demonstrate that enhancer coherence is actively maintained by STAG2-cohesin, is largely separable from large-scale genome architecture, and shapes inflammatory signaling responses in hematopoietic stem cells. Together, our findings establish enhancer coherence as a measurable layer of epigenomic regulation and reveal a distinct function for STAG2-cohesin in preserving enhancer-state fidelity.

## Results

### Enhancers, not promoters, carry the epigenetic difference between LSK and GMP

To establish how enhancer states change during hematopoietic differentiation, we generated an integrated multiomic atlas of lineage-negative Sca-1^+^ c-Kit^+^ (LSK) cells and granulocyte–monocyte progenitors (GMP) using chromatin accessibility (ATAC-seq), histone acetylation (H3K27ac CUT&RUN), DNA methylation (whole-genome bisulfite sequencing), chromosome conformation (Hi-C), transcriptional profiling (RNA-seq), and CTCF occupancy (ChIP-seq) (Figure 1A; Figures S1A and S1C; Table S1).

**Figure 1.**
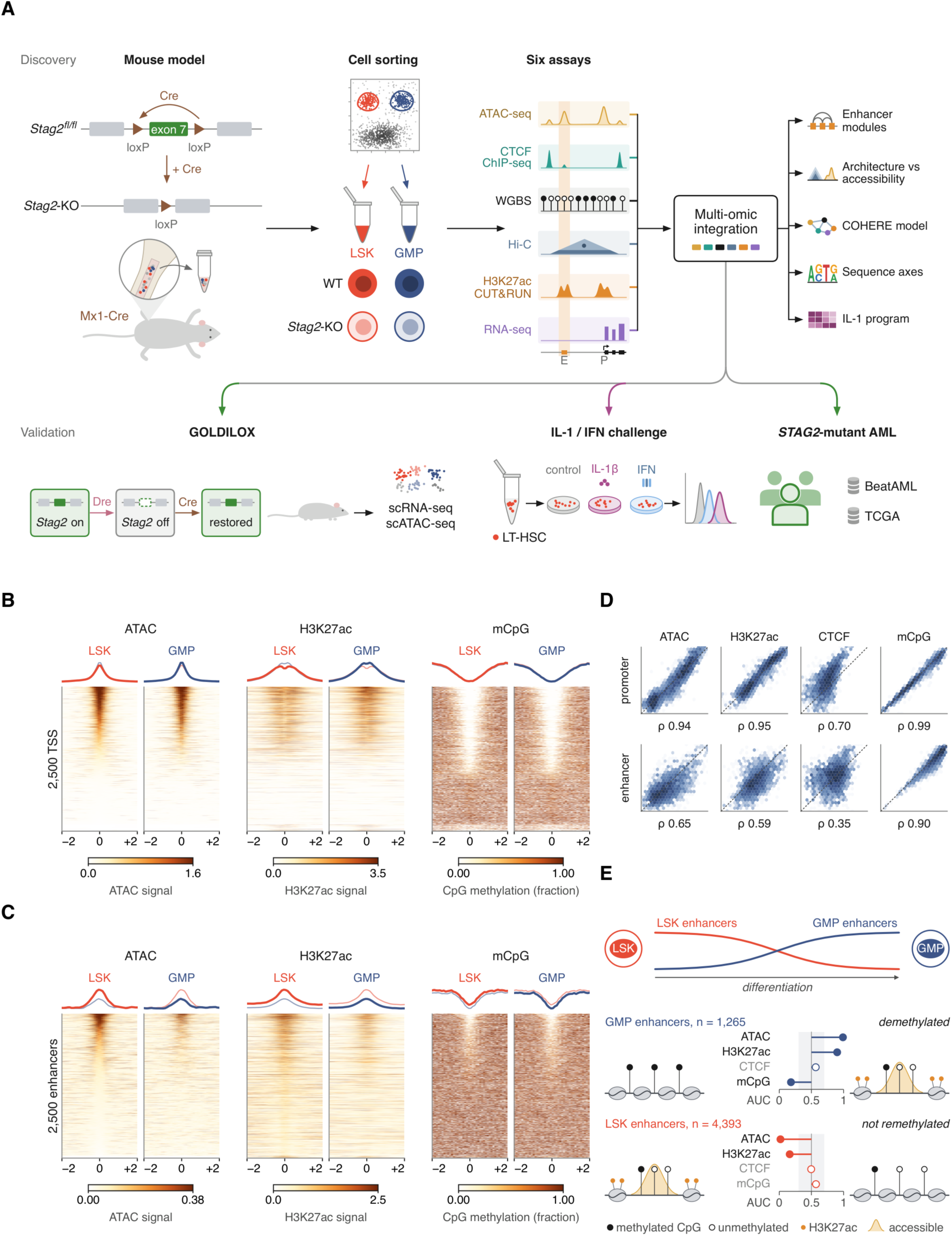
Epigenetic Change during Differentiation Is Carried by Enhancers. (A) Study design. *Stag2*^fl/fl^ mice were crossed to *Mx1*-Cre, and LSK and GMP cells were sorted from wild-type and knockout marrow and profiled by ATAC-seq, H3K27ac CUT&RUN, CTCF ChIP-seq, whole-genome bisulfite sequencing, in situ Hi-C and RNA-seq (replicates per condition, LSK WT, LSK KO, GMP WT, GMP KO: ATAC-seq 3, 3, 2, 2; H3K27ac 3, 3, 3, 3; CTCF 3, 4, 3, 4; WGBS 3, 4, 4, 4; Hi-C 3, 3, 3, 3; RNA-seq 4, 3, 3, 4). The integrated analyses address enhancer modules (Figures 1 and 5), architecture against accessibility (Figure 2), the coherence model (Figure 3), sequence axes (Figure 4) and the IL-1 program (Figure 6). Validation: the reversible GOLDILOX allele, read by scATAC-seq (Figure 7); IL-1β and interferon challenge of HSC in liquid culture (Figures 6 and S12); and *STAG2*-mutant AML in BeatAML and TCGA (Figure 6). (B) Signal ±2 kb around 2,500 randomly sampled transcription start sites, wild-type LSK and GMP side by side, for ATAC, H3K27ac and CpG methylation (fraction methylated). One row per site, sorted once by central LSK ATAC signal and held in that order across all six heatmaps. Color, signal (white to dark brown); bins without reads count as zero; each assay has one scale (2nd–98th percentile) shared by its two cell types. H3K27ac, mean of three replicates per cell type, each divided by its median-of-ratios factor at the 13,383 H3K27ac peaks within 2 kb of a TSS, so that promoters serve as the internal reference between the two cell types (no spike-in; GMP/LSK factor 1.24). On read counts normalized over all peaks, promoter H3K27ac is higher in GMP by a near-uniform shift (median log₂ GMP/LSK +0.58, interquartile range 0.81, n = 7,682 peaks within 1 kb of a TSS), whereas distal peaks spread more widely (median −0.15, interquartile range 1.24, n = 62,623). Top, mean profile: red, LSK; navy, GMP; bold, the cell type of the heatmap below. (C) As in (B), at 2,500 randomly sampled enhancers (of 65,599). (D) Per-site mean signal in wild-type LSK (x) against GMP (y). Columns, ATAC, H3K27ac, CTCF and CpG methylation; top row, promoters; bottom row, enhancers. Hexagons, log density; dashed line, identity; log axes except CpG methylation. Spearman ρ under each panel, promoters and enhancers: ATAC, 0.94 and 0.65; H3K27ac, 0.95 and 0.59; CTCF, 0.70 and 0.35; CpG methylation, 0.99 and 0.90. n = 2,500 sites per class (CpG methylation at promoters, 2,470 with a covered CpG); for ATAC, CTCF and H3K27ac, bins without reads count as zero. (E) Summary. Top, schematic: from LSK to GMP, LSK enhancers lose activity and GMP enhancers gain it. Below, the two classes drawn in their LSK (left) and GMP (right) states. Lollipops, CpGs (filled, methylated; open, unmethylated); orange dots, H3K27ac; shaded peak, accessible chromatin (ATAC). Between the two states, the change in each layer at all 65,599 enhancers, wild type, mean over ±2 kb as in (D). Opened in GMP, ATAC at least 2-fold higher in GMP than in LSK (n = 1,265); closed in GMP, at least 2-fold lower (n = 4,393); pseudocount, the 10th percentile of pooled ATAC signal. The change in each layer (GMP − LSK) is compared with the change at the other 59,941 enhancers. Point, area under the ROC curve (AUC); filled, AUC ≥ 0.70 or ≤ 0.30; open, between (grey band). Medians, LSK and GMP. Opened: ATAC 0.038 and 0.129 (AUC 0.99); H3K27ac 0.30 and 0.88 (0.90); CTCF 0.045 and 0.056 (0.57); CpG methylation 0.859 and 0.719 (0.18; lower in GMP at 97% of sites). Closed: ATAC 0.123 and 0.035 (0.02); H3K27ac 0.66 and 0.21 (0.16); CTCF 0.042 and 0.046 (0.50); CpG methylation 0.687 and 0.659 (0.57; higher in GMP at 26% of sites). Enhancer CpG methylation is lower in GMP at the other enhancers as well (median change −0.033); the change is −0.024 at closed and −0.117 at opened enhancers. At most enhancers, CTCF signal does not rise above the flanks in either cell type (Figure S1B).

Across all epigenomic layers, promoters remained remarkably stable during differentiation whereas enhancers underwent extensive remodeling (Figures 1B–1D). Accessibility and H3K27ac were highly conserved at promoters between LSK and GMP cells (ρ = 0.94–0.95), but substantially less so at enhancers (ρ = 0.65 and 0.59, respectively). Similar patterns were observed for CTCF occupancy (ρ = 0.70 at promoters versus 0.35 at enhancers; Figure S1B) and DNA methylation (ρ = 0.99 versus 0.90), indicating that enhancer-state transitions account for much of the epigenomic divergence between stem/progenitor and lineage-committed compartments.

Enhancer activation and silencing were not epigenetic mirror images. Enhancers that gained accessibility in GMP cells uniformly gained H3K27ac and lost DNA methylation, whereas enhancers that closed lost accessibility and acetylation with little corresponding methylation gain (Figure 1E). Opened enhancers lost methylation at nearly all sites, while closed enhancers changed little beyond background. DNA methylation was therefore consistently removed during enhancer activation but was not equivalently restored during enhancer silencing. Enhancer opening appears to involve coordinated remodeling across multiple chromatin layers, whereas enhancer closure follows distinct regulatory rules.

Across the wild-type hematopoietic atlas, accessibility and DNA methylation were strongly coupled (ρ = −0.75 at enhancers and −0.81 at promoters in LSK cells), acetylation tracked accessibility positively (ρ = +0.39 in LSK and +0.54 in GMP), and acetylation and methylation ran against each other (ρ = −0.32 and −0.37) (Figures S1D–S1G), and methylation differs by element class in both genotypes (Figure S1H). By contrast, CTCF occupancy remained largely independent of accessibility, acetylation, and methylation (|ρ| ≤ 0.03 in LSK and ≤ 0.16 in GMP). Enhancers therefore emerge as the principal substrate of epigenomic remodeling during hematopoietic differentiation, and their acetylation is concentrated: the top 5% hold 53.2% of the integrated signal at enhancers (Figure S1I). Their activation is accompanied by coordinated changes in accessibility, acetylation, and DNA methylation, suggesting the existence of a higher-order enhancer state spanning multiple regulatory layers.

### STAG2 loss moves loops and boundaries by under 3%, strengthens compartments and changes enhancer accessibility

Cre excised the floxed exon of the allele in both cell types: its RNA falls to 1.5% of wild type in LSK and 2.6% in GMP, and the bisulfite coverage of the deleted window falls with it, although the rest of the transcript persists (whole-gene *Stag2* 40.2% and 65.4% of wild type). *Stag1* rises in both cell types (+0.44 and +0.60 log₂), and of the other cohesin genes only *Pds5b* in LSK has an interval excluding zero (Figures S2A–S2H).

We next asked whether STAG2 loss perturbs the chromatin architectural features classically attributed to cohesin (Figure 2A). Surprisingly, Hi-C contact maps were nearly indistinguishable between wild-type and knockout cells (Figure 2B). Loop strength at CTCF anchor pairs increased by 1.6% [0.3, 3.0] (Figures 2D, 2F, S3H, and S3I), TAD boundary strength rose by 0.4%–2.5% depending on the flank width used, and compartment identity was essentially unchanged (eigenvector ρ = 0.9989 across 15,561 bins; Figure S3E). The one architectural change that reproduced was a strengthening of compartmentalization, which rose on nearly every chromosome in both cell types (+14.2% in LSK and +20.8% in GMP, depth-matched; Figure 2F and Figures S3A–S3D). Every architectural measurement moved by less than 3%, and four of the five loop and boundary estimates have intervals that exclude zero, so these are small but resolved changes rather than an absence of change. All of them run in the same direction — towards more structure, not less — and all are an order of magnitude smaller than the enhancer changes described below. This is far less than acute cohesin depletion produces ^11,13,14,24,25^, and the compartment change runs in the direction opposite to genome disorganization. Every architecture measurement, per chromosome and per Hi-C library, is in Table S2.

**Figure 2.**
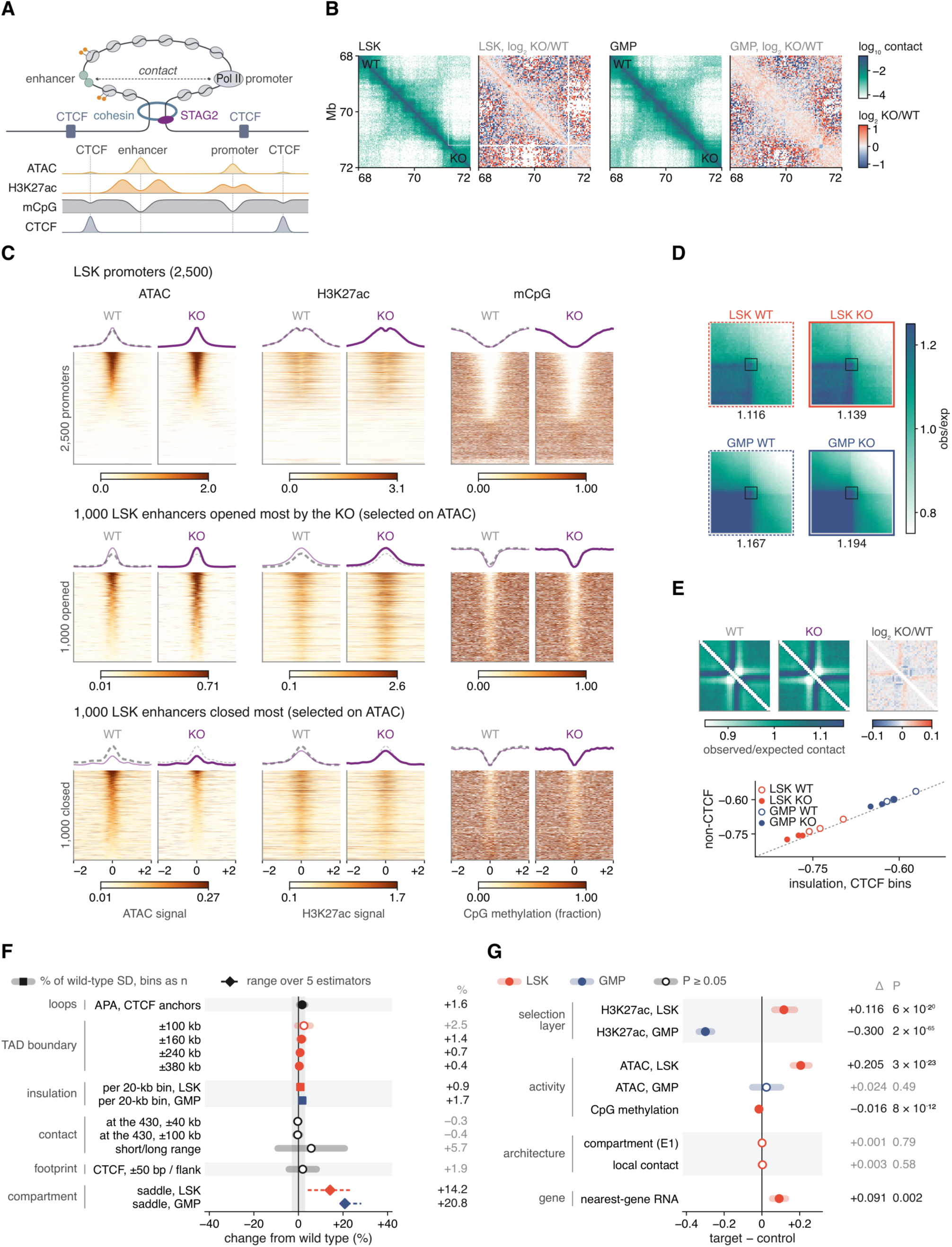
STAG2 Loss Remodels Enhancer State, while Loops and Boundaries hold, compartments strengthen. (A) The expected role of cohesin at an enhancer–promoter pair within a CTCF-bounded domain, and the signal each assay reports there, drawn schematically. STAG2 (plum) is the cohesin subunit deleted in the knockout. (B) Balanced Hi-C contact maps over chr11:68–72 Mb (20-kb bins), wild type above the diagonal and knockout below, each followed by the log₂ knockout/wild-type ratio (40-kb bins). (C) Signal in wild-type and knockout LSK, ±2 kb, at 2,500 promoters (top), the 1,000 enhancers with the largest knockout gain in accessibility (middle; log₂ fold change ≥ 0.44) and the 1,000 with the largest loss (bottom; log₂ fold change ≤ −0.56), for ATAC, H3K27ac and CpG methylation, laid out as in Figure 1C: for each assay, wild type (left) beside knockout (right). Rows are sorted once per set by central ATAC signal (mean of the two genotypes) and held in that order across the three assays and both genotypes. One color scale per assay and set, shared by the two genotypes, 2nd to 98th percentile: promoters, ATAC 0.0–2.0 and H3K27ac 0.0–3.1; opened enhancers, 0.01–0.71 and 0.1–2.6; closed enhancers, 0.01–0.27 and 0.1–1.7; CpG methylation 0–1 (fraction) throughout. Bins without a covered CpG are white, as are unmethylated ones. Top, mean signal, with the heatmap’s own genotype bold and the other faint: grey dashed, wild type; purple, knockout. Mean signal within ±200 bp of the center, wild type to knockout: promoters, ATAC 0.707 to 0.775, H3K27ac 0.657 to 0.673, CpG methylation 0.225 to 0.218; opened enhancers, 0.300 to 0.430, 0.980 to 1.274 and 0.389 to 0.307; closed enhancers, 0.133 to 0.078, 0.740 to 0.629 and 0.585 to 0.585. ATAC and H3K27ac were scaled by median-of-ratios size factors computed at 5,000 of each assay’s own peaks; H3K27ac is the mean of three replicates per genotype. The middle and bottom sets are selected on ATAC. CTCF ChIP is not shown: the knockout and wild-type libraries differ about fourfold in enrichment at 2,190 reproducible CTCF summits. (D) Aggregate peak analysis at CTCF anchor pairs on chromosomes 1, 2, 11, 17 and 19 (8,151 pairs in LSK and 8,755 in GMP, of 25,000 per cell type genome-wide), 10-kb bins, ±200 kb, mean of three replicates per condition. Red, LSK; navy, GMP; dashed frame, wild type; solid frame, knockout. The value below each map is the mean of the central 7 × 7 bins: LSK, 1.116 (wild type) and 1.139 (knockout); GMP, 1.167 and 1.194 — that is, the ratio of the means of three replicates, +2.1% in LSK and +2.3% in GMP. The single loop-strength estimate in (F) is fitted over all 12 Hi-C libraries with cell type as a blocking factor, and so is the mean of the per-library ratios rather than the ratio of these pooled maps. (E) Top, observed/expected contact around 4,000 LSK domain boundaries (20-kb bins, ±400 kb), wild type, knockout and their log₂ ratio; three replicates pooled per genotype. Bottom, insulation at bins carrying a strong CTCF site against bins without one; one point per replicate (n = 3 per condition): red, LSK; navy, GMP; open, wild type; filled, knockout; dashed line, identity. (F) Every architectural measurement, as the knockout change in percent of wild type with its 95% interval, grouped by type. Color, cell type: red, LSK; navy, GMP. Black marks a single estimate over both cell types: all 12 Hi-C libraries with cell type as a blocking factor, or, for the CTCF footprint, scATAC-seq of 3 versus 3 mice. Filled, the interval excludes 0. Grey band, ±3%. Loop strength: aggregate peak analysis at the CTCF anchor pairs of (D), +1.6% [0.3, 3.0]. TAD boundary strength around the 4,000 LSK boundaries of (E), three versus three LSK libraries, two-sample t interval: ±100 kb, +2.5% [−0.5, 5.4]; ±160 kb, +1.4% [0.4, 2.3]; ±240 kb, +0.7% [0.2, 1.2]; ±380 kb, +0.4% [0.2, 0.5]. Insulation per 20-kb bin (squares) is in a different unit: the mean knockout − wild-type change as a percentage of the wild-type between-bin SD. Its interval treats bins as independent observations. LSK, +0.9 [0.7, 1.0] (n = 117,840 bins); GMP, +1.7 [1.6, 1.8] (n = 118,021). Contact at the 430 enhancers of (G) over strict controls, Hi-C band within ±40 kb and ±100 kb: −0.3% [−1.0, 0.4] and −0.4% [−1.4, 0.7]. Short-range (30–100 kb) over long-range (1–10 Mb) contact: +5.7% [−9.3, 20.8]. CTCF footprint, mean Tn5 insertion over the central ±50 bp of 10,289 CTCF motifs divided by the same mouse’s flanking signal: +1.9% [−4.3, +8.2]. The raw central count, which is not normalized within mouse, gives −3.2% [−38.8, +32.5] and tracks library size (Figure S4A). Compartment (saddle) strength, (AA + BB)/(2 × AB) over 10 × 10 corners. Diamonds, the per-chromosome, depth-matched estimate: LSK +14.2%, GMP +20.8%. Dashed lines, the range over five estimators, which is not a confidence interval: LSK 4.2%–24.2%, GMP 18.8%–28.2%. (G) The H3K27ac class — the 430 enhancers whose H3K27ac response to STAG2 loss depends on cell state — against strictly matched controls. The class has interaction FDR < 0.1 and interaction log₂ fold change < −0.585. It is named for the assay in which that interaction was detected, and carries this name in Figures 4, 5 and 7 and in Figures S8 and S9. The controls are genotype-responsive H3K27ac regions without a cell-state interaction. Both sets were placed on the integrated element set by overlap: 510 target elements from 350 of the 430 regions, and 2,338 control elements. Points, target − control difference of medians of the knockout change, with 95% intervals. Units: log₂ KO/WT for ATAC, H3K27ac, local contact and RNA; change in methylated fraction for CpG methylation; change in eigenvector for compartment E1. Color, cell type: red, LSK; navy, GMP. CpG methylation, compartment, local contact and RNA are LSK measurements. Filled, *P* < 0.05 (two-sided Mann–Whitney U test); open, *P* ≥ 0.05. Selection layer: the 430 and their controls are defined on H3K27ac, so these two rows restate the selection. H3K27ac: LSK, +0.116 (*P* = 6 × 10⁻²⁰); GMP, −0.300 (*P* = 2 × 10⁻⁶⁵). ATAC: LSK, +0.205 (*P* = 3 × 10⁻²³); GMP, +0.024 (*P* = 0.49). In LSK: CpG methylation, −0.016 (*P* = 8 × 10⁻¹²); compartment eigenvector, +0.001 (*P* = 0.79); local contact (±200 kb), +0.003 (*P* = 0.58); RNA of the nearest gene, +0.091 (*P* = 0.002; 403 elements, 253 genes). n = 249–510 target and 1,547–2,338 control elements per row.

Because technical variation in CTCF ChIP enrichment precluded direct quantitative comparison of occupancy between genotypes (Figure S3J), we assessed CTCF function through orthogonal measures. The distributions of insulation score and boundary strength are themselves nearly superimposed between genotypes (Figure S3F). Insulation at bins carrying a strong CTCF site was essentially unchanged (Figure S3G), and the Tn5 footprint over 10,289 CTCF motifs in single-cell ATAC-seq differed by +1.9% [−4.3, +8.2] between genotypes once each mouse’s central signal is expressed relative to its own flank (Figures 2E and 2F). Measuring the central ±10 bp against its shoulder gives 0.0% [−1.2, +1.2], inside the ±3% reference band (Figure S4A). The architectural framework established by CTCF therefore remains largely intact.

The chromatin-state phenotype was considerably more pronounced. The enhancers most activated by STAG2 loss exhibited coordinated increases in accessibility and H3K27ac together with reduced DNA methylation, whereas the most repressed enhancers showed the opposite pattern with little corresponding methylation gain (Figure 2C). Promoters, by comparison, were relatively stable across all measured layers.

We then asked whether responsive enhancers were distinguished by architectural features. Focusing on 430 enhancers whose H3K27ac response to STAG2 loss differed between LSK and GMP cells (the H3K27ac interaction class, defined below), we observed increased accessibility, reduced DNA methylation, and altered transcriptional output in LSK cells. By contrast, compartment assignment and local chromatin contact frequency were unchanged (Figure 2G). Similar results were obtained across multiple architectural measurements. For these enhancers, the defining feature of the response was enhancer-state remodeling rather than altered chromosome organization.

This separability of architecture and enhancer regulation was observed throughout the dataset. Although cohesin is classically viewed as a structural regulator of chromosome organization, the dominant consequences of STAG2 deficiency in hematopoietic progenitors occur at the level of enhancer state rather than genome structure.

### The response to STAG2 loss is coordinated across chromatin layers in primitive hematopoietic cells

We next asked whether the enhancer response to STAG2 loss reflected independent chromatin changes or a unified regulatory state. In LSK cells, chromatin accessibility, H3K27 acetylation, and DNA methylation changed in a highly coordinated manner at individual enhancers, whereas this coordination was largely absent in GMPs (Figures 3A–3D). The transcriptome alongside this response, what the 2 × 2 design can detect, and the size of each layer’s change are in Figures S5A–S5E. We refer to this coordinated enhancer behavior as enhancer coherence.

**Figure 3.**
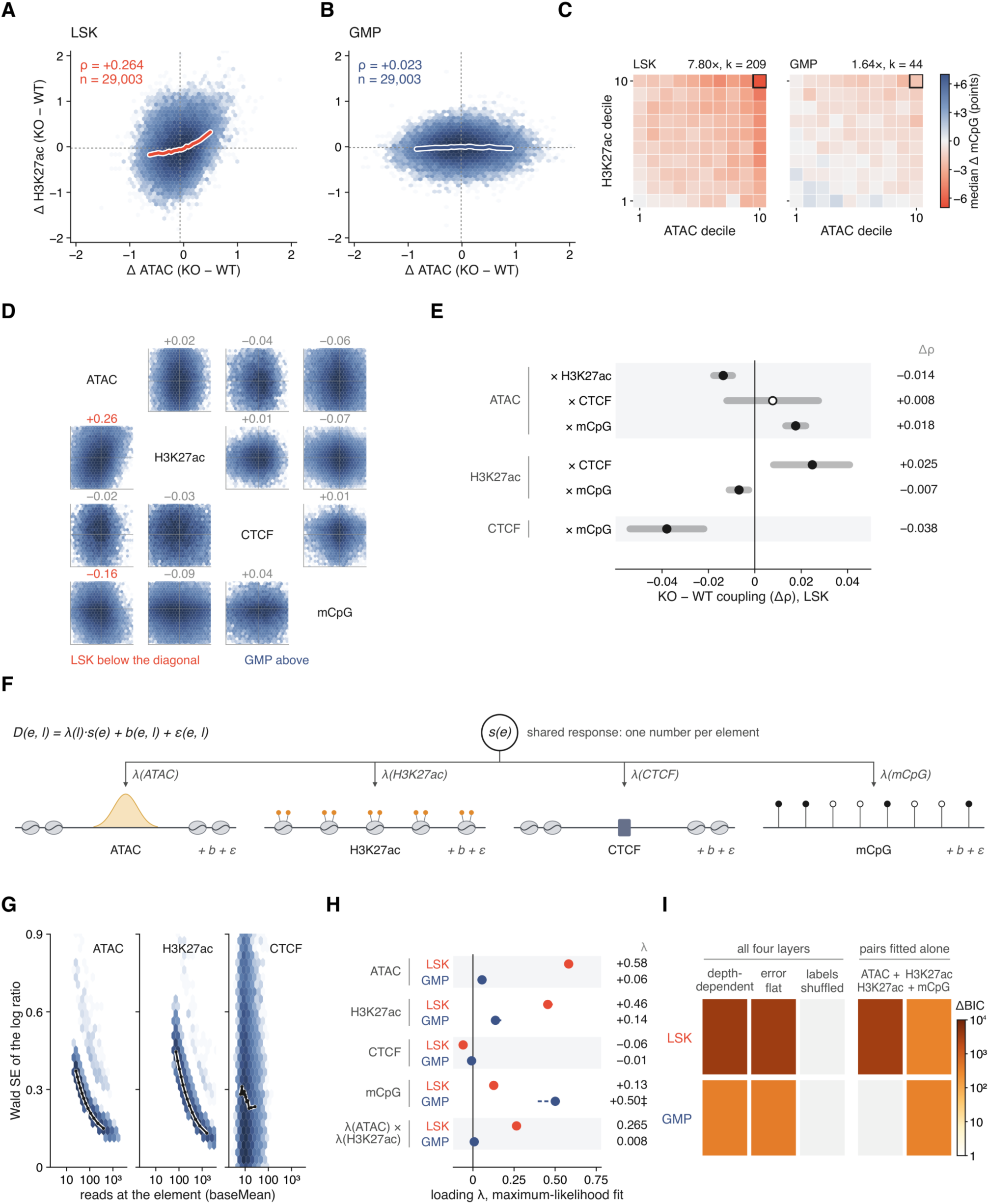
Coherent Enhancer Activation in LSK Underlies the STAG2 Response. (A and B) Per-enhancer change (knockout − wild type) in accessibility against H3K27ac in LSK (A) and GMP (B). n = 29,003 enhancers; Spearman ρ = +0.264 (LSK) and +0.023 (GMP). Both panels share the same axes. Hexagons, log density. Line, the median H3K27ac change in 20 quantile bins of the accessibility change (1st to 99th percentile): in LSK it rises from −0.18 to +0.32, in GMP it stays between −0.05 and +0.01. Red, LSK; navy, GMP. (C) Enhancers binned into deciles of accessibility change (x) and H3K27ac change (y); each cell colored by the median change in CpG methylation (percentage points) of its enhancers. LSK (n = 26,807) and GMP (n = 26,891) on one scale. Outlined, the top-right cell, enhancers in the extreme decile of all three layers (accessibility gain, H3K27ac gain, methylation loss): LSK 7.80× over independence (k = 209), GMP 1.64× (k = 44). (D) All six pairs among accessibility, H3K27ac, CTCF and CpG methylation, per-element change across 65,599 enhancers. LSK below the diagonal, GMP above; hexagons, log density within the 2nd–98th percentile of each axis. Above each panel, Spearman ρ on all pairwise-complete elements (red, LSK; navy, GMP; grey, |ρ| ≤ 0.10). Accessibility × H3K27ac, +0.26 (LSK, n = 29,003) and +0.02 (GMP); accessibility × CpG methylation, −0.16 and −0.06; H3K27ac × CpG methylation, −0.09 and −0.07. (E) Change in the steady-state coupling between each pair of layers on STAG2 loss (knockout ρ − wild-type ρ), LSK, with 95% intervals; pairs grouped by their first layer. Filled, the interval excludes 0; open, it includes 0. Accessibility × H3K27ac, −0.014 (n = 29,003 enhancers); accessibility × CTCF, +0.008 (n = 8,693); accessibility × CpG methylation, +0.018 (n = 26,807); H3K27ac × CTCF, +0.025 (n = 14,865); H3K27ac × CpG methylation, −0.007 (n = 52,758); CTCF × CpG methylation, −0.038 (n = 12,930). Five of the six intervals exclude 0. Each ρ is disattenuated for measurement error: the knockout − wild-type difference is divided by the square root of the product of the two layers’ reliabilities, estimated from replicate agreement within each assay (Methods), so the plotted values are corrected rather than raw. The raw differences are −0.014, +0.038, +0.014, +0.023, −0.005 and −0.074. Wild-type LSK CTCF is the least reliable track in the set (0.63, against 0.93–0.98 for the other three layers), which is why its pair with methylation moves most under the correction. All six corrected estimates lie within ±0.04. (F) COHERE. Each element’s measured change in layer l is D(e, l) = λ(l)·s(e) + b(e, l) + ε(e, l): one shared response s(e) read by each layer with loading λ(l), a layer-specific change b(e, l) with variance ψ(l), and measurement error ε(e, l) ∼ N(0, c(l)·S(e, l)²), where S is the element’s standard error and c(l) is fitted. Methylation is sign-reversed so that activation is positive in every layer. The model is fitted by maximum likelihood (L-BFGS-B, several starts per fit). Each layer is drawn as the chromatin feature it reads: accessibility, an open stretch between nucleosomes; H3K27ac, acetylated nucleosomes; CTCF, the bound protein; CpG methylation, methylated (filled) and unmethylated (open) CpGs. (G) Per-element Wald standard error of the log ratio against read depth (baseMean) in LSK, log density, with the median in 12 depth bins (line): ATAC, 0.37 to 0.15 (bins centered on 26 to 390 reads); H3K27ac, 0.45 to 0.13 (75 to 1,590 reads); CTCF, 0.28 to 0.23 across a depth range of only 6 to 27 reads (the 12 bin medians span 0.23 to 0.31 with no trend). (H) COHERE loadings λ from the maximum-likelihood fit, LSK (red) and GMP (navy). Points, the full fit, with values at the right; dashed lines, the range over six half-sample fits; filled, that range excludes 0. LSK: ATAC +0.58 (0.56–0.61), H3K27ac +0.46 (0.43–0.49), CTCF −0.06 (−0.074 to −0.048), CpG methylation +0.13 (0.11–0.14). GMP: ATAC +0.06 (0.04–0.07), H3K27ac +0.14 (0.12–0.17), CTCF −0.01 (−0.016 to −0.0004), CpG methylation +0.50 (0.39–0.50). In GMP, ψ(CpG methylation) sits at its lower bound (‡), so that loading absorbs all of the layer’s non-error variance and is not identified on its own. Individual loadings trade off; the identified quantity is the product λ(ATAC) × λ(H3K27ac), shown as the bottom group: LSK 0.265 (0.251–0.279 over the six half-samples; 0.249–0.281 over 16), GMP 0.008 (0.006–0.010). (I) Evidence for a shared response: ΔBIC of the one-factor model against independent layers (2ΔlogL − 4·ln n; n = 65,599 enhancers), with the error scale depth-dependent (as fitted), held constant over depth, or with each layer’s element labels shuffled independently (mean of two permutations). Right two columns, two layer pairs fitted alone (2ΔlogL − 2·ln n): accessibility with H3K27ac, and H3K27ac with CpG methylation. Color, ΔBIC on a log scale; grey, ΔBIC ≤ 1 (no support). Red, LSK; navy, GMP. LSK, +3,725, +3,402, −36, +3,205 and +307; GMP, +351, +384, −42, −22 and +325. Both cell types share the H3K27ac–CpG methylation pair (2ΔlogL = 329 in LSK, 347 in GMP); only LSK couples accessibility with H3K27ac (2ΔlogL = 3,227, against 0.08 in GMP). Two nested models cannot fall below −4·ln n = −44.4; the shuffled values sit just above it.

Enhancer coherence was most evident in the relationship between accessibility and H3K27ac. Across 29,003 enhancers measured in both assays, accessibility and acetylation changes were strongly correlated in LSK cells but not GMPs (ρ = +0.264 versus +0.023; Figures 3A and 3B). This distinction was not explained by measurement noise. The per-element standard error falls with read depth in the same way for both assays (Figure 3G), and the raw correlation carries a tight bootstrap interval in LSK (0.252–0.275; Figures S5G and S5H). Both assays measure the change with error: split-half reliability of the change is 0.55 for accessibility and 0.29 for acetylation in LSK, and 0.14 and 0.34 in GMP (Figure S5F). Two independent corrections for that error both preserve the contrast. Disattenuating the observed correlation by the square root of the product of those reliabilities gives +0.66 in LSK against +0.11 in GMP. Fitting the error jointly with the signal, the correlation the latent-factor model implies between the error-free changes is +0.57 in LSK and +0.02 in GMP (Figure S6C). The two corrections differ because the model estimates each layer’s error variance from the data rather than from replicate splits; they agree that the LSK coupling survives the correction and the GMP coupling does not. The contrast also survives the unequal accessibility design — three against three libraries in LSK against two against two at a quarter of the depth in GMP: matching LSK to GMP’s library count and depth leaves ρ = +0.186 [+0.152, +0.211], and the response would have to fall to roughly a quarter of its measured size for a partial deletion to produce the GMP value through measurement error alone (Figures S4B and S4C). The same pattern extended to DNA methylation: enhancers gaining accessibility and acetylation preferentially lost methylation, whereas GMP enhancers showed substantially weaker coordination across all three layers (Figures 3C, 3D and S5I). Enhancers exhibiting simultaneous accessibility gain, H3K27ac gain, and methylation loss were enriched 7.80-fold above expectation in LSK cells (n = 209) but only 1.64-fold in GMPs (n = 44) (Figure 3C). At those 209 enhancers methylation falls by a mean of 17.4 percentage points, against 2.5 at background enhancers (Figures 4C and S5J). With selection and measurement on separate bisulfite replicates, the drop is 11.5 percentage points [11.0, 11.9] against 2.3 at background enhancers, and the accessibility gain, the acetylation gain and the three-layer enrichment all reproduce out of sample (Figure S4D). The elements called by two layers at once are far more numerous than independence allows (Figures S5K and S5L).

**Figure 4.**
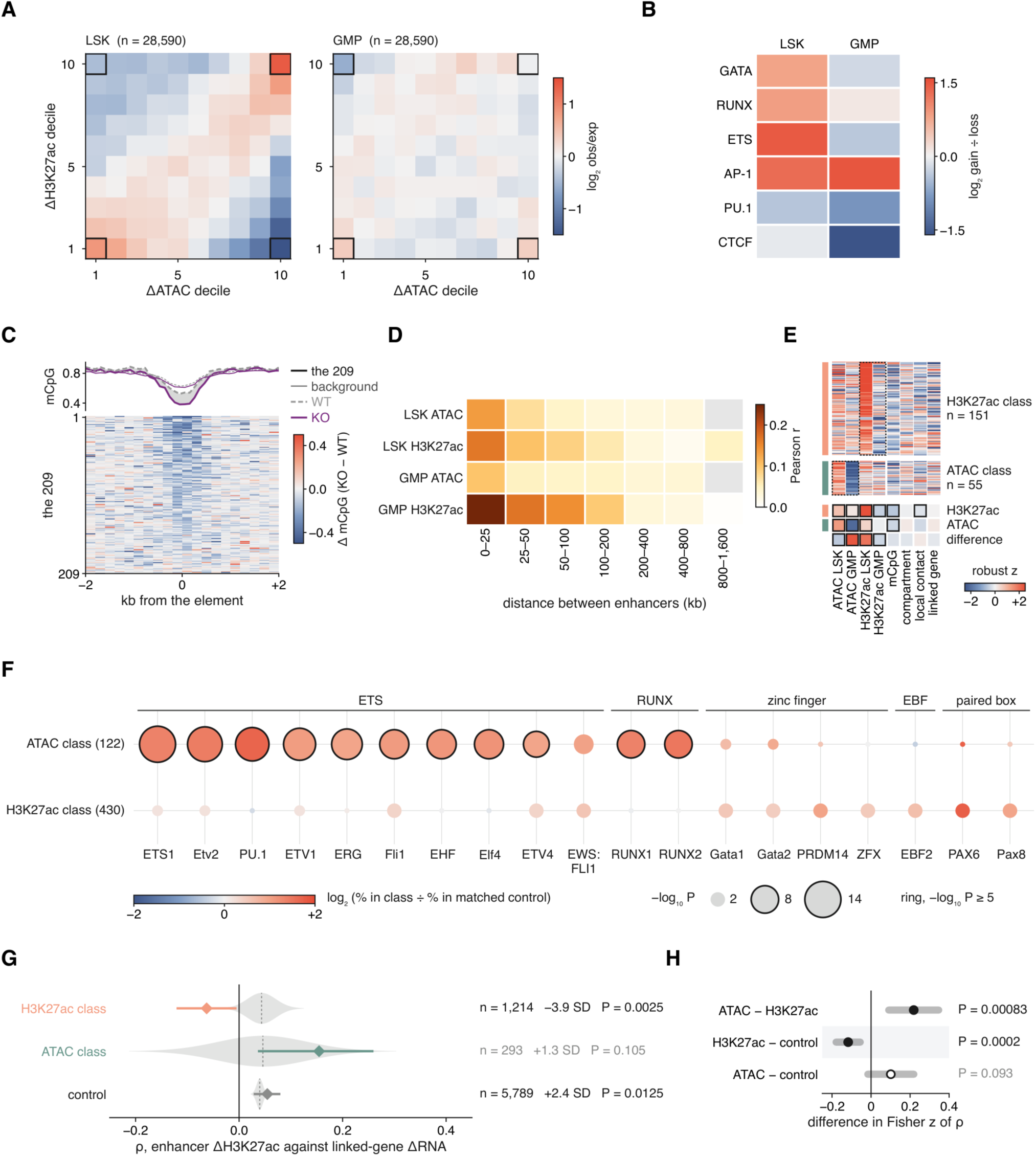
Which Enhancers Respond Coherently, and the Sequence behind Them. (A) Enhancers binned into deciles of accessibility change (x) and H3K27ac change (y), colored by log₂(observed/expected count), expected = n/100; LSK and GMP, n = 28,590 each, after removing the two interaction classes of (E)–(H): the **ATAC class**, 122 enhancers whose accessibility response to STAG2 loss depends on cell state, and the **H3K27ac class**, the 430 of Figure 2G, whose acetylation response does (genotype × cell-state interaction). Each class is named for the assay in which that interaction was detected, which is how it was selected. The two are called at different thresholds: Benjamini–Hochberg FDR < 0.1 on the interaction term for the H3K27ac class, and a permutation-calibrated nominal *P* < 0.001 (empirical false-discovery rate 7.8%) for the ATAC class, where FDR < 0.1 returns two calls. Both also require an interaction log₂ fold change < −0.585. The 209 enhancers in the top-left corner here are not the 209 three-layer gain elements of (C) and Figure 3C: this corner requires accessibility in the bottom decile and the three-layer set requires it in the top, so the two sets share no elements and the equal counts are a coincidence. Outlined, the four corners: coordinated gain (top right), LSK 729 and GMP 280 enhancers (log₂ obs/exp +1.35 and −0.03); coordinated loss (bottom left), 517 and 366 (+0.85 and +0.36); ATAC up with H3K27ac down (bottom right), 73 and 359 (−1.97 and +0.33); H3K27ac up with ATAC down (top left), 209 and 192 (−0.45 and −0.57). (B) Motif occurrence in coordinated gain relative to coordinated loss (log₂), by transcription factor family. LSK and GMP respectively: ETS, +1.46 and −0.38; AP-1, +1.29 and +1.49; RUNX, +0.85 and +0.11; GATA, +0.79 and −0.23; PU.1, −0.41 and −0.87; CTCF, −0.08 and −1.59. (C) Per-element change in CpG methylation (knockout − wild type) at the 209 three-layer gain enhancers, which activate in all three layers (Figure 3C), LSK, ±2 kb in 200-bp bins; grey, no covered CpG. Top, mean methylation of the 209 (thick lines; shading, the knockout loss) and of background enhancers (thin lines); grey dashed, wild type; purple, knockout. Over the central window the 209 lose a mean of 17.4 percentage points (median 16.0), against 2.5 (median 2.1) at background enhancers. These elements are selected on all three layers, so this value is in sample; the cross-fitted estimate is 11.5 percentage points [11.0, 11.9] (Figure S4D). (D) Agreement of the knockout response between enhancer pairs within the same wild-type domain (Pearson r), by distance between them, for ATAC and H3K27ac in LSK and GMP. Grey, fewer than 5,000 pairs. At 0–25, 25–50, 50–100, 100–200 and 200–400 kb: LSK ATAC, 0.134, 0.073, 0.045, 0.031 and 0.029; LSK H3K27ac, 0.165, 0.102, 0.087, 0.061 and 0.029; GMP ATAC, 0.099, 0.052, 0.045, 0.045 and 0.034; GMP H3K27ac, 0.247, 0.168, 0.145, 0.094 and 0.031. Below 25 kb, part of the accessibility agreement is shared technical variation: a difference that contains only noise, wild-type replicate 1 minus replicate 2, gives r = 0.079 (LSK) and 0.067 (GMP) in that bin, over all enhancer pairs on the same chromosome (Figure S8D). Wild-type domains, between adjacent boundaries, have a median length of 480 kb (interquartile range 340– 700 kb) in both cell types. Pairs more than 800 kb apart within one domain come from the 778 domains longer than 0.8 Mb: accessibility at 800–1,600 kb has 3,486 (LSK) and 2,783 (GMP) pairs and is grey; the 1,600–2,000 kb bin (725 and 833 H3K27ac pairs, r = 0.09 and 0.15 from a few very long domains) is not drawn. (E) The 151 enhancers of the H3K27ac class and the 55 of the ATAC class (of 430 and 122) that carry all eight knockout responses, one row each: ATAC and H3K27ac log₂ fold change in LSK and GMP, and in LSK the change in CpG methylation, compartment eigenvector, local Hi-C contact and RNA of the nearest gene. Each column is a robust z score against all 15,845 enhancers carrying the eight responses (median 0; 1.4826 × median absolute deviation = 1), clipped at ±2.5. Within each class, rows are sorted by the LSK − GMP difference in the assay the class was selected on (dashed frame), so those columns differ by construction. Bottom, each class’s median and their difference, H3K27ac class − ATAC class (drawn as *difference*); outlined, Benjamini–Hochberg *q* < 0.05 over the 24 summary cells (two-sided Mann–Whitney U test against the remaining enhancers, or between the classes). Both classes lose more methylation than all enhancers (median −4.2 and −3.4 percentage points against −2.0; *P* = 2 × 10⁻¹⁰ and 6 × 10⁻⁴) and do not differ from each other in methylation, compartment, local contact or nearest-gene RNA (*P* = 0.86, 1.0, 0.81 and 0.23); they differ in all four activity columns (*P* = 7 × 10⁻²⁴ to 0.0035). Both classes reverse between cell types in the assay that defines them: the H3K27ac class gains acetylation in LSK and loses it in GMP (median log₂ fold change +0.91 and −0.05), the ATAC class gains accessibility in LSK and loses it in GMP (+0.41 and −0.91). The lower local contact of the H3K27ac class (*P* = 0.004 against all enhancers) is shared by genotype-responsive enhancers without a cell-state interaction (*P* = 0.76 against them; compare Figure 2G). (F) HOMER known motifs in the ATAC class (n = 122) and the H3K27ac class (n = 430), each against strictly matched controls. Bubble area, −log₁₀ p; color, log₂(% of class elements carrying the motif / % of controls); ring, −log₁₀ p ≥ 5. ATAC class: ETS family to −log₁₀ *P* = 14, RUNX1/2 at 8. H3K27ac class: every motif at −log₁₀ p ≤ 2 — no enrichment over matched controls, which is not the same as no transcription factor binding. (G) Spearman correlation, one point per gene, between enhancer ΔH3K27ac and the ΔRNA of the ABC-linked gene in LSK, with the observed value and 95% interval against the distribution of size-matched random enhancer sets (grey). The same ΔH3K27ac measure is used for all three sets, including the ATAC class. H3K27ac class: n = 1,214 genes, ρ = −0.063, 3.9 SD below the null (*P* = 0.0025). ATAC class: n = 293, ρ = +0.155, 1.3 SD above (*P* = 0.105). Control: n = 5,789, ρ = +0.055, 2.4 SD above (*P* = 0.0125). (H) The correlations in (G) compared pairwise: difference in Fisher z (atanh ρ) with its 95% interval, ±1.96 SE, SE = √(1/(n₁ − 3) + 1/(n₂ − 3)); filled, the interval excludes 0. Rows name the two classes by their defining assay, as in (G). Right, two-sided P from z = difference/SE. ATAC − H3K27ac, +0.22 (0.09 to 0.35; z = +3.34, *P* = 0.00083); H3K27ac − control, −0.12 (−0.18 to −0.06; z = −3.71, *P* = 0.0002); ATAC − control, +0.10 (−0.02 to +0.22; z = +1.68, *P* = 0.093).

Coherence is a property of the response to STAG2 loss, not a change in steady-state chromatin relationships. Accessibility, acetylation, and methylation were already strongly coupled in wild-type cells, and STAG2 loss produced only minimal changes in these baseline relationships (Figure 3E). The largest corrected difference in pairwise coupling was <0.04 despite pronounced coordination of the response itself. STAG2 therefore alters how enhancers respond across regulatory layers rather than how those layers are related at steady state.

To place the three chromatin layers on a common footing, we developed COHERE, a latent-factor framework that models enhancer responses as the sum of a shared regulatory component and layer-specific effects (Figures 3F and S6A). The fit apportions each layer’s measured change between the shared component, a layer-only component and measurement error (Figure S6B). Across 65,599 enhancers, a shared-response model substantially outperformed models treating chromatin layers independently, particularly in LSK cells (ΔBIC = +3,725 in LSK versus +351 in GMP; Figure 3I). Five-fold cross-validation on held-out elements reproduces that comparison out of sample, at 3,711 and 343. The strongest evidence for a shared response derived from coordinated accessibility and H3K27ac remodeling. The product of the accessibility and H3K27ac loadings was 0.265 in LSK cells but only 0.008 in GMPs (Figure 3H), and fitting the two layers alone produced strong support for a shared response in LSK but not GMP (Figure 3I). The fitted shared response of every element, in both cell types, is in Table S3.

Several observations argue that COHERE captures biologically meaningful enhancer behavior rather than statistical covariance. The inferred coherence score prioritized the same enhancers identified by unbiased three-layer analyses, correlated with expression changes in linked target genes, and predicted methylation loss even when methylation data were withheld from model fitting (Figures S6D–S6F). Fitting both cell types together (Figure S6G) returns the same picture: the loadings separate LSK from GMP most in accessibility (+0.43 against +0.04; Figure S6H). Coherence therefore describes a regulatory property that cannot be reduced to any single chromatin layer.

Single-cell profiling revealed that enhancer coherence is not simply a binary distinction between LSK and GMP populations but instead follows a developmental gradient. Enhancers exhibiting coordinated accessibility and acetylation gain were most strongly affected in HSC/MPP, LMPP, and CMP populations and progressively less affected during myeloid maturation, falling below a fifth of the HSC/MPP effect in monocytes and neutrophils, whereas coordinated loss did not change along the axis (Figures S7A–S7H). This gradient was independent of sequencing depth and differences in deletion efficiency.

Enhancer coherence is therefore most prominent in primitive hematopoietic populations and progressively diminishes during differentiation. In those populations the response to STAG2 loss moves accessibility, histone acetylation and DNA methylation together at the same enhancers, and in granulocyte–monocyte progenitors that coordination falls to +0.02.

### Two classes of cell-state-dependent enhancer differ in sequence and in whether they track their genes

If enhancer coherence represents a regulated property of the enhancer landscape, specific classes of enhancers might be expected to respond differently depending on cellular context. To identify such elements, we fit each assay using a model that included cell state, genotype, and their interaction. This analysis identified two largely distinct classes of cell-state-dependent enhancers: a H3K27ac class comprising 430 enhancers with a significant genotype × cell-state interaction (FDR < 0.1) and an ATAC class comprising 122 enhancers identified using a permutation-calibrated threshold (empirical FDR = 7.8%) (Figure 4E; Table S4). Among the 15,845 enhancers carrying all eight responses, only one belonged to both classes.

Removing both interaction classes still left a strongly organized response. The classes were removed from the element set by coordinate overlap rather than by count, which clears 413 of the 29,003 elements measured in both assays and leaves 28,590. Among those remaining enhancers, coordinated accessibility and H3K27ac gain accumulated preferentially in LSK cells, as did coordinated loss, whereas both discordant states were depleted (Figure 4A). In GMP cells, the same structure was substantially weaker. Coherence therefore extends beyond a small number of exceptional enhancers and remains a property of the broader stem-cell enhancer landscape.

Sequence composition distinguished coherent gain from coherent loss. In LSK cells, coherently activated enhancers were enriched for ETS (+1.46 log₂), RUNX (+0.85), and GATA (+0.79) motifs relative to coherently repressed enhancers, whereas these distinctions were largely absent in GMPs (Figure 4B). AP-1 was enriched in coordinated gain over coordinated loss in both cell types (+1.29 and +1.49), and PU.1 was depleted in both (−0.41 and −0.87). The simplest interpretation is that enhancer coherence is encoded, at least in part, by developmental transcription factor networks that are most active in primitive hematopoietic states.

The response was also locally organized along chromosomes. Enhancer pairs within 25 kb of one another tended to respond similarly to STAG2 loss, whereas this agreement declined with genomic distance and approached background levels by 200–400 kb (Figures 4D and S8D). Beyond 100 kb, enhancers within the same topological domain behaved no more similarly than enhancers separated by domain boundaries once distance was controlled for (Figure S8E). Coherence therefore appears to operate at a local regulatory scale rather than across entire chromatin domains.

Although the H3K27ac and ATAC classes were defined independently, they shared several properties. Both reversed direction between LSK and GMP cells in the assay that defined them, both lost substantially more methylation than enhancers as a whole, and neither differed from the other in compartment assignment, local chromatin contact frequency, or linked-gene expression (Figure 4E). Architecture again failed to distinguish the responsive enhancer classes.

The primary difference between the classes was sequence composition. Relative to matched controls, the ATAC class showed strong enrichment for ETS-family motifs (−log₁₀ *P* = 14) and RUNX1/2 motifs (−log₁₀ *P* = 8), whereas the H3K27ac class showed little enrichment beyond background (Figure 4F).

The two classes also differed in how enhancer activity tracked target-gene expression. Correlating enhancer ΔH3K27ac with ΔRNA of genes linked by the activity-by-contact model ^26–28^, the H3K27ac class ran slightly against its genes (ρ = −0.063, n = 1,214 genes), size-matched random enhancer sets (ρ = +0.055, n = 5,789) ran slightly with them, and the ATAC class ran with them more strongly (ρ = +0.155, n = 293) (Figure 4G). Against its own null, only the H3K27ac class is displaced: −0.063 sits 3.9 SD below (*P* = 0.0025), whereas +0.155 sits 1.3 SD above (*P* = 0.105). The ordered comparison shows the same thing. The H3K27ac class differs from the control (Δ Fisher z = −0.12 [−0.18, −0.06], *P* = 0.0002) and from the ATAC class (+0.22 [0.09, 0.35], *P* = 8.3 × 10⁻⁴), while the ATAC class does not differ from the control (+0.10 [−0.02, +0.22], *P* = 0.093) (Figure 4H). The effect is therefore a deficit in the H3K27ac class rather than a surplus in the ATAC class. This distinction was not specific to acetylation: the same ordering was observed when enhancer activity was measured by ΔATAC or by the COHERE score, and the difference between the two classes remained significant with all three (Δ Fisher z +0.160, +0.183 and +0.213; *P* = 0.025, 0.010 and 0.0028; Figures S8I and S8J). The class difference keeps its sign, without being resolved, on a stricter score threshold and on two distance-based enhancer–gene maps, and the H3K27ac-class deficit is concentrated in the lower-scoring links (Figures S4E and S4F). Within the activity-by-contact map, therefore, the class whose defining signal is acetylation is the class whose acetylation changes are least informative of downstream transcription.

At signal resolution, the H3K27ac class behaved consistently with these observations (Figure S8A). Accessibility and acetylation responses remained tightly coupled in LSK cells (ρ = +0.50, *P* = 3 × 10⁻²⁸) but not GMPs (ρ = +0.06, *P* = 0.23) (Figure S8B). These enhancers lacked nearby high-confidence CTCF binding sites and showed no evidence of distinctive architectural behavior (Figure S8C). One such element is shown at signal resolution with its contacts, its tracks in both cell types and its linked gene (Figures S8F–S8H).

Enhancer coherence is therefore not distributed uniformly across the regulatory genome. Instead, coherent responses organize into distinct regulatory classes that differ in sequence composition, local genomic organization, and their relationship to downstream transcriptional programs.

### Enhancer coherence reveals distinct regulatory modules

If enhancer coherence reflects a fundamental property of enhancer identity, then enhancers sharing similar baseline chromatin states should respond similarly to STAG2 loss. To test this idea, we clustered 50,313 enhancers using six wild-type features: H3K27ac, accessibility, and CpG methylation in LSK and GMP cells, before examining any knockout data. This analysis yielded six enhancer modules (M0–M5), ordered by increasing H3K27ac gain from LSK to GMP (−0.33 in M0 to +0.51 in M5) (Figures 5A, 5B, and S9A; Table S5). CTCF, which was not used for clustering, showed little relationship to module identity (Figure 5B), and cell state exerted a substantially larger effect than genotype across all modules (Figures S9F and S9G), and across the six modules the genotype effect on H3K27ac in LSK predicts its effect in GMP (ρ = +0.94, *P* = 0.017; Figure S9H).

**Figure 5.**
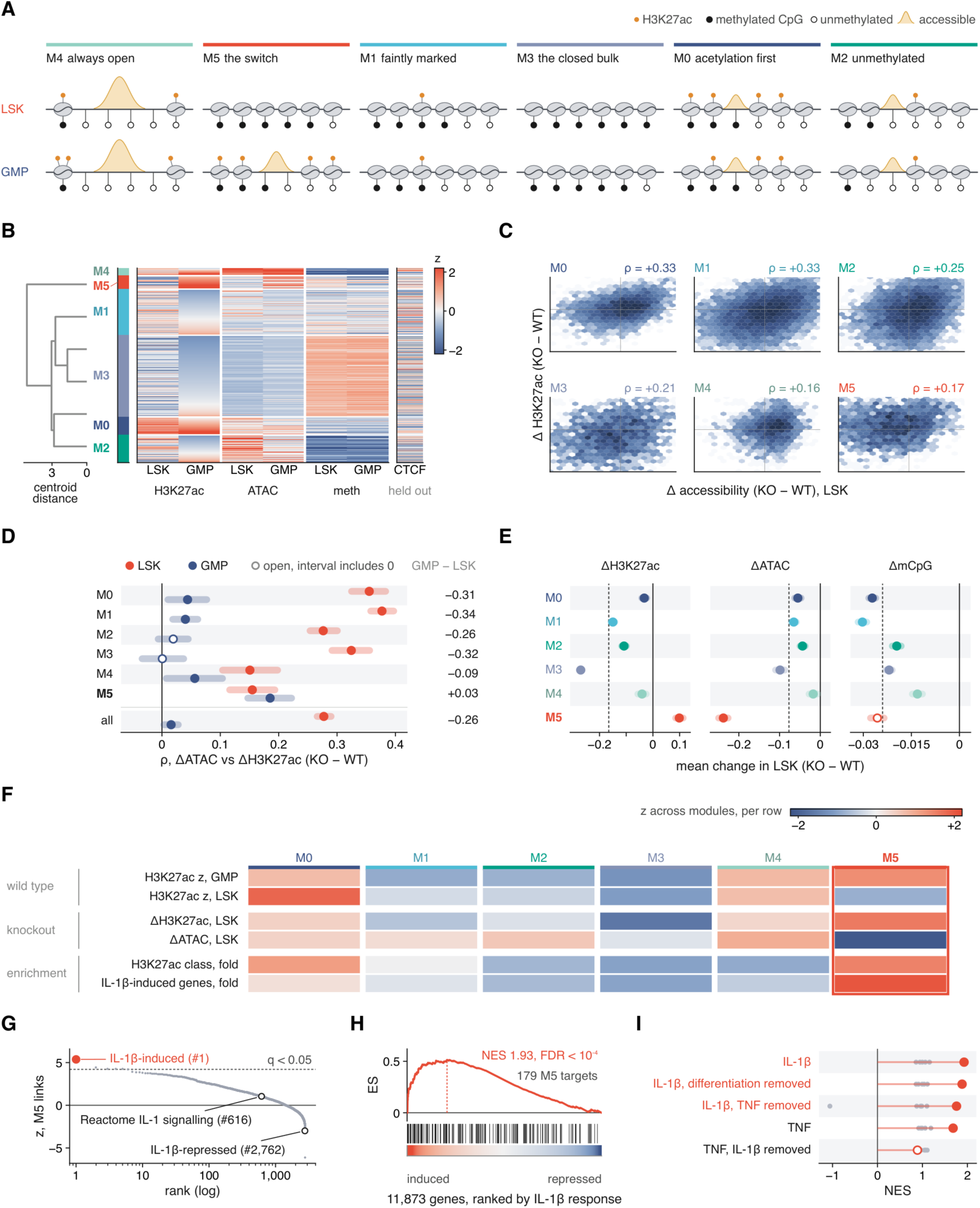
Wild-Type Enhancer Modules Organize the Response, and M5 Is the Switch. (A) The six modules, defined by k-means clustering of wild-type H3K27ac, ATAC and CpG methylation in LSK and GMP before any knockout data were examined. Each module is drawn from its wild-type means in LSK and in GMP, on six positions: nucleosomes removed (0–4) from the ATAC z score and orange dots (0–4) from the H3K27ac z score, both scaled over all modules and both cell types (the centroids of (B)); filled circles, the mean methylated fraction of six CpGs, rounded. (B) The 50,313 assigned enhancers, one row each, sorted within module; columns, the six z-scored wild-type features and CTCF, which was not used for clustering. Dendrogram, average linkage over module centroids. Module sizes: M0, 4,626; M1, 11,922; M2, 7,181; M3, 21,154; M4, 1,938; M5, 3,492. Modules are numbered by increasing mean H3K27ac gain from LSK to GMP (−0.33 in M0 to +0.51 in M5). (C) Δ accessibility against Δ H3K27ac in LSK within each module. ρ is computed within the plotted window (2nd–98th percentile of each axis). (D) Within-module Spearman ρ between Δ accessibility and Δ H3K27ac (knockout − wild type) in LSK (red) and GMP (navy), with 95% confidence intervals. Filled, interval excludes 0; open, interval includes 0. Right, GMP − LSK. LSK and GMP: M0, 0.36 and 0.04; M1, 0.38 and 0.04; M2, 0.28 and 0.02; M3, 0.32 and 0.00; M4, 0.15 and 0.06; M5, 0.15 and 0.19; all enhancers, 0.28 and 0.02. (E) Mean change on STAG2 loss in LSK per module, with 95% confidence intervals (for CpG methylation, mean ± 1.96 SEM), for H3K27ac, ATAC and CpG methylation; points colored by module. Dashed lines, all enhancers (−0.17, −0.08 and −0.024). Filled, the interval excludes the all-enhancer value; open, it includes it (M5 CpG methylation, −0.026). M5: H3K27ac +0.10, ATAC −0.24. (F) Six measurements by module from four independent tables: wild-type H3K27ac z score in GMP and in LSK; mean change on STAG2 loss in LSK for H3K27ac and ATAC; enrichment of the H3K27ac class of Figure 4 over the module’s share of all enhancers, and of the genes induced by IL-1β over the module’s share of ABC links. Shade, z score of each value across the six modules within its row; outline, M5. Values, M0 to M5: H3K27ac z in GMP, +1.28, −0.22, −0.16, −0.53, +1.33 and +1.84; H3K27ac z in LSK, +2.13, +0.14, +0.04, −0.59, +1.09 and −0.38; Δ H3K27ac in LSK, −0.03, −0.15, −0.11, −0.27, −0.04 and +0.10; Δ ATAC in LSK, −0.06, −0.07, −0.04, −0.10, −0.02 and −0.24; H3K27ac class, 2.93×, 1.43×, 0.50×, 0.18×, 0.31× and 3.36× (M5, 78 of the 334 H3K27ac-class elements, 23.4% against 6.94% of all enhancers; odds ratio 4.09, *P* = 3 × 10⁻²¹, two-sided Fisher’s exact test); genes induced by IL-1β, fold over each module’s share of ABC links as in (G), 1.11×, 1.02×, 0.91×, 0.85×, 0.96× and 1.50×. (G) Gene programs served by M5 enhancers, scanned without choosing IL-1 first. Unit, an activity-by-contact (ABC) link from a module enhancer to a gene expressed in LSK (mean CPM > 1 in the stimulation RNA-seq; 129,022 links to 11,211 genes). For each program, z of its M5 share of links against random gene sets of the same size drawn within deciles of linked-enhancer count; programs ranked by z. 2,764 programs with 15–500 linked genes: 49 MSigDB hallmarks, 940 Reactome, 1,767 GO biological process and 8 sets from this study’s LSK RNA-seq (genes induced or repressed by IL-1β or by TNF in wild type, mean log₂ change beyond ±1 over two mice and level > 5 log₂ CPM; genes up in wild-type GMP or LSK, log₂ fold change beyond ±2, adjusted *P* < 0.01; genes up or down in the knockout, log₂ fold change beyond ±0.5, adjusted *P* < 0.05). Dashed line, *q* = 0.05 (Benjamini–Hochberg over 16,584 tests, 2,764 programs × 6 modules). IL-1β-induced genes rank first (238 genes; 1.50×; z = 5.38; *q* = 0.0006); neutrophil degranulation, second (1.34×; *q* = 0.019); Reactome interleukin-1 signaling, 616th (1.15×); TNF-induced genes, 1,931st (0.91×); IL-1β-repressed genes, 2,762nd (0.73×). The top 25 programs by name are in Figure S10A. (H) Gene set enrichment analysis of the 179 M5 target genes (genes whose ABC links come mostly from M5 enhancers) along all 11,873 expressed genes, ranked by the DESeq2 Wald statistic for IL-1β against control in wild-type LSK (two mice; design, mouse + stimulus). Ticks, M5 target genes; strip, the ranking statistic. NES 1.93, FDR < 10⁻⁴ (10,000 gene-set permutations). (I) NES of the M5 target genes (red; filled, FDR < 0.05) and of the target genes of M0–M4 (grey) on five rankings: IL-1β; IL-1β with differentiation removed (Wald statistic residualized on the wild-type GMP/LSK log₂ fold change); IL-1β with TNF removed (residualized on the TNF statistic); TNF; TNF with IL-1β removed. M5: 1.93, 1.88, 1.76, 1.68 and 0.89 (FDR < 10⁻⁴, < 10⁻⁴, < 10⁻⁴, 10⁻⁴ and 0.89). No other module reaches FDR < 0.05 on any ranking (largest, M4 on TNF, NES 1.19, FDR = 0.12). The IL-1β and TNF statistics correlate (Spearman ρ = 0.49); the enrichment on the TNF ranking is carried by the response the two stimuli share (enrichment curves, Figures S10B and S10C).

Enhancer coherence was evident within every module rather than being driven by a single enhancer class. The within-module correlation between accessibility and H3K27ac responses ranged from +0.15 to +0.38 in LSK cells, with M4 and M5 lowest, against +0.28 over all enhancers on the same axes (Figures 5C and 5D); that reference value is computed inside the plotted window of Figure 5C and so sits slightly above the +0.264 measured over the full range. Methylation behaved similarly, with negative accessibility–methylation relationships in every module (Figure S9E). One module stood apart: M5 retained enhancer coherence in GMP cells, whereas coherence weakened substantially in all other modules (Figure 5D).

M5 also exhibited a qualitatively distinct response to STAG2 loss. Whereas most modules lost both accessibility and acetylation, M5 was the only module in which H3K27ac increased despite a pronounced loss of accessibility (Figure 5E). About half of this loss is a trend shared with the enhancers of every other module that are more accessible in GMP-like than in LSK cells in wild-type scATAC-seq; the other half is specific to M5 and persists when M5 enhancers are matched to enhancers of the other modules on that contrast and on baseline accessibility (excess loss, −0.09 log₂; 95% interval, −0.11 to −0.07; −0.18 unmatched; Table S5). A lower share of myeloid-primed cells in the sorted LSK population could contribute to the shared trend but cannot account for the opposing responses, because accessibility and H3K27ac at M5 are both higher in GMP than in LSK (Figure S9F) and such a shift would lower both. Opposing accessibility and acetylation responses were common in M5 and rare elsewhere (Figure S9B). Consistent with this behavior, M5 was strongly enriched for the H3K27ac interaction class, whereas the ATAC interaction class accumulated preferentially in M4 (Figures 5F and S9D). The sequence logic also differed: M5 was enriched for C/EBP and bZIP motifs rather than the ETS programs that characterize M1 and M2 (Figure S9C).

We next asked whether the modules corresponded to distinct biological programs. Using activity-by-contact enhancer–gene assignments ^26–28^, whose relationship to expression is in Figure S9I, we evaluated 2,764 pathways without prespecifying a target process. Genes induced by IL-1β in wild-type LSK cells ranked first, with 1.5-fold enrichment among M5-linked genes (z = 5.38, *q* = 0.0006), followed by neutrophil degranulation (Figures 5G and S10A). Gene-set enrichment analysis independently supported this relationship: M5 target genes were strongly enriched among IL-1β-responsive genes (NES = 1.93, FDR < 10⁻⁴), and the enrichment persisted after removing either the differentiation axis or the component shared with TNF signaling (Figures 5H, 5I, S10B, and S10C). No other module showed comparable enrichment. M5 was also a myeloid module in single cells. In wild-type scATAC-seq, accessibility of the M5 enhancers was lowest in HSC and in megakaryocyte, erythroid and lymphoid populations, rose through multipotent progenitors to GMP, and was highest in monocytes and neutrophils. The range was 3.6-fold and 3.9-fold in two independent cohorts, and the order of populations was reproduced between mice (Spearman ρ = 0.91–0.99; Figures S10D–S10G).

Rather than identifying a generic enhancer class, M5 defines a coherence module specialized for inflammatory responsiveness. This unexpected connection between enhancer coherence and IL-1 signaling provided a tractable biological framework for testing the functional consequences of coherence loss.

### STAG2 loss compresses the IL-1 response, and IL1RAP and IL18R1 are lower in STAG2-mutant AML

The selective enrichment of IL-1-responsive genes within M5 suggested that enhancer coherence might influence inflammatory signaling. In cultured LSK cells, the 245 genes induced by IL-1 in wild-type cells were induced less efficiently following STAG2 loss, with median induction falling from 1.77 to 1.49 log₂ (Figure 6A; Table S6). At rest, 204 genes differ between genotypes in freshly sorted LSK (Figures S11A, S11B, and S11D), and IL-1 induction is blunted whichever genotype defines the gene set (Figure S11C).

**Figure 6.**
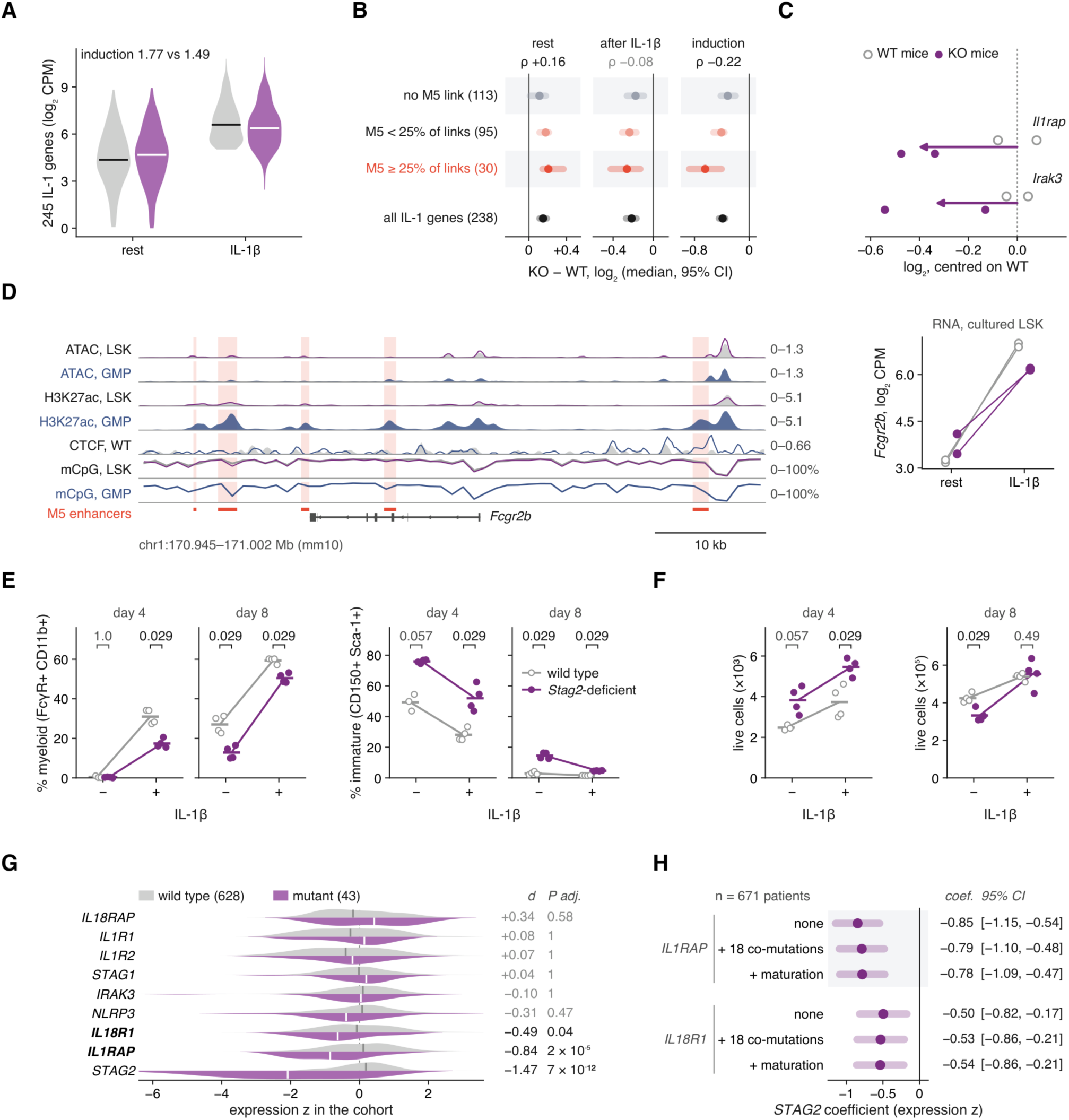
STAG2 Loss Compresses the IL-1 Response. (A) Expression of 245 IL-1-induced genes (defined in wild type) in cultured LSK cells at rest and after IL-1, wild type and knockout (n = 2 mice per genotype). Grey, wild type; purple, knockout; bars, medians. Median per-gene induction, 1.77 (wild type) and 1.49 (knockout) log₂. (B) The 238 IL-1-induced genes with an ABC link, grouped by the share of their links that come from M5 enhancers: none (113 genes), less than 25% (95) and 25% or more (30). Knockout − wild-type difference at rest, after IL-1β and in induction (mean log₂ CPM over two mice per genotype); median with bootstrap 95% interval. ρ, Spearman correlation of each with the M5 share across the 238 genes: rest +0.16 (*P* = 0.013), after IL-1β −0.08 (*P* = 0.22), induction −0.22 (*P* = 0.0007). Medians, none, less than 25% and 25% or more: rest +0.11, +0.18 and +0.21; after IL-1β −0.18, −0.24 and −0.26; induction −0.31, −0.41 and −0.64 (all 238 genes, −0.39). Induction, 25% or more against none: *P* = 0.002 (two-sided Mann–Whitney U). An example gene, *Fcgr2b*, is shown in (D). The same gradient is present in the TNF arm of the stimulation experiment (ρ = −0.152 against −0.219 for IL-1β; Figure S13H). (C) *Il1rap* and *Irak3* in unstimulated cultured LSK cells, centered on wild type; open grey, wild-type mice; filled purple, knockout mice (n = 2 per genotype); arrow, wild-type to knockout mean. (D) The *Fcgr2b* locus, an IL-1-induced gene with five M5 enhancers (5 of its 8 ABC links), chr1:170,945,000–171,002,000 (mm10). Tracks: ATAC and H3K27ac (mean of three replicates) in LSK (grey fill, wild type; purple line, knockout) and wild-type GMP (navy), one scale per assay; CTCF ChIP in wild-type LSK (grey fill) and GMP (navy line); CpG methylation as 1-kb means of covered CpGs (LSK: grey, wild type; purple, knockout; GMP: navy). Bins without reads count as zero. Red bars and shading, the five M5 enhancers. Wild-type GMP over LSK at the five elements: H3K27ac 4.1, 4.6, 4.0, 5.9 and 16.0×; ATAC 0.39, 1.34, 0.78, 4.08 and 1.08×. Knockout over wild type in LSK: H3K27ac 1.47, 1.06, 1.01, 0.44 and 1.14 (the fourth on near-zero LSK signal); ATAC 0.72, 1.31, 0.91, 1.01 and 0.87. Right, *Fcgr2b* RNA in cultured LSK cells at rest and after IL-1β, every mouse (open, wild type; filled, knockout; n = 2 mice per genotype; lines join the two samples of one mouse), log₂ CPM: knockout − wild type +0.56 at rest and −0.77 after IL-1β; induction 3.73 (wild type) and 2.40 (knockout). One gene, shown as an example of (B). (E) HSC (SLAM-sorted; 400 cells per culture) from wild-type and *Stag2*-deficient mice in liquid culture with or without IL-1β, by flow cytometry at days 4 and 8. Left, % FcγR^+^ CD11b^+^ (myeloid) of live cells; right, % CD150^+^ Sca-1^+^ (immature). x axis, without (−) and with (+) IL-1β. Points, cultures (n = 4 per arm, from 3 mice per genotype); open grey, wild type; filled purple, *Stag2*-deficient; horizontal bars, means; lines join the means of one genotype, so their slope is the IL-1β effect. One wild-type control culture at day 4 yielded 27 live events (the other three, 1,572–1,747) and is omitted from (E) and (F). Brackets, *Stag2*-deficient against wild-type cultures in the same arm, with *P* of the exact two-sided rank-sum test above (black, *P* < 0.05; grey, *P* ≥ 0.05); the smallest attainable *P* is 0.029 for four cultures against four and 0.057 for three against four (day 4 without IL-1β). % myeloid, without and with IL-1β: day 4, wild type 0.5 and 31.0, *Stag2*-deficient 0.3 and 17.4; genotype × IL-1β interaction (the IL-1β effect in *Stag2*-deficient cultures minus that in wild type; ordinary least squares, t interval), −13.4 percentage points [−18.6, −8.2], *P* = 0.0001 (−13.5 [−18.3, −8.8] with the omitted culture). All four *Stag2*-deficient cultures on IL-1β lie below all four wild-type cultures (*P* = 0.029). Day 8, 27.0 and 59.4 against 12.8 and 50.5; interaction, +5.3 [−1.3, +11.9], *P* = 0.11. % immature: day 4, 49.3 and 28.1 against 76.0 and 52.0 (interaction, −2.8 [−15.3, +9.6], *P* = 0.63); day 8, 3.0 and 1.6 against 14.5 and 4.7. n counts cultures. (F) Live cells per culture in the cultures of (E), at day 4 (× 10³) and day 8 (× 10⁵); symbols and brackets as in (E). Without and with IL-1β: day 4, wild type 2,476 and 3,737, *Stag2*-deficient 3,831 and 5,460 (IL-1β fold, 1.5 and 1.4; interaction on log₂, −0.05 [−0.55, +0.45], *P* = 0.84); day 8, 4.2 × 10⁵ and 5.4 × 10⁵ against 3.3 × 10⁵ and 5.5 × 10⁵ (fold, 1.3 and 1.7; interaction, +0.39 [+0.09, +0.68], *P* = 0.014). The earlier culture experiment and its interferon arm are in Figures S12C and S12D. (G) Expression of IL-1 pathway receptor genes in BeatAML, *STAG2* wild type (n = 628) and *STAG2* mutant (n = 43). Split densities: each gene’s row shows the wild-type distribution above the line (grey) and the mutant distribution below it (purple). Each half is a Gaussian kernel density of the per-patient expression z score within the cohort, scaled to its own maximum, so the two halves show shape and position, not case numbers. Ticks mark the medians (white on the mutant half). The x axis ends at 3.6, and four wild-type *STAG1* values lie beyond it. Gene names in bold are the two receptors that are also lower in the *Stag2* knockout mouse (*Il18r1* in freshly sorted LSK, log₂ fold change −1.22, adjusted *P* = 0.025; *Il1rap* in cultured LSK, −0.44, nominal *P* = 0.02). Right: Cohen’s d (mutant − wild type; difference in means over the root mean of the two group variances) and P from a two-sided Mann–Whitney U test, Bonferroni-adjusted over the 14 genes tested; grey, adjusted *P* ≥ 0.05. *IL1RAP*: median z +0.11 (wild type) and −0.85 (mutant), d = −0.84, adjusted *P* = 2 × 10⁻⁵. *IL18R1*: −0.07 and −0.63, d = −0.49, adjusted *P* = 0.04. *STAG2*, the mutated gene: d = −1.47, adjusted *P* = 7 × 10⁻¹². (H) *STAG2*-mutation coefficient on *IL1RAP* and *IL18R1* expression (z), unadjusted, adjusted for 18 co-occurring mutations, and additionally adjusted for maturation (*CD34*, *MPO*, *LYZ*). Points, coefficients; bars, 95% confidence intervals; right, the values. *IL1RAP*, −0.85 [−1.15, −0.54], −0.79 [−1.10, −0.48] and −0.78 [−1.09, −0.47]; *IL18R1*, −0.50 [−0.82, −0.17], −0.53 [−0.86, −0.21] and −0.54 [−0.86, −0.21]. n = 671 patients.

The size of this defect tracked enhancer wiring. Across the 238 IL-1-induced genes linked to enhancers by the ABC model, genes with a greater fraction of M5-associated enhancers showed progressively larger reductions in IL-1 induction (ρ = −0.22, *P* = 0.0007; Figure 6B). Genes lacking M5 connections showed a median induction deficit of −0.31 log₂, whereas genes with ≥25% of their enhancer links arising from M5 showed a deficit of −0.64 log₂ (*P* = 0.002). The enhancer architecture therefore predicted the magnitude of the signaling defect.

The same pattern was apparent at individual loci. *Fcgr2b*, an IL-1-responsive gene connected to five M5 enhancers, showed elevated baseline expression but impaired activation following IL-1 stimulation in *Stag2*-deficient cells (Figure 6D). Likewise, two components of the IL-1 pathway, *Il1rap* and *Irak3*, were already reduced in unstimulated knockout cells (Figure 6C). These observations suggest that loss of enhancer coherence affects both basal transcriptional state and inducible transcriptional responses.

We next asked whether this defect extended beyond transcriptional measurements. In liquid culture, IL-1β drove myeloid differentiation of wild-type HSCs within 4 days, and *Stag2*-deficient HSCs lagged behind: 17.4% of the cells in their cultures were FcγR^+^ CD11b^+^ at day 4 against 31.0% in wild type (genotype × IL-1β interaction, −13.4 percentage points [−18.6, −8.2]), and the gap narrowed by day 8 (50.5% against 59.4%; Figure 6E). *Stag2*-deficient cultures also kept more immature CD150^+^ Sca-1^+^ cells, with or without IL-1β. The lag was not a failure to respond or to grow. IL-1β expanded *Stag2*-deficient cultures as much as wild-type cultures at day 4 (1.4-fold and 1.5-fold) and more at day 8 (1.7-fold against 1.3-fold; Figure 6F), GMPs cultured in the same experiment showed no delay in myeloid output (Figure S12A), and in methylcellulose *Stag2*-deficient HSCs formed as many colonies as wild-type HSCs, although the colonies were smaller and fewer were of granulocyte–macrophage type (Figure S12B). An earlier experiment showed the same lag in myeloid output at day 4, and in it interferon stimulation produced no comparable genotype-specific phenotype (Figures S12C and S12D), arguing against a generalized impairment of cytokine responsiveness.

Because both IL-1 and TNF signal through NF-κB, we directly compared responses to the two cytokines within the same animals. Genes uniquely induced by IL-1β showed marked loss of induction following STAG2 loss, whereas TNF-specific genes remained largely unaffected (Figures S13A–S13F). The IL-1-specific effect persisted after controlling for baseline expression and could not be explained by global reductions in receptor abundance (Figure S13G). While genes responsive to both cytokines were variably affected, the sharpest defects were concentrated within the IL-1-specific response, and the genes carrying them are listed in Figure S13I.

The same pathway emerged in human disease. In BeatAML ^29^, *STAG2*-mutant acute myeloid leukemia (AML) samples showed reduced expression of *IL1RAP* (d = −0.84, adjusted *P* = 2 × 10⁻⁵) and *IL18R1* (d = −0.49, adjusted *P* = 0.04), the two receptor-pathway genes most consistently suppressed across both mouse and human datasets (Figure 6G). These associations persisted after adjustment for co-occurring mutations and maturation-state markers (Figure 6H), and they are not carried by a handful of cases: six of the 26 IL-1/NF-κB genes are lower in mutant cases at q < 0.05, none is higher, and both receptor curves fit a uniform shift of the mutant cases (Figures S14A–S14F). The association is carried by those receptor genes rather than by a program-wide shift: scored as whole hallmark sets, no inflammatory program separates mutant from wild-type cases in BeatAML (Figure S14G); the TCGA cohort, with five mutant cases, is compared in Figures S14H–S14J.

IL-1 signaling therefore emerges as a functional consequence of enhancer coherence loss rather than simply a correlated transcriptional output. STAG2 deficiency does not impair all cytokine responses equally, and the sharpest defects sit in the IL-1-specific arm: IL-1β is blunted more than TNF in four of four mouse pairings and gene by gene (paired Wilcoxon *P* = 6 × 10⁻⁹; Figures S13J and S13K). The M5 share of a gene’s enhancer links predicts how large the blunting is in both arms of that experiment (ρ = −0.219 for IL-1β and −0.152 for TNF), so it marks the genes most affected rather than the cytokine (Figure S13H).

### Restoring STAG2 resets the enhancer state at coherent elements

A key prediction of the enhancer coherence model is that coordinated enhancer states should depend on continued STAG2 activity. To directly test this prediction, we developed a reversible genetic system, GOLDILOX (Governing Oncogenic Loci with Dre Inversion and Lox Reversion), in which STAG2 can be deleted and subsequently restored in vivo (Figure 7A). This strategy allowed us to distinguish whether enhancer coherence reflects an actively maintained chromatin state or a stable downstream consequence of prior cohesin dysfunction.

**Figure 7.**
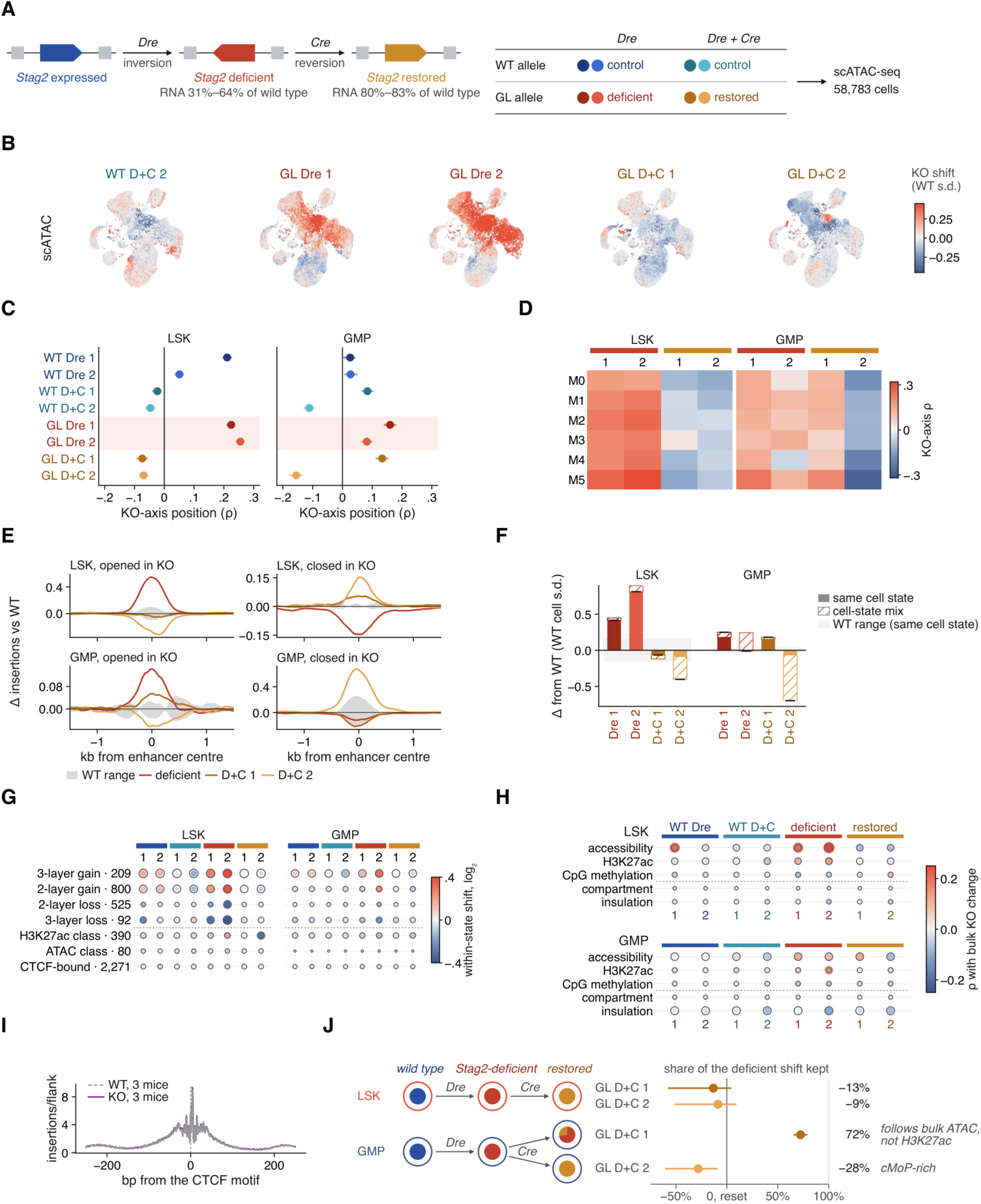
Restoring *Stag2* Resets the Knockout Enhancer State in LSK, and in Part in GMP. (A) The GOLDILOX (GL) design, drawn schematically: Dre inversion switches *Stag2* off and Cre reversion restores it; on a wild-type allele both recombinases serve as controls. Dots, the mice of each group, in the colors used in the panels below. n = 2 male mice per group; *Stag2* is X-linked, so each cell carries a single copy. scATAC-seq of lineage-depleted (LK) marrow from all eight mice, 58,783 cells. *Stag2* RNA, measured by scRNA-seq of the same mice, falls to 31%–64% of wild type with Dre and returns to 80%–83% with Dre followed by Cre (Figure S15E); the same scRNA-seq supplied the cell-state labels transferred to the scATAC-seq cells (Figures S15A and S15B). (B) Local KO shift per cell in scATAC-seq: the cell’s KO score averaged over its 30 nearest neighbors from the same mouse, minus the mean over its 30 nearest wild-type cells. Grey, all cells; color, the indicated mouse. Wild-type cells are those of the three reference mice; WT Dre 1 lies on the knockout side of the LSK axis in (C) and is excluded from the reference. (C) Each mouse’s position on the bulk-knockout axis in LSK and GMP. KO-axis position is the Spearman correlation between the mouse’s pseudobulk accessibility difference from the wild-type reference and the bulk *Mx1*-Cre knockout change; n = 15,057 (LSK) and 8,437 (GMP) module enhancers that have a bulk value and lie above the 25th percentile of pseudobulk accessibility. Bars, 95% confidence intervals from 200 bootstrap resamples of enhancers. Reference: the mean of the wild-type mice (WT Dre 2, WT D+C 1 and WT D+C 2) other than the mouse itself; WT Dre 1 is not in the reference because it sits at +0.21 in LSK, inside the range of the two deficient mice. With all four wild-type mice in the reference the deficient mice sit at +0.20 and +0.24 against a wild-type range of −0.12 to +0.21 and the restored mice at −0.14 and −0.10; both references are tabulated in Table S7. Colors mark the mouse: blue, WT Dre; cyan, WT D+C; red, *Stag2*-deficient (GL Dre); amber, restored (GL D+C). Shaded band, the two deficient mice. (D) KO-axis position as in (C), computed separately over the enhancers of each wild-type module M0–M5 (Figure 5A), for the deficient and restored mice. Both restored mice reset at every module in LSK (−0.14 to +0.03); GL D+C 1 keeps every module in GMP (+0.06 to +0.21, highest at M5), and GL D+C 2 lies past wild type at every module (−0.11 to −0.28). No module resets on its own. (E) Aggregate Tn5 insertions around the 1,000 enhancers most opened and the 1,000 most closed by the bulk knockout (50-bp bins, per million in-module insertions per enhancer), as the difference from the wild-type mean. Grey band, the range of the three wild-type mice. (F) Each *Stag2*-deficient and restored mouse’s chromatin shift from wild type in LSK and GMP, split into two parts: within matched cell states (solid) and from a change in cell-state mixture (hatched). Tick, total. The shift is in the per-cell KO score, in units of the wild-type-cell standard deviation. Total: the mean over the mouse’s cells minus the mean over reference wild-type cells. Within: the mean over the mouse’s cells of the score of its 30 nearest same-mouse neighbors, minus that of its 30 nearest reference wild-type cells. Neighbors are taken within the same compartment, in the Harmony embedding. Mix: total minus within. n = 1,033–2,111 cells per mouse and compartment. Grey band, the range of the within-state component across the reference wild-type mice. Each reference mouse is compared with the other reference mice. Where the within-state component lies outside this range, its 95% confidence interval (500 bootstrap resamples of cells) also lies wholly outside it. In GMP, GL D+C 1 shifts by 0.18, of which 0.15 is within matched states. GL D+C 2 lies below the wild-type range within matched states (−0.06). (G) Each mouse at the enhancer classes defined by the bulk data, within matched cell states. Per cell, the log₂ share of its enhancer insertions that fall in the class relative to the wild-type share; per mouse, the mean over its cells of its own 30-neighbor average minus the average of the 30 nearest wild-type reference cells (Harmony space, within the compartment), as in (F). Bubble area, magnitude; color, sign; grey circle, the spread of the three wild-type reference mice in that row. Classes, as module enhancers carrying each bulk label (enhancers): 3-layer gain, 209, the LSK elements in the extreme decile of accessibility gain, H3K27ac gain and methylation loss (Figure 3C), and 3-layer loss, 92, their mirror; 2-layer gain, 800, and 2-layer loss, 525, coordinated in accessibility and H3K27ac alone (200 of the 209 and 88 of the 92 lie inside them); below the dashed line, the two interaction classes of Figure 4 and the CTCF-bound elements: H3K27ac class, 390; ATAC class, 80; CTCF-bound, 2,271. Counts differ from the corner counts in Figure 4A, which are computed on a different element set; every count given for the two classes is reconciled in Interaction classes and their controls. At the LSK 3-layer gain elements the deficient mice shift by +0.28 and +0.49 and the restored mice by −0.02 and −0.06, against a wild-type range of −0.16 to +0.16; at 3-layer loss, −0.32 and −0.53 against −0.04 and +0.02. In GMP the deficient mice shift by +0.15 and +0.31 at 3-layer gain and the restored mice by −0.02 and −0.07. The ATAC-class and CTCF-bound rows stay inside the wild-type spread in both cell types. (H) Spearman correlation between each mouse’s scATAC accessibility change and the bulk knockout change in each bulk layer (accessibility, H3K27ac, CpG methylation, compartment, insulation), LSK and GMP; n = 45,192–52,400 enhancers. Bubble area, magnitude; color, sign; grey circle, the spread of the wild-type mice in that row. In LSK the deficient change reaches 2.8× the wild-type spread against bulk accessibility and 0.7–0.8× against compartment and insulation. (I) Tn5 insertions around 10,289 CTCF motif sites (chromosomes 1, 2, 11, 17 and 19), strand-oriented, in scATAC-seq pseudobulk of three wild-type and three *Mx1*-Cre knockout mice. Profiles are normalized to the flanks (positions more than 200 bp from the motif). Grey dashed lines, wild type; purple solid lines, knockout. Samples: AD001, AD002 and AD004 (wild type); AD003, AD005 and AD006 (knockout). (J) Model. Cells in LSK (red outline) and GMP (navy outline) in wild-type, *Stag2*-deficient and restored mice; nucleus color, the group (blue, wild type; red, *Stag2*-deficient; amber, restored); the red sector in the GL D+C 1 GMP nucleus, the share of the deficient accessibility shift it keeps. Right, the share of the deficient shift each restored mouse keeps within matched cell states: point and value, the pooled wild-type reference (Figure 7F); line, the range over the single wild-type mice and the same recombinase arm (Figure S16A). LSK: both restored mice reset (share kept −0.13 and −0.09). GMP, GL D+C 1: 72% kept (65%–77% against single wild-type mice, 79% against the same recombinase arm; Figure S16A). GMP, GL D+C 2: past wild type (share kept −0.28); 55% of its GMP cells are cMoP, against 27%–34% in the wild-type mice. Italic note, inferred, not measured: GOLDILOX has no H3K27ac, but the scATAC change GL D+C 1 keeps in GMP follows the bulk knockout accessibility change (ρ = +0.112, as the deficient mice: +0.111 and +0.088) and not the bulk H3K27ac change (ρ = +0.007, inside the range of the reference wild-type mice, −0.030 to +0.014, against +0.070 and +0.147 in the deficient mice; Figure 7H).

Using GOLDILOX, we profiled lineage-negative c-Kit^+^ (LK) marrow from wild-type, *Stag2*-deficient, and *Stag2*-restored animals by scATAC-seq and scRNA-seq, two mice per group (Figures 7A, S15A, and S15B). Compartment labels, cells recovered per mouse and library quality are in Figures S15C, S15D and S15F. The deficient shift is carried by the cells themselves rather than by a few outliers: scored against its own neighborhood, every deficient mouse’s cells sit above the wild-type range (Figure 7B).

One wild-type animal, WT Dre 1, sits on the knockout side of the LSK accessibility axis (+0.21, against −0.05 to +0.05 for the other three) and is excluded from the wild-type reference used throughout Figure 7 and Figure S15. The restoration result does not depend on that choice: the deficient mice stay on the knockout side under each of four references (Figure S16H), and the restored mice sit at −0.14 and −0.10 with all four wild-type animals included and at −0.07 for both with three, in each case inside or below the wild-type range, and the deficient-to-restored difference in means is 0.35 against the four-mouse reference and 0.31 against the three-mouse one (Table S7). The two wild-type recombinase arms differ on these readouts (Figure S16G), so the comparisons that follow are drawn within the GOLDILOX allele, deficient against restored, rather than against wild type. STAG2 expression fell to 31%–64% of wild type following Dre-mediated inversion and returned to 80%–83% following Cre-mediated reversion (Figure S15E). The deficient animals recapitulated the enhancer accessibility changes observed in the independent *Mx1*-Cre model, confirming that GOLDILOX reproduces the primary chromatin phenotype of STAG2 loss (Figures S15G–S15K).

Restoration of STAG2 normalized enhancer accessibility states throughout the primitive hematopoietic compartment. Both restored animals returned to wild-type positions along the knockout accessibility axis in LSK cells and reset enhancer activity across all six enhancer modules (Figures 7C, 7D, and S15I). Scored compartment by compartment, one restored mouse departs from wild type in GMP (+0.11 against −0.06 to +0.05; Figure S16D). Aggregate Tn5 insertions at the 1,000 enhancers most opened and the 1,000 most closed by the bulk knockout return into the wild-type band in the restored mice (Figures 7E and S15L). The reversal was global rather than module-specific, arguing that enhancer coherence depends on continued STAG2 activity rather than a limited subset of downstream regulatory programs.

We next asked whether the coherent enhancer elements identified in the bulk analyses behaved similarly during restoration. The three-layer gain and loss elements that define enhancer coherence were strongly perturbed in *Stag2*-deficient cells but returned to wild-type behavior following restoration of STAG2 in both LSK and GMP populations (Figure 7G). GOLDILOX was read by scATAC-seq alone, so this is the accessibility of those elements rather than the three layers together. The three-layer elements move with the deficiency as much as two-layer elements matched to them one for one on bulk effect size (Figure S16J), and the single element with the largest effect is shown in full (Figure S16K). By contrast, enhancer classes defined primarily by architectural features, including CTCF-bound elements, remained within the wild-type range throughout the experiment. The strongest restoration effects therefore occurred at enhancers identified through coherence rather than architectural criteria.

The same conclusion emerged from independent measures of genome organization. The Tn5 footprint over 10,289 CTCF motifs, quantified in Figure 2F, separates neither wild type from knockout in the *Mx1*-Cre model (Figure 7I) nor deficient from restored mice (Figure S16E); insertions at CTCF peaks relative to enhancers are likewise flat across all eight mice (Figure S16F). Accessibility changes in deficient mice tracked bulk enhancer accessibility phenotypes but showed only weak correspondence to compartment-level and insulation-level changes (Figure 7H), and the agreement survives conditioning on wild-type accessibility and GC content (Figure S16I). Enhancer-state recovery was therefore considerably more pronounced than any accompanying architectural change.

Although restoration was robust in LSK cells, one restored animal retained residual accessibility abnormalities within GMP populations. Decomposition of cell-state and within-state effects indicated that most of this residual signal reflected enhancer accessibility rather than transcriptional state and was concentrated within a subset of GMP-derived populations (Figures 7F, 7J, and S16A–S16C). In this animal, approximately 72% of the chromatin shift observed in the deficient state remained detectable within matched cell states, whereas only 24% of the corresponding transcriptomic shift persisted. This residue was seen in one of the two restored mice. While its biological significance remains uncertain, it raises the possibility that enhancer coherence and enhancer memory may be related but distinct properties of chromatin regulation.

These experiments provide direct evidence that the enhancer state at coherent elements is actively maintained by STAG2-cohesin. Restoration resets it without a corresponding change in any architectural readout, so it is a dynamic, reversible and cohesin-dependent feature of the epigenome.

## Discussion

The central finding of this study is the identification of enhancer coherence, a coordinated enhancer state in which chromatin accessibility, histone acetylation, and DNA methylation respond in concert. Although these epigenomic features have long been recognized as hallmarks of active enhancers, they are typically measured and interpreted independently. By integrating multiple orthogonal layers of chromatin regulation across hematopoietic stem and progenitor cells, we find that enhancer-associated chromatin features behave as components of a unified regulatory state. This coordinated behavior is most apparent in primitive hematopoietic populations, where accessibility, H3K27 acetylation, and DNA methylation exhibit concordant responses to STAG2 loss (ρ = +0.264 between the accessibility and acetylation responses) and where the same quantity falls to +0.023 in committed progenitors. Furthermore, coherence is captured by latent-factor modeling and is observed across independent enhancer modules, and restoring *Stag2* returns enhancer accessibility to wild type in LSK cells, while one of the two restored mice keeps the knockout signature in GMP.

The modular organization of coherence, the ETS and RUNX enrichment of the class in which accessibility carries the cell-state interaction, and its restoration following STAG2 re-expression argue that coherence represents a structured and biologically patterned enhancer response rather than statistical coincidence.

A second and unexpected conclusion of this work is that enhancer coherence is largely separable from higher-order genome architecture. Cohesin is most commonly viewed as a structural regulator of chromosome organization, and the transcriptional consequences of cohesin dysfunction are often interpreted through effects on chromatin looping, insulation, or compartmentalization. By contrast, we find that loop strength, TAD boundary strength, insulation and local enhancer–promoter contact all move by less than 3% despite substantial remodeling of enhancer activity. Several of those small changes are statistically resolved, and all of them point the same way, towards more structure rather than less; the largest is a strengthening of compartmentalization (+14.2% in LSK and +20.8% in GMP). What separates the two outputs is magnitude and not the presence or absence of an effect. Genotype-responsive enhancer classes are distinguished by accessibility, acetylation, and methylation changes rather than by measurable differences in local chromosomal contacts. Moreover, restoration of STAG2 resets enhancer accessibility at the coherent elements without corresponding evidence of large-scale architectural remodeling, although that experiment reads accessibility alone and so cannot show the three layers returning together. These observations support a model in which chromatin architecture and enhancer coherence represent partially separable outputs of cohesin function. In this framework, chromosome architecture provides a relatively stable organizational scaffold, whereas enhancer coherence governs how regulatory information is coordinated and executed within that scaffold. Such a model may help reconcile longstanding observations that cohesin perturbation often produces profound effects on cell identity despite surprisingly modest architectural phenotypes.

Our findings further suggest that enhancer coherence has important functional consequences for how cells respond to environmental stimuli. Among the enhancer modules identified in this study, M5 exhibited a distinct pattern of acetylation gain, accessibility loss, and transcriptional wiring to inflammatory signaling pathways. Genes associated with this module were strongly enriched for IL-1-responsive programs, and STAG2 loss attenuated IL-1-driven transcriptional responses in hematopoietic stem and progenitor cells, a compartment in which IL-1 is a known driver of myeloid output ^30–34^. This agrees with earlier work tying cohesin to inducible inflammatory gene expression: inflammatory genes are expressed at lower levels in hematopoietic progenitors with reduced cohesin function and in cohesin-mutant AML, and such progenitors are more resistant to differentiation-inducing inflammatory signals ^35^. The present data add that after STAG2 loss the defect tracks the wiring of genes to one enhancer module and is sharpest in the IL-1-specific arm of the response. Consistent with these experimental observations, *STAG2*-mutant AML samples in BeatAML demonstrated reduced expression of the IL-1 pathway components *IL1RAP* and *IL18R1*, an association carried in that cohort by those receptor genes rather than by a program-wide shift. IL-1 signaling is not the only output of enhancer coherence. It is a measurable and testable validation that exemplifies how losing coherence changes cellular response. More broadly, these findings suggest that enhancer coherence may enable stem and progenitor cells to efficiently coordinate transcriptional responses to external signals and that loss of coherence may impair the ability of cells to appropriately interpret their environment.

The reversible GOLDILOX system provides evidence that the enhancer state at coherent elements is actively maintained by STAG2-cohesin. Rather than representing a fixed downstream consequence of prior cohesin dysfunction, coherent enhancer states remain dependent upon continued STAG2 activity and can be re-established following genetic restoration. These experiments therefore move enhancer coherence beyond a correlative observation and establish it as a dynamic and regulated chromatin state. The persistence of residual accessibility changes within one restored GMP population further raises the possibility that enhancer coherence and enhancer memory may be related but distinct phenomena. Future studies will be necessary to determine the extent to which coherent enhancer states can persist through transient perturbations and contribute to long-term cellular identity.

We propose that enhancer coherence represents a fundamental organizational principle of the epigenome. In this model, chromatin accessibility, histone modification, and DNA methylation are not independent features of enhancers but integrated components of a coherent regulatory state. STAG2-cohesin functions as a maintainer of this state, preserving enhancer fidelity and environmental responsiveness. More broadly, our findings suggest that disruption of enhancer coherence is one mechanism by which epigenetic regulators influence development and disease. We anticipate that enhancer coherence will provide a conceptual framework for understanding how diverse epigenomic layers are integrated to control cellular identity in development, homeostasis, and disease.

### Limitations of the study

The restoration experiment used two mice per group and measured accessibility only, so it shows that the accessibility of the coherent elements returns, not that the three layers return together. One wild-type animal sits on the knockout side of the LSK accessibility axis and is excluded from the wild-type reference; with it included, one of the two deficient mice no longer clears the wild-type range, and the deficiency contrast in LSK rests on the other (Table S7). The two wild-type recombinase arms also differ in the knockout direction on all eight readouts, by 0.82–1.46 times the deficiency at the gain classes (Figure S16G), and deficient and restored mice sit in different arms. Against wild-type mice of the same arm, WT Dre 1 included, the deficient shift at LSK three-layer gain elements falls from +0.28 and +0.49 to +0.12 and +0.28, with the restored mice at +0.04 and +0.08 (Table S7), so part of the deficient-to-restored contrast at these elements may be an arm effect. The residual GMP signal after restoration is carried by one of two restored mice, and in GMP one deficient mouse already falls inside the wild-type range.

Several measurements carry technical limits. Split-half reliability of the methylation change is 0.19, so the reported differences in methylated fraction understate the true ones. CTCF ChIP enrichment differs about fourfold between the genotype libraries, so CTCF occupancy is not compared between genotypes; CTCF function is assessed through insulation and the single-cell footprint instead. The GMP accessibility comparison is two libraries against two, which is why its interaction threshold is calibrated by permutation rather than taken from the model. Of the 122 ATAC-class elements, 37 carry an activity-by-contact link, so the propagation estimate for that class is computed on those 37.

The accessibility loss at M5 rests on bulk profiles of sorted LSK, which cannot separate a change within cells from a change in the make-up of the sorted population. In the scATAC-seq, among cells annotated as HSC/MPP or LMPP, the M5 share of accessibility did not differ between knockout and wild-type mice (difference, 0.00 log₂; 95% interval, −0.16 to +0.16; three mice per genotype), against −0.14 in bulk on the same measure (Table S5), so the single-cell data neither reproduce the loss nor, at this size, exclude it.

Sex is not independent of the design. The bulk RNA-seq LSK and GMP samples come from different animals of different sex, the bisulfite libraries are all female and the GOLDILOX cohort is all male, so the influence of sex on these results cannot be estimated and the cell-state contrast in the transcriptome carries sex with it. The genotype and interaction terms are within-cell-type contrasts and do not. This limits how far the differentiation-axis results generalize across sex.

The design has one time point. Enhancer coherence is measured at a single interval after excision and a single interval after restoration, so nothing here separates a state that is continuously maintained from one that is re-established slowly, and the kinetics of either direction are unknown. Relatedly, the coordinated responses we measure do not distinguish a mechanistically unified state from parallel consequences of one upstream event, such as altered transcription factor occupancy.

The human association rests on 43 *STAG2*-mutant cases in BeatAML and 5 in TCGA. The 26-gene IL-1/NF-κB set was assembled from the data analyzed here and is therefore not an independent test; scored as whole hallmark sets, no inflammatory program separates mutant from wild-type cases, and in TCGA 60% of the hallmark genes measured in both cohorts sit below zero, the direction reported for inflammatory gene sets in cohesin-mutant cases of that cohort ^35^, so a general downward drift in the mutant cases cannot be excluded. The cytokine stimulation RNA-seq used two mice per genotype, so its intervals and *P* values describe consistency across genes rather than across animals; its TNF-specific class holds 14 genes, so the comparison of the two cytokines rests on the 100 IL-1-specific genes measured in both arms, and genes induced by both cytokines are blunted in both. The IL-1β culture experiment has four replicate cultures per arm from 3 mice per genotype, so its intervals describe variation between cultures. The earlier culture experiment, which carries the interferon arm, used two mice per genotype, and the lower cell output of its *Stag2*-deficient cultures on IL-1β at day 4 did not repeat.

Finally, the published cohorts were analyzed as deposited, so participant ancestry, race, ethnicity and socioeconomic status were not available to us and no analysis stratified by sex or by any of those variables was possible.

## Resource availability

### Lead contact

Further information and requests for resources and reagents should be directed to the lead contact, Aaron D. Viny.

### Materials availability

Mouse strains generated in this study are available from the lead contact under a completed materials transfer agreement.

### Data and code availability

Raw and processed sequencing data generated for this study will be deposited at GEO and publicly available as of the date of publication. The ATAC-seq and RNA-seq libraries of sorted LSK and GMP analyzed here were generated previously and are available under GEO accessions GSE138003 and GSE138006 (SuperSeries GSE135031); they were re-processed from the deposited FASTQ files with the pipelines below. Processed tables used in the integrative analyses — the per-element layer matrices, the differential and interaction tables, the module assignment, the ABC link table and the COHERE fits — are deposited with the same accession. Human data are from cBioPortal studies aml_ohsu_2022 and laml_tcga_pan_can_atlas_2018. All analysis code is will be available as of the date of publication. Any additional information is available from the lead contact on request.

## Acknowledgments

This work was funded by NIH/NCI grants R37 CA286857 (A.D. Viny) and a Scholar award from the American Society of Hematology (A.D. Viny). A.D. Viny is a Damon Runyon-Doris Duke Clinical Investigator supported by the Damon Runyon Cancer Research Foundation (CI-120-22) and a Clinician Scientist Development Award from the Doris Duke Charitable Foundation. Y.C. and J.J.X. are supported by postdoctoral fellowships by the Walker Family and the Edward P. Evans Foundation Columbia MDS Center. V.Scoca is a recipient of a postdoctoral fellowship from the American Italian Cancer Foundation and Blood Cancer United (LLS) career development fellow. V.S.Sudunagunta was supported by an HONORS award from the American Society of Hematology and a Physician Scientist Support Foundation award from the American Society for Clinical Investigation. This research was funded in part through the NIH/NCI Cancer Center Support Grant (P30CA013696) and supported by the Clinical and Translational Science Awards (CTSA) grant (UL1TR001873) from the National Center for Advancing Translational Sciences (NCATS). We thank the Sulzburger Genome Center/Genomics and High Throughput Drug Screening at the Herbert Irving Comprehensive Cancer Center (HICCC), Flow Cytometry Core at the CSCI of Columbia University Irving Medical Center.

We are grateful for the support from the Abel Family Foundation and the Lewis, Kireopoulos, and Spear-Wein Families.

## Author contributions

Conceptualization, Y.C. and A.D.V.; methodology, Y.C. Y.Z., R.K., H.M. V.T. and A.D.V.; software, Y.C.; formal analysis, Y.C.; investigation, Y.C. R.D., J.X., V.S., E.P., A.D.V.; resources, A.D.V.; data curation, Y.C.; writing – original draft, Y.C. and A.D.V.; writing – review and editing, all authors; visualization, Y.C.; supervision, A.D.V.; project administration, A.D.V.; funding acquisition, A.D.V. All authors read and approved the final manuscript.

## STAR★METHODS

### EXPERIMENTAL MODEL AND STUDY PARTICIPANT DETAILS

#### Mice

All animal work was approved by the Institutional Animal Care and Use Committee of Columbia University Irving Medical Center (protocol AABX6654). *Stag2*^fl/fl^ mice (JAX#030902), in which the floxed exon at mm10 chrX:42,223,246–42,223,450 — the eighth of the 22 exons in the LSK transcript, and the exon targeted in the original allele — is flanked by loxP sites, were crossed to *Mx1*-Cre (JAX#003556). Cre-negative *Stag2*^fl^ littermates served as wild-type controls in every experiment. Recombination was induced with poly(I:C) (20 mg/kg intraperitoneally, four doses every other day from 6 weeks of age †); excision was confirmed two weeks after the last dose and mice were analyzed at least 8 weeks after it †. Deletion was confirmed in sorted populations by locus-specific PCR, RT–qPCR of the floxed exon and immunoblot for STAG2.

Animals were on a C57BL/6 background, backcrossed for 6 generations. Mice were group housed under clean conditions on a 12 h light–12 h dark cycle, with diet and water available ad libitum, 5 animals per cage. Animals were assigned to experimental groups by genotype and not randomized; Cre-negative littermates of the same sex were used as controls wherever littermates were available, and wild-type and knockout animals of a given assay were harvested and processed in the same session. Investigators were not blinded to genotype.

Mouse sex and age per assay are recorded in Table S1. The influence of sex on these results cannot be estimated from this design, because sex is not independent of it: the RNA-seq LSK and GMP samples come from different animals of different sex, so the cell-state axis of that design also carries sex; the bisulfite libraries are all female; and the GOLDILOX cohort is all male. The genotype and interaction terms are within-cell-type contrasts and do not carry sex. This is stated as a limitation to the generalizability of the differentiation-axis results in Limitations of the study.

For the restoration experiment, the GOLDILOX *Stag2* allele was used, in which Dre deletes *Stag2* and Cre restores it; on a wild-type allele both recombinases act as controls. Eight male mice aged 8 weeks at harvest were analyzed, two per group: WT Dre, WT Dre + Cre, GL Dre (*Stag2*-deficient) and GL Dre + Cre (restored). Animals were assigned by genotype and recombinase arm, not randomized; all eight were harvested and the libraries prepared in one batch. *Stag2* is X-linked, so each cell carries a single copy. One wild-type animal, WT Dre 1, lies on the knockout side of the LSK accessibility axis and is excluded from the wild-type reference; the analysis is reported both ways and the sensitivity is given in Table S7 and in Limitations of the study. Its *Stag2* RNA in LSK is the highest of the Dre arm (215 counts per million), so its position does not reflect loss of *Stag2* expression; among 56 per-mouse readouts, the one on which it differs most from the other three wild-type mice, apart from that axis, is the LSK share of recovered cells (0.195 against 0.141–0.155). No animal was excluded on any other ground.

#### Human cohorts

Two published cohorts were used without new patient recruitment: BeatAML (cBioPortal aml_ohsu_2022; 671 cases with RNA-seq, 43 carrying a protein-altering *STAG2* mutation and 628 *STAG2* wild type) and TCGA LAML (laml_tcga_pan_can_atlas_2018; 173 cases, 5 mutant and 168 wild type). Expression values are the cBioPortal median-referenced z scores.

Both cohorts are de-identified and publicly available, and both original studies obtained informed consent from all participants and approval from the institutional review boards of their contributing centers, as reported in the primary publications; no new human material was obtained and no new consent was sought for this analysis, which did not require review by the Columbia University Irving Medical Center Institutional Review Board. Participant characteristics are those released with the cohorts. Sex is recorded for both cohorts and age at diagnosis for BeatAML only. The 671 BeatAML samples come from 613 patients (346 male, 267 female), and age at diagnosis, recorded for 651 of the samples, has a median of 61 years (interquartile range 46–71). The 173 TCGA cases are 93 male and 80 female; the cBioPortal record of that study carries no age. Race and ethnicity are released with BeatAML only (race for 403 of the 613 patients, 368 of them White; ethnicity for 327, 31 of them Hispanic). Gender, ancestry and socioeconomic status are not released with either cohort and were therefore unavailable; no analysis was stratified by sex or by any of these variables, which limits how far the human association generalizes (Limitations of the study)

### METHOD DETAILS

#### Cell isolation and sorting

Bone marrow was flushed from femurs, tibiae and iliac crests, red cells were lysed, and lineage-positive cells were depleted with a biotinylated lineage cocktail and anti-biotin magnetic beads. Cells were stained for Sca-1, c-Kit, CD34 and CD16/32. LSK cells were sorted as Lineage^−^ Sca-1^+^ c-Kit^+^ and GMP as Lineage^−^ Sca-1^−^ c-Kit^+^ CD34^+^ CD16/32^+^ on a Sony MA-900 sorter with an 100-µm nozzle; post-sort purity exceeded 93%. The cells of the previously published ATAC-seq and RNA-seq libraries were sorted on a Sony SH800. Replicate structure per assay and condition (LSK wild type, LSK knockout, GMP wild type, GMP knockout) is: ATAC-seq 3, 3, 2, 2; H3K27ac CUT&RUN 3, 3, 3, 3; CTCF ChIP-seq 3, 4, 3, 4; WGBS 3, 4, 4, 4; in situ Hi-C 3, 3, 3, 3; RNA-seq 4, 3, 3, 4. The CUT&RUN experiment also carries one IgG library per cell type, which is the control its peaks were called against.

#### Liquid culture and stimulation

For the experiment of Figures 6E, 6F, S12A and S12B, SLAM HSC (sorted as LSK+Cd150+Cd48-; 400 cells per well) and GMP (1,000 cells per well) were sorted from wild-type and *Stag2*-deficient mice (3 mice per genotype) and cultured in RPMI + Il-3, IL-6, TPO, and FLT3-L with or without IL-1β at 25 ng/mL, four wells per arm. At days 4 and 8 the wells were stained for c-Kit, Sca-1, CD150, CD48, CD41, FcγR (CD16/32) and CD11b together with a viability dye and acquired on a BD FACSCelesta cytometer (FACSDiva 8.0.1.1). Events were gated in FlowJo 10.10.1 as cells, singlets and live cells, and live cells as CD150^+^ Sca-1^+^ (immature) or FcγR^+^ CD11b^+^ (myeloid). Live cells per culture are the live-gate events. Two cultures that yielded more than tenfold fewer live events than the other three of their arm (wild-type HSC without IL-1β at day 4, 27 events; wild-type GMP with IL-1β at day 8, 9,266 events) were excluded from every readout of that day. For the colony assay, HSC from the same sort (400 cells per dish) were plated in methylcellulose (M3434, StemCell Technologies) with the same cytokines, with or without IL-1β, four dishes per arm; at day 10 the colonies were counted and scored as G, M, GM, E or GEMM, and the cells of each dish were counted by flow cytometry. In the earlier experiment (Figures S12C and S12D), LT-HSC were sorted from wild-type and *Stag2*-deficient mice and cultured in the same basal media with or without IL-1β at 37C for 8 days. Total cell number and the HSC, LSK and myeloid fractions were scored by flow cytometry at days 0, 4 and 8, 3 mice per group. The interferon arm used interferon at 1 ng/uL in place of IL-1β and shares the control arms of the IL-1β arm of that experiment.

For stimulation RNA-seq, LSK cells were cultured and sequenced at rest and after IL-1β (DMSO or 1 ng/uL) and after TNF (DMSO or 1 ng/uL), two mice per genotype, each mouse sequenced in every condition. The twelve libraries are paired-end 2 × 150 bp, sequenced on an Illumina NovaSeq X series instrument, and were processed with nf-core/rnaseq 3.21.0 (below).

#### ATAC-seq

Omni-ATAC libraries were generated from 10,000 freshly sorted cells, tagmented for 30 min at 37 °C and amplified for 10 cycles, then sequenced paired-end 2 × 51 bp. GMP libraries were sequenced on a NextSeq 500 and LSK libraries on a HiSeq 2500. The ten libraries were generated previously (GEO GSE138003, whose sample records give these conditions) and were processed here with nf-core/atacseq 2.1.2 (Primary data processing, below). The element set is 117,246 501-bp windows built from the per-library summits (Peak atlases, below).

#### H3K27ac CUT&RUN

H3K27ac was profiled by CUT&RUN on 20,000 sorted cells bound to concanavalin-A beads with an anti-H3K27ac antibody (Epicypher) and pAG-MNase, without spike-in, alongside one IgG library per cell type. Libraries were sequenced paired-end 2 × 151 bp on an Illumina NovaSeq X series instrument and processed with nf-core/cutandrun 3.2.2 (below), which called peaks per library with SEACR in stringent mode against the IgG control of the same cell type, giving 2,455– 9,031 peaks across the twelve libraries. The union of the twelve peak sets gives 76,435 regions.

#### CTCF ChIP-seq

CTCF ChIP was performed on formaldehyde-crosslinked sorted cells with an antibody against CTCF (Cell Signaling Technology 3418S) †, with input chromatin processed in parallel; libraries were sequenced paired-end 2 × 50 bp on an Illumina HiSeq 4000. The fourteen CTCF libraries and four inputs were processed with nf-core/chipseq 2.0.0 (below), which called peaks per replicate with MACS2 in narrow mode against the input of the same cell type and genotype, giving 8,392–50,294 peaks across the fourteen libraries. Reproducible summits are replicate summits merged within 200 bp and called in at least two wild-type and two knockout replicates of the cell type: 2,190 in LSK and 15,436 in GMP.

#### Whole-genome bisulfite sequencing

Genomic DNA was bisulfite-converted and sequenced paired-end 2 × 101 bp on an Illumina NovaSeq 6000, 232–310 million read pairs per library, of which 141–183 million remained after deduplication (17–25% duplicates), giving a mean genome coverage of 8.6× to 11.2× per library (mean 10.0×) and about 40 million covered cytosines in CpG context per library. The fifteen libraries were processed with nf-core/methylseq 3.0.0 (below), which trims, aligns with Bismark, deduplicates and extracts per-cytosine CpG calls. Conversion efficiency, estimated from the cytosines in CHG and CHH context, was 99.2% to 99.4% in all fifteen libraries (non-CpG methylation 0.60%–0.78%). Per-replicate quality metrics are in wgbs_qc_out.

#### In situ Hi-C

Libraries were prepared with the Arima-HiC kit, whose two-enzyme digestion model (^GATC and G^ANTC) the processing used, and sequenced paired-end 2 × 101 bp on an Illumina NovaSeq 6000. The twelve libraries were processed with nf-core/hic 2.1.0 (below), twice: once per replicate and once with the three replicates of each condition merged. Three libraries were generated per condition and are kept separate for every replicate-level statistic.

#### RNA-seq

Total RNA was isolated from sorted cells by TRIzol extraction; LSK libraries were made by SMARTer amplification of full-length transcripts and sequenced on a HiSeq 2500, and GMP libraries by 3′ sequencing with SMART-Seq2 amplification and sequenced on a NextSeq 500 (sample records of GEO GSE138006). The seven LSK libraries are paired-end 2 × 50 bp and unstranded and the seven GMP libraries single-end 50 bp and forward-stranded, as inferred from the data by the pipeline, so the cell-state axis of the RNA design also carries library chemistry and read layout. These fourteen libraries were generated previously (GEO GSE138006, samples GSM4096554–GSM4096567) and were re-processed here from the deposited FASTQ files. All fourteen were processed with nf-core/rnaseq 3.17.0 (below) and summarized to gene level with tximport 1.30.0 (in the pipeline’s tximeta 1.20.1 container).

#### Single-cell libraries (GOLDILOX)

Lineage-depleted marrow from each of the eight mice was processed for scRNA-seq (Chromium Single Cell 3′ v4, GEM-X) and scATAC-seq (Chromium Single Cell ATAC v2); both sets of libraries were sequenced on Illumina NovaSeq X series instruments, the gene expression libraries with 2 × 151-bp reads and the ATAC libraries with 2 × 151-bp reads and a 16-base barcode read. Gene expression reads were processed with Cell Ranger 9.0.1 against refdata-gex-GRCm39-2024-A and ATAC reads with Cell Ranger ATAC 2.2.0 against refdata-cellranger-arc-GRCm39-2024-A, both mm39 (GRCm39) with GENCODE vM33 gene models. The analysis set is 58,783 scATAC-seq cells after quality control and 97,427 scRNA-seq cells.

### QUANTIFICATION AND STATISTICAL ANALYSIS

#### Primary data processing

Every bulk assay was processed with an nf-core pipeline ^36^ under Nextflow (23.10.0 for ATAC-seq; 24.04.4 for CTCF ChIP-seq and bulk RNA-seq; 24.10.3 for WGBS and Hi-C; 25.04.8 for H3K27ac CUT&RUN and stimulation RNA-seq), against the UCSC mm10 (GRCm38) iGenomes reference (genome.fa, genes.gtf, genes.bed) and its pre-built Bowtie2, STAR or Bismark index. The ATAC-seq, CTCF ChIP-seq and bulk RNA-seq runs were performed on AWS at Memorial Sloan Kettering; the H3K27ac CUT&RUN, WGBS, Hi-C and stimulation RNA-seq runs on the Columbia high-performance cluster under SLURM. Pipeline, Nextflow and tool versions below are the ones recorded in each run’s own pipeline_info directory, which is deposited with the data together with the validated sample sheet, the execution report and trace, the parameter JSON or software-versions YAML, and the MultiQC report. The launch scripts are in the code repository. Parameters not named here are pipeline defaults.

| **assay** | **pipeline** | **Nextflow** | **containers** | **libraries** |
|---|---|---|---|---|
| ATAC-seq | nf-core/atacseq 2.1.2 | 23.10.0 | Docker | 10 |
| CTCF ChIP-seq | nf-core/chipseq 2.0.0 | 24.04.4 | Docker | 14 + 4 input |
| H3K27ac CUT&RUN | nf-core/cutandrun 3.2.2 | 25.04.8 | Singularity | 12 + 2 IgG |
| WGBS | nf-core/methylseq 3.0.0 | 24.10.3 | Singularity | 15 |
| In situ Hi-C | nf-core/hic 2.1.0 | 24.10.3 | Singularity | 12 |
| RNA-seq | nf-core/rnaseq 3.17.0 | 24.04.4 | Docker | 14 |
| Stimulation RNA-seq | nf-core/rnaseq 3.21.0 | 25.04.8 | Singularity | 12 |

#### ATAC-seq

Ten libraries, three wild-type and three knockout in LSK and two and two in GMP, run with --aligner bowtie2 --narrow_peak true --macs_gsize 1870000000 and explicit paths to the mm10 FASTA, GTF and Bowtie2 index. The ENCODE mm10 blacklist v2 ^37^ (assets/blacklists/v2.0/mm10-blacklist.v2.bed) and the mitochondrial contig name chrM come from the pipeline’s own mm10 configuration. FastQC 0.11.9; Trim Galore 0.6.7 with Cutadapt 3.4; Bowtie2 2.4.4 with samtools 1.16.1 and pigz 2.6; libraries merged per sample and duplicates marked with Picard 3.0.0; alignments filtered with BAMTools 2.5.2 and samtools 1.15.1 (-F 0x004 -F 0x0008 -f 0x001 -F 0x0400 -q 1, plus the pipeline’s paired-end rule of absolute insert size ≤ 2,000 bp, NM ≤ 4 and no soft-clipped alignment); orphan reads removed; chrM and blacklist regions dropped with bedtools 2.30.0. MACS2 2.2.7.1 called narrow peaks per merged library (--keep-dup all --nomodel, effective genome 1.87 × 10^9^, default *q* < 0.05). HOMER 4.11 annotated them, featureCounts (Subread 2.0.1) scored the pipeline’s own consensus set, and QC used ataqv 1.3.1, Picard metrics, deepTools 3.5.1, DESeq2 1.28.0 and UCSC bedGraphToBigWig 445; the final alignments were sorted, indexed and summarized with samtools 1.17, and the pipeline’s own scripts ran under Python 3.8.3 to 3.11.0, R 4.0.3 and 4.1.1 and Perl 5.26.2. What the analyses here take from this run is the filtered merged-library alignments (*.mLb.clN.sorted.bam) and the per-library summit files, not the pipeline’s consensus peaks.

#### CTCF ChIP-seq

Fourteen CTCF libraries with four input libraries, one input per cell type and genotype, each CTCF library paired with the input of its own cell type and genotype in the sample sheet. Run with --aligner bowtie2 --narrow_peak true --macs_gsize 1870000000 --blacklist assets/blacklists/v2.0/mm10-blacklist.v2.bed. FastQC 0.11.9; Trim Galore 0.6.7 with Cutadapt 3.4; Bowtie2 2.4.4 with samtools 1.15.1; Picard 2.27.4 merge and MarkDuplicates; the same BAMTools 2.5.2 filter as for ATAC-seq without the soft-clip rule, with orphan and non-FR pairs removed. MACS2 2.2.7.1 called narrow peaks per library against its input at the default *q* < 0.05. QC used phantompeakqualtools 1.2.2, Preseq 3.1.1, deepTools 3.5.1, HOMER 4.11, featureCounts 2.0.1 and UCSC bedGraphToBigWig 377; genome coverage, the fraction of reads in peaks and the blacklist complement used bedtools 2.30.0, and the pipeline’s own scripts ran under Python 3.8.3 to 3.10.5 and R 4.0.3 and 4.1.1.

#### H3K27ac CUT&RUN

Fourteen libraries: one IgG per cell type, then three wild-type and three knockout per cell type, each target library pointing at the IgG of its own cell type as control. Run with --peakcaller MACS2,SEACR --macs2_narrow_peak true --macs_gsize 1870000000 --normalization_mode CPM --use_control true --clip_r1 8 --clip_r2 8 --three_prime_clip_r1 8 --three_prime_clip_r2 8. The mm10 FASTA, Bowtie2 index, GTF and gene BED were passed explicitly (igenomes_ignore true) and the blacklist is mm10-blacklist.bed from the pipeline’s assets. FastQC 0.12.1; Trim Galore 0.6.6 with Cutadapt 2.10; Bowtie2 2.4.4 end-to-end (--very-sensitive --no-mixed --no-discordant --minins 10 --maxins 700 --dovetail); alignments kept at MAPQ ≥ 20 within the complement of the blacklist with samtools 1.15.1 and sorted with 1.17; Picard 3.1.0 marked duplicates. The pipeline removes duplicates in the IgG controls and keeps them in the target libraries, which is its default for a histone mark, so the H3K27ac counts include duplicates. Fragment-extended coverage was scaled to counts per million with deepTools 3.5.1 bamCoverage and written as bigWig (UCSC bedClip 377, bedGraphToBigWig 445); normalization is CPM rather than the pipeline’s default spike-in scaling, and no spike-in was added. SEACR 1.3 called peaks per library in stringent mode with --seacr_norm non against that cell type’s IgG, scaled by the default --igg_scale_factor 0.5, and those twelve peak sets are the ones used here. MACS2 2.2.7.1 narrow peaks against the same control were produced as well and are not used. QC used Preseq 3.1.1, deepTools 3.5.1 fingerprint, correlation and PCA, bedtools 2.30.0 and 2.31.x, and the pipeline’s fragment-length histograms and peak-reproducibility plots (replicate_threshold 1.0).

#### Whole-genome bisulfite sequencing

Fifteen libraries from seven mice, three wild-type and four knockout in LSK and four and four in GMP. Each of the four knockout mice gave both an LSK and a GMP library, and three of the four wild-type GMP mice also gave an LSK library, so the cell-type contrast is within animal for all but one library. Run with --aligner bismark on a pre-built Bismark index and --clip_r1 10 --clip_r2 10 --three_prime_clip_r1 10 --three_prime_clip_r2 10. The methylation parameters are pipeline defaults and are recorded in the run’s parameter JSON as num_mismatches 0.6, no_overlap true, ignore_r2 2, ignore_3prime_r2 2, directional libraries, deduplication on, comprehensive false (CpG context only) and cytosine_report false. FastQC 0.12.1; Trim Galore 0.6.10 with Cutadapt 4.9 and pigz 2.8; Bismark 0.24.2 with the Bowtie2 backend in paired-end mode; deduplicate_bismark; bismark_methylation_extractor. The per-cytosine coverage files (*_bismark_bt2_pe.deduplicated.bismark.cov.gz) carry one row per covered cytosine in CpG context with its methylated and unmethylated read counts. Because cytosine_report is false the two strands of a CpG stay separate rows, and they were kept separate in every calculation here. A second, more heavily trimmed run of the same libraries exists in the laboratory’s records (--clip_r2 15 --three_prime_clip_r2 20, output directory out_additional_trim); it was not used, and the coverage files analyzed here are byte-identical to the run described above.

#### In situ Hi-C

Twelve libraries, three per condition, run twice from the same directory with --digestion arima --hicpro_maps true --bin_size 5000,10000,25000,50000,100000,250000,500000,1000000,2500000,10000000. The first run keeps the twelve libraries separate and takes the pipeline’s default resolutions for downstream calls (res_tads 40 kb, res_compartments 250 kb, res_dist_decay 250 kb). The second lists the three replicate FASTQ pairs of a condition under one sample name, so HiC-Pro (its scripts as bundled in nf-core/hic 2.1.0, which carry no release number of their own) maps each pair and pools the valid pairs before binning, and adds --res_tads 50000,20000 --res_compartments 50000,250000. Arima digestion is the two-enzyme model, restriction sites ^GATC and G^ANTC and ligation junctions GATCGATC, GATCANTC, GANTGATC and GANTANTC. HiC-Pro aligns each mate end-to-end with Bowtie2 2.4.4 (--very-sensitive -L 30 --score-min L,-0.6,-0.2 --end-to-end --reorder) and re-aligns the 5′ fragment of mates that cross a ligation junction (-L 20); pairs below MAPQ 10, multi-mapping pairs, duplicate pairs and pairs that are not valid products of the fragment map were discarded (min_mapq 10, keep_dups false, keep_multi false), with no fragment-size or insert-size filter. Matrices were balanced by ICE (iced 0.5.10; 100 iterations, lowest 2% of bins by coverage filtered, highest 0%, ε = 0.1) and written as multi-resolution .mcool with cooler 0.8.11. The pipeline’s own insulation and compartment calls use cooltools 0.5.1; other tools in the run are pairix 0.3.7, HiCExplorer 3.7.2, samtools 1.15.1 and 1.16.1, FastQC 0.11.9, Python 3.8.3 and MultiQC 1.14. The four condition matrices carry every contact map and per-element contact value in this work; replicate-level statistics come from the twelve per-replicate matrices. Insulation and compartment values in the figures were recomputed from these matrices with cooltools 0.7.1 at the resolutions given under Architecture measurements, and the pipeline’s own files were used for quality control only, so the two cooltools versions are listed separately in the key resources table.

#### RNA-seq

Fourteen libraries, seven LSK and seven GMP, run with --aligner star_salmon --remove_ribo_rna false. In effect for this run were --trimmer trimgalore, --skip_bbsplit, --skip_preseq, --deseq2_vst, min_trimmed_reads 10,000 and min_mapped_reads 5%. Strandedness was left at auto and resolved per library by Salmon against the pipeline’s thresholds (stranded 0.8, unstranded 0.1): unstranded (IU) for all seven paired-end LSK libraries and forward-stranded (SF) for all seven single-end GMP libraries, so library chemistry runs with the cell-type axis of this design. FastQC 0.12.1; Trim Galore 0.6.10 with Cutadapt 4.9; STAR 2.6.1d against the iGenomes index; Salmon 1.10.3 on the transcriptome alignments; gene-level summarization with tximport 1.30.0 in the tximeta 1.20.1 container (R 4.3.2) and SummarizedExperiment 1.32.0; the transcript FASTA for Salmon was written with RSEM 1.3.1, and reads were subsampled with fq 0.12.0 for the strandedness check. Every RNA analysis in this work starts from the pipeline’s salmon.merged.gene_counts.tsv. Picard 3.1.1, samtools 1.21, RSeQC 5.0.2, Qualimap 2.3, dupRadar 1.32.0, StringTie 2.2.3, bedtools 2.31.1 and DESeq2 1.28.0 ran as QC; the per-strand coverage tracks used for the exon-level measurements below are the pipeline’s bigWig files (UCSC bedClip 377, bedGraphToBigWig 469).

#### Stimulation RNA-seq

Twelve libraries, two wild-type and two *Stag2*-deficient mice each sequenced under control, IL-1β and TNF, all paired-end and all inferred unstranded. Same reference, aligner and gene-level output as above, with --remove_ribo_rna false and --extra_trimgalore_args “--clip_R1 8 --clip_R2 8”. Tool versions recorded for this run: FastQC 0.12.1; Trim Galore 0.6.10 with Cutadapt 4.9; STAR 2.6.1d; Salmon 1.10.3; tximport 1.30.0 in the tximeta 1.20.1 container with SummarizedExperiment 1.32.0; RSEM 1.3.1; fq 0.12.0; samtools 1.21; Picard 3.1.1; RSeQC 5.0.2; Qualimap 2.3; dupRadar 1.32.0; StringTie 2.2.3; bedtools 2.31.1; DESeq2 1.28.0 for quality control; UCSC bedClip 377 and bedGraphToBigWig 469.

#### Peak atlases

The element sets the analyses use are not the pipelines’ own consensus peak sets. For ATAC-seq and CTCF ChIP-seq, each library’s MACS2 summit file was first filtered to drop random, chrM, chrY and chrUn contigs and anything overlapping the ENCODE mm10 blacklist v2 (filter_MACS2peaks_blcklst_mm10.sh, bedtools intersect -v). Every surviving summit was then widened to a fixed window with BEDOPS --range 250 for ATAC-seq and --range 2000 for CTCF, the windows of all libraries were unioned, and a non-overlapping master list was built iteratively (createPeakAtlas_ATAC_fromSummits_all500bp.sh and …_all4000bp.sh, after the BEDOPS master-list recipe): merge the overlapping windows, keep in each merged interval the original window with the highest MACS2 score (bedmap --max-element), set aside every window it overlaps, and repeat on what is left until nothing remains. ATAC-seq gives 117,246 windows of 501 bp and CTCF 87,685 of 4,001 bp, on chr1–chr19 and chrX, each window named for the library whose summit won it. formatbed_toSAF_forFeatureCounts.pl converts the BED to the SAF that featureCounts reads. For H3K27ac the atlas is the union of the twelve SEACR stringent peak sets, 76,435 regions of median width 534 bp, which keeps chrY. Counting is described under Count matrices, normalization and per-element signal.

#### Reference genome and element definitions

Bulk data were aligned and analyzed on mm10 (GRCm38); GOLDILOX single-cell data are on mm39, and every bulk element set used with them was lifted mm10 → mm39 with UCSC liftOver and the chain file mm10ToMm39.over.chain.gz (-minMatch=0.9 for the module enhancers, the default 0.95 otherwise). Gene models and transcription start sites are from the mm10 RefSeq annotation ^38^, read from the UCSC mm10 refGene table (file dated 2026-05-25): 32,990 distinct start sites of 26,202 gene symbols on chr1–chr19, chrX and chrY. Interval operations used bedtools 2.31.1 and bioframe 0.8.0 ^39^; tracks were read with pyBigWig 0.3.25.

Promoters are 2,500-bp windows around the transcription start site, taken strand-aware from 2,000 bp upstream to 500 bp downstream (n = 25,919 distinct windows; 142 of them carry two or more transcription start sites and are counted once). Enhancers are the regions of the H3K27ac union peak set that do not overlap a promoter window (n = 65,599; median width 483 bp, maximum 64,611 bp). The two classes together form the 91,518-element layer matrix of Figure S1A. The integrated element table (Table S1) is a different row set: the ATAC consensus peak windows, 106,059 of them at 501 bp each, carrying single-cell lineage labels, HOMER peak-type annotation and nearest-gene assignment. Of the enhancers, 50,313 receive a wild-type module label (below). The FANTOM5 mm10 enhancer atlas ^40^ was used for annotation only.

For ATAC, CTCF and H3K27ac, bigWig bins with no reads were counted as zero rather than treated as missing. For WGBS, positions without a covered CpG were left empty and never set to zero.

#### Count matrices and per-element signal

Reads were counted per element with featureCounts: for ATAC and CTCF with version 2.0.1 (-O -Q 10 -p -M -T 8 -F SAF) over that assay’s own summit-merge atlas, 501-bp windows for ATAC and 4,001-bp for CTCF, run beside the pipeline on its filtered merged-library alignments; for H3K27ac with version 2.0.2 (-p --countReadPairs -T 8 -F SAF, each fragment counted once) over the 76,435-region union on the cutandrun target alignments.

For between-genotype comparisons, libraries were scaled by median-of-ratios size factors read off the tracks rather than off the count matrix. Let x(i, j) be the mean signal of library j over ±200 bp of peak center i, taken at 5,000 peak centers drawn at random from that assay’s own peak set and kept only where every library of the comparison has positive finite signal, and let g(i) be the geometric mean of x(i, 1) … x(i, J) over the J libraries of the comparison. The size factor of library j is the median over i of x(i, j)/g(i).

For the between-cell-type promoter comparison in Figure 1B, H3K27ac libraries were divided by their median-of-ratios factor at the 13,383 H3K27ac peaks within 2 kb of a transcription start site (GMP/LSK factor 1.24). Because size factors are set at peaks, a genome-wide shift in ATAC, H3K27ac or CTCF is not identifiable from these data: scaled by sequencing depth instead, the median enhancer H3K27ac change is −0.37 log_2_ with all three knockout libraries below wild type, and with peak-based factors it is 0.00 (Figure S5D).

Per-enhancer methylation is an unweighted mean over covered cytosines, not over reads. With M(c) and U(c) the methylated and unmethylated read counts at cytosine c, m(e) is the mean of M(c)/(M(c) + U(c)) over the cytosines of element e with M(c) + U(c) ≥ 5, evaluated where there are at least 3 such cytosines. The two strands of a CpG count separately, and a deeply covered cytosine carries no more weight than a shallow one.

The wild-type framework of Figure 1 is read from tracks rather than counts, and replicates enter it per assay: H3K27ac is the mean of the three wild-type replicate tracks of each cell type, each divided by its own median-of-ratios factor at the TSS peak set; CpG methylation is the per-group mean over replicates; ATAC and CTCF enter as one pooled wild-type track per cell type. Every statistic in that figure — medians, areas under the ROC curve and Spearman correlations — is taken across elements, with the element as the unit of observation, and no panel there uses replicate variance or reports a *P* value. Repeating panel 1E one wild-type replicate pair at a time, from the individual replicate tracks and coverage files, reproduces it. With the classes held at their published definition, the per-replicate medians run from 0.038–0.040 to 0.130–0.135 for ATAC at opened enhancers (area under the curve 0.97–0.99) and from 0.128–0.136 to 0.039–0.041 at closed enhancers (0.02–0.03); 0.285–0.302 to 0.856–0.911 for H3K27ac at opened (0.87–0.91) and 0.674–0.694 to 0.199–0.223 at closed (0.16–0.19); CTCF separates neither class in any pair (0.48–0.58); and the methylation change is −0.119 to −0.110 at opened enhancers against −0.021 to −0.015 at closed and −0.025 to −0.023 at the rest. Defining the classes within a single replicate pair instead gives 1,277–1,732 opened and 2,185–5,563 enhancers closed, with the per-pair log_2_ fold change correlating with the pooled value at ρ = +0.77 to +0.94. Methylation differences are reported in percentage points or as a difference in methylated fraction, as stated per panel.

Per-element Hi-C local contact is the total balanced contact of the element’s own bin with its neighborhood. With K the balanced matrix at 20-kb bins and b(e) the element’s bin, L(e) is the sum of K(b(e), j) over the bins j within w = 10 bins of b(e), a ±200-kb row sum that keeps the diagonal, computed per genotype and kept only where both genotypes are positive; the change is log_2_(L(KO) / L(WT)). Per-element compartment eigenvector and insulation values were assigned from the condition’s own track by maximum overlap.

#### Excision at the floxed exon

The deleted interval was taken from the data as the span of lost coverage shared by both knockout cell types: 200-bp bins over *Stag2* (mm10 chrX:42,149,412–42,250,419) in pooled WGBS CpG coverage and in the pooled ATAC tracks, each scaled by its mean chrX coverage, give chrX:42,222,800–42,223,600, which contains the exon chrX:42,223,246– 42,223,450. Per-exon RNA coverage was summed over each of the gene’s 22 exons from the per-replicate stranded bigWigs, taking per library the strand with the larger total, divided by exon length, and expressed as a ratio to the mean per-base coverage of the other 21 exons. Residual floxed-exon RNA is that ratio divided by the mean over wild-type libraries; the pooled value per group sums reads across the group’s libraries before the ratio. WGBS coverage of the deleted window is the summed read count over its 10 CpGs divided by the library’s mean coverage per CpG over chrX:42,215,000–42,222,500 and chrX:42,223,900–42,232,000. Whole-gene *Stag2* and the *Stag1*:*Stag2* ratio are salmon gene-level counts per million. Cohesin-module estimates are the DESeq2 log₂ fold changes of the within-cell-type genotype contrast with ± 1.96 standard error intervals.

#### Differential analysis and design

Counts were analyzed with pyDESeq2 0.5.4. Each assay was fitted as ∼ cell state + genotype + cell state:genotype across all samples at once, with LSK and wild type as reference levels, so the genotype term is the knockout − wild-type effect in LSK and the knockout − wild-type effect in GMP is the genotype term plus the interaction term. For WGBS the same design was fitted per enhancer as a linear model on logit methylation, logit m = ln(m / (1 − m)). Count normalization in these fits is pyDESeq2’s own median-of-ratios on the count matrix; the track-level factors above are used only where a panel reads signal from tracks. *P* values were adjusted by Benjamini–Hochberg within each term. Features whose adjusted *P* was filtered out are counted as not called. Numbers tested: 107,437 ATAC peaks, 75,767 H3K27ac regions, 13,632 genes and 53,437 enhancers for methylation (Figure S5C). Within-cell-type genotype contrasts for the element-level change used in Figures 1–7 were fitted separately per cell type with DESeq2 1.50.2 in R 4.5.2 for accessibility, H3K27ac and CTCF (design ∼ genotype, on elements with at least 10 reads in at least half of the libraries, rounded down); a feature is called at FDR < 0.1 and |log_2_ fold change| > 0.585 unless stated otherwise. Among the 106,059 windows of Table S1, 16 of the 2,086 on chrX are called in LSK (7.7 per 1,000, against 16.7–25.2 per 1,000 on the autosomes); all 16 are H3K27ac calls, and chrX carries no accessibility call where about 14 are expected at the autosomal rate.

Of the four interaction tests, two have essentially no power at this design and are not interpreted anywhere in this work: among large estimates, the fraction reaching *q* < 0.05 on the interaction term is 1.69% for H3K27ac and 1.94% for RNA but 0.01% for ATAC and 0.00% for WGBS (Figure S5C).

#### Permutation calibration of thresholds

Nominal thresholds were calibrated by refitting each contrast on permuted genotype labels. Labels were permuted within cell type; permutations that reproduce or completely invert the true labelling in either cell type were discarded, and five surviving permutations were used. With N(t) the number of calls the true fit returns at threshold t and N(perm, t) the number a permuted fit returns at the same threshold, the empirical false-discovery rate at t is the mean of N(perm, t) over the five permutations divided by N(t), counting calls after the effect-size filter on both sides. For the LSK genotype contrast, nominal *P* < 0.01 calls 2,502 elements at 4.8% against 565 from Benjamini–Hochberg at FDR < 0.1. For the GMP genotype contrast, where Benjamini–Hochberg returns no calls, nominal *P* < 0.001 calls 86 at 5.3%. For the ATAC interaction term, nominal *P* < 0.05 runs at 47.1% and *P* < 0.001 calls 159 at 7.8%.

#### Interaction classes and their controls

The **H3K27ac class** is the set of enhancers with an H3K27ac genotype × cell-state interaction at Benjamini–Hochberg FDR < 0.1 and interaction log_2_ fold change < −0.585, that is, a stronger genotype effect in LSK: 430 regions. Of the 619 regions reaching that FDR, 598 carry an interaction estimate beyond ±0.585, 430 with a stronger effect in LSK and 168 with a stronger effect in GMP.

The **ATAC class** is the corresponding set in accessibility. At FDR < 0.1 the ATAC interaction term returns two calls, so the threshold used is the permutation-calibrated nominal *P* < 0.001 (159 elements, empirical false-discovery rate 7.8%); 122 of those have interaction log_2_ fold change < −0.585 and form the class. Each class is named for the assay in which its interaction was detected. The two classes share one element among the 15,845 enhancers carrying all eight responses (Figure 4E). Both classes were removed by coordinate overlap from the element set before the decile grids of Figure 4A and the coordinated sets of Figure 7G were defined, clearing 413 of the 29,003 elements measured in both assays and leaving 28,590.

Each class is therefore counted on four different sets, and all four numbers appear in the figures. The H3K27ac class is 430 differential H3K27ac regions; those regions overlap 510 elements of the integrated set, contributed by 350 of the 430 (Figure 2G); 390 of the elements carry a wild-type module label and a bulk accessibility measurement, which is the set used in Figure 7G; and 334 lie in the module-assigned enhancer set used for the module enrichment of Figure 5F. The ATAC class is called on 159 elements at the calibrated threshold, of which 122 also pass the interaction effect-size filter and form the class; 80 of those 122 carry a module label and a bulk measurement (Figure 7G), and 37 carry an activity-by-contact link, which is the set behind the propagation estimate of Figure 4G. Counts quoted in the Results are the 430 and the 122 unless the text says otherwise.

Matched controls are H3K27ac regions that respond to genotype at FDR < 0.1 and |log_2_ fold change| > 0.585 without a cell-state interaction: 2,577 regions. These serve as the HOMER background for both classes, as the comparison set in Figure 2G (2,338 control elements after placing them on the integrated element set by overlap, against 510 target elements from 350 of the 430 regions) and, randomly subsampled to 1,200, as the control profile in Figure S8A. In Figure 2G, 101 of the 350 regions contribute more than one element, so those *P* values treat neighboring elements as independent.

#### Coordinated, three-layer and two-layer sets

Enhancers were ranked within each cell type by their knockout − wild-type change in each layer. The two-layer sets are the top and bottom deciles of both the accessibility and the H3K27ac change (coordinated gain, 800 enhancers; coordinated loss, 525). The three-layer sets additionally require the extreme decile of the methylation change: 209 gain and 92 loss elements in LSK, 44 gain in GMP. Enrichment is reported over the count expected if the layers moved independently. With n elements ranked, L layers held at an extreme decile and p(l) = 0.1 the marginal probability in layer l, enrichment is the observed count divided by n × p(1) × … × p(L), so the expectation is n/100 at a two-layer corner of a decile grid and n/1,000 for a three-layer set, and *P* values are one-sided binomial tests against it. The corner counts of Figure 4A (729, 517, 73 and 209 in LSK) are computed on a different element set from the class counts of Figure 7G and are not interchangeable with them. The 209 enhancers in the top-left corner of Figure 4A share no elements with the 209 three-layer gain elements: that corner requires accessibility in the bottom decile and the three-layer set requires it in the top.

#### Architecture measurements

Compartment eigenvectors were computed with cooltools 0.7.1 eigs-cis at 160-kb resolution without a phasing track, so saddle corners are labeled by eigenvector rank rather than as A and B. Saddles are observed/expected cis contact between 160-kb bins grouped into 50 quantiles of the eigenvector of one wild-type LSK replicate, with the same bin order in all four conditions, and are drawn as log_2_. Saddle strength is taken on the ratio itself, before any log. With s(low, low) and s(high, high) the mean of the saddle over the 10 × 10 block at each end of the eigenvector and s(low, high) the mean of both off-diagonal corner blocks, strength is the mean of s(low, low) and s(high, high) divided by s(low, high).

The genotype change in compartment strength was computed by five estimators — replicate-averaged genome-wide saddles, pooled libraries at raw and at matched cis depth, and the per-chromosome mean at raw and at matched depth — and is reported as the range over the five, which is not a confidence interval. Per-chromosome unanimity was tested by a two-sided sign test, repeated for three corner sizes and for bins ordered by the wild-type or the knockout eigenvector; at raw depth the knockout was higher on every evaluable chromosome in all 12 of these tests, six per cell type.

Insulation scores and boundaries were called with cooltools 0.7.1 insulation at 20-kb resolution. Boundary-pileup maps use 20-kb bins over ±400 kb around 4,000 LSK boundaries with the three replicates pooled per genotype. Boundary strength on such a pileup m is the contact within each side over the contact across the boundary. With a the bins from −w to −2 and b the bins from +2 to +w, so that the boundary bin and its immediate neighbors are left out, B(w) is the mean of m(a, a) and m(b, b) divided by the mean of m(a, b) and m(b, a), where m(a, b) is the mean of the pileup over that block. B was computed at w = 5, 8, 12 and 19 bins, that is ±100, ±160, ±240 and ±380 kb, and compared between three wild-type and three knockout LSK libraries by the two-sample interval below. The insulation rows of Figures 2E and 2F are 100 times the mean per-bin change in insulation divided by the standard deviation of wild-type insulation across bins, with bins as the unit of observation, a 95% interval from 1.96 standard errors of the mean difference and a one-sample t test against zero.

Aggregate peak analysis used 10-kb bins over ±200 kb at CTCF anchor pairs on chromosomes 1, 2, 11, 17 and 19 (8,151 pairs in LSK and 8,755 in GMP, of 25,000 per cell type genome-wide). Two summaries are reported: the mean of the central 7 × 7 bins (Figure 2D) and that mean divided by the mean of the four 6 × 6 corners of the observed/expected pileup (Figure S3H).

Three-against-three library comparisons in this block are reported as a percentage of wild type with a t interval on four degrees of freedom: 100 × (mean(KO) − mean(WT))/mean(WT), with half-width 100 × t(0.975, 4) × s × √(2/3)/mean(WT), where s² = (var(WT) + var(KO))/2 is the pooled variance of the three-library means.

Two of the Figure 2 contact rows are pileup measures and not the per-element contact L(e) above. Local contact at the H3K27ac class piles 10-kb bins over ±200 kb at the class elements and at their matched controls, takes the mean over the central ±40 kb or ±100 kb block with the diagonal and the first off-diagonal excluded, and divides the class value by the control value of the same library. Short-range over long-range contact is the mean balanced contact at 30–100 kb over the mean at 1–10 Mb, read off each library’s smoothed contact-versus-distance curve.

Twelve-library measures — the aggregate peak score, local contact at the H3K27ac class over its control, and short-range over long-range contact — were estimated instead by ordinary least squares with cell type as a blocking factor, regressing the library’s value on indicators for knockout and for GMP; the effect is 100 times the knockout coefficient divided by the wild-type mean.

The smallest detectable change at 80% power and two-sided α = 0.05, (1.96 + 0.84) × SD × √(2/n) as a percentage of the mean, is 3.3% of the mean aggregate peak score at n = 3 per group, against 12.1% for a complete loss of loop enrichment (Figure S3I).

#### CTCF

CTCF ChIP signal is not compared between genotypes. At the 2,190 reproducible LSK summits the pooled knockout track is 3.87-fold the wild-type track at the summit and 1.61-fold at 7–10 kb, and per-library median MACS2 fold enrichment at the reproducible summits spans 6.1–12.2 in LSK wild type and 10.9–29.1 in LSK knockout, up to 2.7-fold within one genotype (Figure S3J). CTCF enters this work in three forms that do not depend on ChIP efficiency: as a wild-type signal compared between cell types after peak-based scaling (Figures 1D and S1B, with the scaling uncertainty given in the legend of Figure S1B); as Hi-C insulation at 20-kb bins carrying a strong CTCF site against bins without one (Figures 2E and S3G); and as the Tn5 insertion footprint at CTCF motif occurrences inside CTCF ChIP peaks, measured in scATAC-seq (Figures 2F and 7I; the GOLDILOX version is Figure S16E). Within-genotype coupling of CTCF to the other layers is reported in Figures 3D, 3E and S1G; its loading in COHERE is identified by cross-layer covariance while its variance split is not (below).

#### Measurement reliability and disattenuation

Two reliability estimates are used and are not interchangeable.

Reliability of the signal level, per cell type, layer and genotype, is the mean pairwise Spearman correlation between replicates at elements, Spearman–Brown corrected to k replicates as kr/(1 + (k − 1)r), where r is the mean correlation over the k(k − 1)/2 replicate pairs. In LSK wild type these are 0.98 (accessibility), 0.93 (H3K27ac), 0.97 (methylation) and 0.63 (CTCF); CTCF is the lowest value in the set and rises to 0.90 in the LSK knockout.

Reliability of the change is the split-half reliability: replicates of each genotype are split at random into two halves, giving two independent estimates of each element’s change, and the two estimates are correlated. With r the mean Spearman correlation between halves over 40 random splits, the Spearman–Brown correction to the full sample is the k = 2 case, 2r/(1 + r). In LSK these are 0.55 (accessibility), 0.29 (H3K27ac), 0.25 (CTCF) and 0.19 (methylation); in GMP, 0.14, 0.34, 0.20 and 0.13 (Figure S5F).

The coupling changes of Figure 3E are disattenuated with the level reliabilities above, each genotype corrected by its own: for layers a and b the correlation is divided by the square root of the product of the two level reliabilities of that genotype, and the change is the corrected knockout value minus the corrected wild-type value. Raw and corrected values are both given in the legend. Intervals are from 2,000 bootstrap resamples of elements.

#### COHERE

COHERE models the measured knockout − wild-type change D(e, l) of element e in layer l as one shared response plus a layer-specific change plus measurement error,

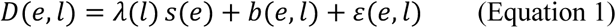

with s(e) ∼ N(0, 1) the shared response, b(e, l) ∼ N(0, ψ(l)) a change confined to that layer, and ε(e, l) ∼ N(0, c(l) × S(e, l)²) measurement error. Integrating s(e) out gives the likelihood that is fitted: the vector of an element’s observed layers is multivariate normal with mean zero and

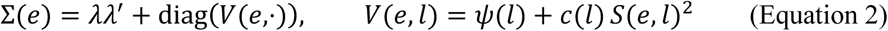

restricted to the layers that element has, with λλ’ the outer product of the loading vector. Layers enter standardized and with methylation sign-reversed, so activation is positive in every layer and λ(l)² + ψ(l) + c(l) × mean(S(e, l)²) = 1 splits each layer’s measured change into shared, layer-specific and error components.

S(e, l) is the Wald standard error of the log ratio, recovered per element from the differential output by inverting the Benjamini–Hochberg adjustment to a raw P and reading the standard error off the Wald statistic. With m features tested and rank(e) the element’s rank in the adjusted *P* values, the raw P is P(adjusted) × rank(e)/m and S(e, l) = |log_2_ FC| / Φ⁻¹(1 − P/2). Where the inversion is not usable the value is filled from the layer’s median S against baseMean. The absolute scale of S is not assumed: c(l) is fitted, which is identified because S varies with read depth while ψ(l) does not. Fixing c = 1 produces Heywood cases.

The model is fitted by maximum likelihood with L-BFGS-B from several starts per fit, on 65,599 enhancers. An element measured in a subset of layers contributes through the layers it has and is not dropped. The posterior shared response of an element, used wherever a per-element coherence value is plotted, is the conditional mean of s(e) under Equation 2,

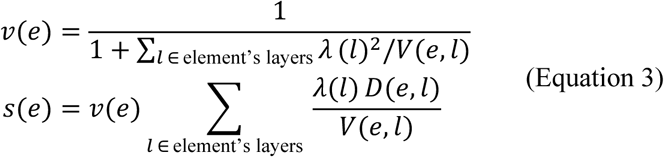

with v(e) its posterior variance. The local false sign rate follows from it as the smaller of Φ(0; s(e), √v(e)) and 1 − Φ(0; s(e), √v(e)).

The test for coordination is λ = 0, the same model with every layer moving on its own; no mean structure enters either side, so the likelihood difference is cross-layer covariance alone. Evidence is reported as ΔBIC = 2(log L(λ) − log L(λ = 0)) − 4 ln n, the penalty running on the four loadings. Five-fold cross-validation on elements repeated the comparison out of sample: the one-factor model and the null were each fitted by maximum likelihood on four folds and scored on the fifth, and the five held-out scores were summed. The held-out gain was +1,877.5 in LSK and +193.4 in GMP, positive in all five folds of both, against −1.7 and −4.4 on permuted inputs that break the cross-layer structure. Twice the gain less the penalty on the 52,479 elements each fit uses is 3,711 and 343, against the ΔBIC of 3,725 and 351. Module and neighborhood structure is read off the posterior afterwards and is not fitted into the likelihood. The cross-layer correlation the model implies once measurement error is removed is λ(l)λ(l′) divided by √((λ(l)² + ψ(l))(λ(l′)² + ψ(l′))).

Controls: shuffling each layer’s element labels independently (ΔBIC −36 in LSK and −42 in GMP, against a floor of −4·ln n = −44.4); holding the error scale constant over depth; refitting on six and on sixteen half-samples, over which the identified product λ(accessibility) × λ(H3K27ac) ranges 0.251–0.279 and 0.249–0.281 in LSK; and comparison of the posterior with the RNA change of the ABC-linked gene, which never enters the fit. Individual loadings trade off when ψ sits at its boundary, so the product rather than a single loading is quoted as the identified quantity. ψ(methylation) sits at its lower bound in the GMP fit, so that loading absorbs all of the layer’s non-error variance and the GMP split between layer-specific change and error is weakly determined. CTCF’s standard error is flat against read depth, so its layer-specific and error components are not separately identified; its loading is.

A joint model was also fitted over both cell types at once, with the eight layer-by-cell-type changes of an element stacked and one factor per cell type,

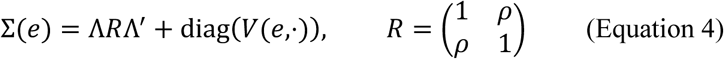

where Λ is block diagonal, carrying the LSK loadings on the LSK rows and the GMP loadings on the GMP rows, and ρ is the correlation between the two cell types’ factors. Loadings are reported unit-norm per cell type with the scale moved into the factor covariance, and the nested likelihood-ratio tests of Figure S6G follow from this fit: a shared loading shape with a cell-specific scale sets Λ(l, cell) = shape(l) × k(cell). Leave-one-layer-out validation (Figure S6F) hides each layer in turn, refits on the rest, and scores the posterior against the hidden layer on the elements measured in both the hidden and the baseline layer, with a local false sign rate of 0.05 used to define confident gains.

#### Spatial agreement of the response

Pairwise agreement between enhancers is the Pearson correlation of their knockout − wild-type changes over the pairs that fall in a distance bin. With D(e) the change at element e and the pair taken once, the upstream member first, r(d) is the correlation of D(e) with D(e′) over the pairs in bin d, in bins of 0–25, 25–50, 50–100, 100–200 and 200–400 kb, on up to 150,000 sampled pairs per bin, with bins holding fewer than 300 pairs dropped. Two nulls and two contrasts are used: a difference containing only noise (wild-type replicate 1 minus replicate 2) over the same pairs; pairs inside one wild-type domain against pairs crossing a boundary, with pair counts matched; and pairs in the same wild-type module against pairs in different modules. Domains are the intervals between adjacent called boundaries (median length 480 kb, interquartile range 340–700 kb in both cell types). Bins whose two pair populations differ more than fivefold in count are marked and not interpreted.

#### Wild-type enhancer modules

The 50,313 enhancers with complete wild-type measurements were clustered by k-means on six z-scored wild-type features: H3K27ac, accessibility and CpG methylation in LSK and in GMP. No knockout data entered the clustering, and CTCF was not used as a feature. k = 6 was adopted; modules are numbered by increasing mean H3K27ac gain from LSK to GMP. A fresh fit at k = 6 (KMeans in scikit-learn 1.9.0, ten initializations, random seed 0) reproduces the labels exactly (adjusted Rand index 1.000). Stability was assessed by mean silhouette on 5,000 sampled enhancers, the percentage drop in within-cluster sum of squares from k − 1 to k, and the median adjusted Rand index between the full fit and fits to twenty random 80% subsamples, over k = 2–12; at k = 6 the subsample adjusted Rand index is 0.988 and the per-module Jaccard index against the best-matching subsample cluster is 0.979–0.997 (Figure S9A).

#### Enhancer–gene links and propagation

Enhancers were linked to genes with the activity-by-contact model. With A(e) the activity of element e, C(e, g) the balanced contact between the element and the gene’s transcription start site in the cell-type-matched Hi-C map, and W(g) the candidate elements within ±1 Mb of that start site, ABC(e, g) is A(e)C(e, g) divided by the sum of A(e′)C(e′, g) over e′ in W(g), with A(e) = √(ATAC(e) × H3K27ac(e)). So the score is normalized per gene and a gene’s links sum to 1 before thresholding: it is the share of that gene’s contact-weighted activity that one element contributes. The link table holds 301,811 element–gene pairs with an ABC score of at least 0.02, covering 42,790 enhancers and 24,922 genes (median score 0.038; 64% below 0.05). Links are joined to elements by element midpoint.

Propagation was tested two ways. Per element, the Spearman correlation between the element’s change in a layer and the RNA change of its linked gene (Figures S6E and S9I). Per gene, the Spearman correlation across genes between enhancer ΔH3K27ac and the ΔRNA of the ABC-linked gene, compared with the distribution over size-matched random enhancer sets drawn from all enhancers; the observed value is reported with its 95% interval and as a z against that null, and the same ΔH3K27ac measure is used for every set compared, including the ATAC class (Figure 4G). Pairwise differences between sets are differences in Fisher z. With z(ρ) = atanh ρ, Δz = z(ρ₁) − z(ρ₂) is divided by its standard error √(1/(n₁ − 3) + 1/(n₂ − 3)) and referred to the standard normal, two-sided (Figure 4H).

#### Motif analysis

Known-motif enrichment was computed with HOMER v5.1 findMotifsGenome.pl on mm10 (HOMER genome package mm10 v7.0) with -size 200 -nomotif. For the two interaction classes the background is the 2,577 matched controls defined above; enrichment is reported as −log_10_ P and as the log_2_ ratio of the percentage of class elements carrying the motif to the percentage of controls (Figure 4F). For the coordinated sets, motif occurrence in coordinated gain relative to coordinated loss is summarized per transcription factor family as a log_2_ ratio (Figure 4B). Module motif enrichment (Figure S9C) uses HOMER’s own −log P against its default background. The log base of HOMER’s reported −log P is not recorded in its output.

#### Program scan and gene set enrichment

The unit of the program scan is an ABC link from a module enhancer to a gene expressed in LSK (mean log_2_(CPM + 1) > 1 over the twelve stimulation RNA-seq libraries; 129,022 links to 11,211 genes). For gene g let k(g, m) be the number of its links that come from module-m enhancers and n(g) its total number of links, and let R(m) be the same share over all linked genes. The per-gene deviation from that share is D(g, m) = k(g, m) − n(g)R(m), and a program’s score is the sum of D over its genes against a null that holds the genes’ linked-enhancer count fixed. Genes were split into deciles b of linked-enhancer count; with c(b) of the program’s genes in decile b, N(b) genes in the decile, and μ(b, m) and σ²(b, m) the mean and variance of D within it,

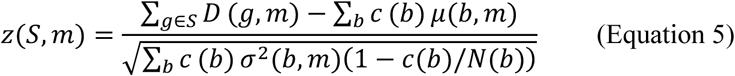

the finite-population form for stratified sampling without replacement. Fold enrichment is the program’s M5 share over

R(m). For the IL-1β set this analytic z agrees with the estimate from 10,000 random gene sets drawn the same way, which is how the smaller scan was run.

2,764 programs with 15–500 linked genes were scanned: 49 MSigDB hallmarks ^41^, 940 Reactome, 1,767 GO biological process and 8 sets defined from this study’s LSK RNA-seq, which enter at 10 or more linked genes (genes induced or repressed by IL-1β or by TNF in wild type, mean log_2_ change over the two mice beyond ±1, with the stimulated level above 5 log_2_ CPM for induction and the resting level above 5 for repression; genes up in wild-type GMP or LSK, |log_2_ fold change| > 2 and adjusted *P* < 0.01; genes up or down in the knockout, |log_2_ fold change| > 0.5 and adjusted *P* < 0.05). The hallmark, Reactome and GO sets are the Enrichr libraries MSigDB_Hallmark_2020, Reactome_2022 and GO_Biological_Process_2025, read through gseapy 1.3.0, with human gene symbols matched to mouse symbols by capitalization. *P* values are one-sided on z and were adjusted by Benjamini–Hochberg over 16,584 tests (2,764 programs × 6 modules).

Gene set enrichment analysis was run with gseapy 1.3.0 on all 11,873 expressed genes ranked by the DESeq2 Wald statistic (pyDESeq2 0.5.4) for the named contrast, with 10,000 gene-set permutations. Module target genes are the genes whose ABC links come mostly from that module’s enhancers (179 genes for M5). Residualized rankings were produced by regressing the ranking statistic on the named covariate — the wild-type GMP/LSK log_2_ fold change, the TNF statistic or the IL-1β statistic — and ranking on the residual.

#### Stimulation RNA-seq

Cultured LSK libraries were analyzed with the design ∼ mouse + stimulus, two mice per genotype, each mouse sequenced at rest and after each stimulus, so induction is a within-mouse difference of log_2_(CPM + 1). Induced gene sets were defined as induced by more than 1 log_2_ and expressed above 5 log_2_ CPM after stimulation, separately in wild type, in knockout and in the genotype average. Knockout − wild-type differences in induction are reported as the median of the per-gene paired difference with a 95% bootstrap interval over genes (4,000 resamples) and a two-sided Wilcoxon signed-rank P. With two mice per genotype these intervals place the median and do not replicate it. Both IL-1β and TNF signal through NF-κB, so this design does not separate a blunted inflammatory response from a blunted response to any stimulus.

#### Human AML analysis

Per-gene comparisons between *STAG2*-mutant and *STAG2* wild-type cases use two-sided Mann–Whitney U tests with Bonferroni adjustment over the gene panel tested (14 receptor-panel genes; 26 IL-1/NF-κB genes; 7 hallmark sets). Effect size is Cohen’s d on the unweighted mean of the two group variances: the difference in means divided by √((var(mutant) + var(wild type))/2), which with 43 against 628 cases differs from the sample-size-weighted pooled SD: for *STAG2* itself this convention gives −2.47 against −1.47. Hallmark set scores per case are the mean z of the set’s genes. The five-gene receptor score is the mean z of *IL1RAP*, *IL18R1*, *IL1R1*, *IRAK3* and *NLRP3*, assessed by leave-one-out. Whether the mutant shift is uniform across cases was tested by comparing the observed cumulative distribution of mutant percentiles with the distribution expected under a constant shift, by Kolmogorov–Smirnov test. Adjusted models (Figure 6H) are linear models of the gene’s z on *STAG2* mutation status, in three nested forms: unadjusted; adjusted for the 18 co-occurring mutations present in the cohort; and additionally adjusted for *CD34*, *MPO* and *LYZ* as maturation covariates (n = 671).

#### GOLDILOX single-cell analysis

Cells were kept at a minimum of 3,000 insertions, a transcription start site fraction of at least 0.25 and a fraction of insertions in peaks of at least 0.5, and the top 2% by depth within each sample was removed. Dimensionality reduction is latent semantic indexing on binarized 5-kb tiles restricted to the 60,000 most accessible tiles. With B the binarized cell-by-tile matrix and N its number of cells, each entry is weighted by its row share B(c, j)/Σ(j′) B(c, j′) times ln(1 + N/Σ(c′) B(c′, j)) and taken as ln(1 + 10⁴ × that value), that is term frequency–inverse document frequency weighting followed by log1p of 10⁴ times the weighted value. 31 randomized singular value components were taken (scikit-learn 1.9.0) and the embedding is their left singular vectors scaled by the singular values; the first component is dropped when its absolute correlation with log_10_ depth exceeds 0.5, otherwise the first 30 are kept. Sample-level offsets were removed with Harmony (harmonypy 0.0.10) on the sample covariate only; genotype was never regressed. Neighbor graphs use 20 neighbors in the Harmony embedding; clustering is Leiden at resolution 1.2 (scanpy 1.12.3 with igraph 1.0.0), and the two-dimensional embedding is UMAP on the same graph (umap-learn 0.5.12).

Cell identity comes from the matched scRNA-seq. Its object holds 97,427 cells, all called singlets by scDblFinder and none flagged as a quality outlier. HemaScribe 1.1.3 labels were assigned on the scRNA-seq (UMI counts log-normalized with scuttle 1.20.0) and transferred to the scATAC-seq by canonical-correlation anchors (FindTransferAnchors and TransferData in Seurat 5.4.0, R 4.5.2), giving a prediction score per label per chromatin cell. Scores were summed within compartment families (LSK: HSC, ST-HSC, MPP2, FcγR^−^ MPP3, FcγR^+^ MPP3, MPP4; GMP: mGMP, GP, cMoP; and MegE, baso/mast, mono/DC, pDC, neutrophil, lymphoid), and a cell takes the family with the largest summed score when that sum is at least 0.5, otherwise “uncertain”. The bulk GMP sort gate takes all three GMP subsets.

The wild-type chromatin reference is WT Dre 2, WT D+C 1 and WT D+C 2; the RNA reference is WT Dre 2 and WT D+C 2. WT Dre 1 lies on the knockout side in LSK and is excluded from every reference except where a panel states otherwise. Each reference mouse is compared with the other reference mice.

Four quantities are computed per mouse.

1. Knockout-axis position. Pseudobulk accessibility of mouse s at element e, within a compartment, is E(s, e) = log_2_(10⁶ × (x(s, e) + 0.5)/N_ins_(s)), with x(s, e) the mouse’s insertions at the element and N_ins_(s) its insertions in that compartment. The position is the Spearman correlation across elements between the mouse’s difference from the reference, E(s, e) minus the mean E over the other reference mice, and the bulk knockout change Δ(e), over module enhancers with a bulk value and above the 25th percentile of pseudobulk accessibility (n = 15,057 in LSK, 8,437 in GMP); intervals from 200 bootstrap resamples of enhancers.
2. Per-cell knockout score and its decomposition. Elements carry the bulk change standardized across elements and clipped at ±3, w(e); p(e) is the share of the reference wild-type cells’ insertions that fall at element e. For cell c with x(c, e) insertions at e and n(c) over the scored elements,

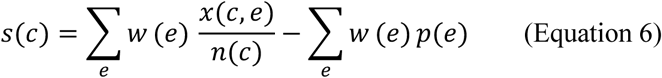

divided by the standard deviation of s over the reference wild-type cells of the same compartment, so the unit is a wild-type-cell standard deviation. The transcriptome score is the same construction on UMI counts over that cell type’s genotype-responsive genes (adjusted *P* < 0.1 or |log_2_ fold change| in the top decile, *Stag2* excluded). The total shift of a mouse is the mean score over its cells minus the mean over reference wild-type cells; the within-state part replaces each of its cells by a local contrast and averages, taking for each cell the mean score over its 30 nearest same-mouse neighbors minus the mean over its 30 nearest reference wild-type neighbors, and the mixture part is the total minus the within-state part, with N_30_(c) the cell’s 30 nearest same-mouse neighbors and N_30_^WT^(c) its 30 nearest reference wild-type neighbors, taken inside the same compartment, in the first 30 Harmony components for chromatin and the first 30 principal components for the transcriptome, and a mouse placed only where it has at least 60 cells in the compartment. Intervals from 500 bootstrap resamples of cells.
3. Class-level shift. Per cell, the log_2_ share of its enhancer insertions falling in a bulk-defined class relative to the reference wild-type share p of that class, with x(c) its insertions in the class and n(c) its enhancer insertions: q(c) = log_2_((x(c) + 0.5)/(n(c)p + 0.5)), then the same 30-neighbor contrast.
4. Footprint. Tn5 insertions around 10,290 CTCF motif occurrences inside CTCF ChIP peaks, lifted to mm39 and oriented by motif strand, counted in 10-bp bins over ±500 bp and expressed per million insertions of the compartment’s cells and per site. With ins(d) that count in the bin at offset d and B(d) the three adjacent bins centered on it, the profile is divided by the flank and smoothed, each bin’s count divided by the mean count beyond ±300 bp and then averaged over the three adjacent bins, per mouse and compartment; Figure S16E shows ±300 bp.

Three controls accompany these. Partial correlations of the knockout axis given wild-type accessibility and GC content, with a null from shuffling the bulk values within accessibility (10) × GC (5) bins over 200 permutations. A recombinase-arm comparison, in which the two wild-type arms are compared with one another and with the deficiency. And a one-to-one match of the three-layer gain elements to two-layer-only elements on bulk accessibility and H3K27ac change, with the paired difference and a 95% interval from 2,000 bootstrap resamples of pairs.

Whether a restored mouse’s residual shift comes from a minority of cells or from a uniform shift of all cells was tested by fitting, to its per-cell transcriptome scores, a maximum-likelihood mixture of the wild-type and deficient distributions and a uniformly shifted wild-type distribution, and comparing log-likelihoods, with intervals from 200 bootstrap resamples of cells. The test identifies a differing minority of cells and not its origin.

#### Enhancer classes along the myeloid axis

Fragments were read from the six ArchR 1.0.2 ^42^ arrow files of the *Mx1*-Cre scATAC-seq (AD001, AD002 and AD004 wild type; AD003, AD005 and AD006 knockout) and both ends of every fragment counted as insertions. Per cell, insertions were counted in each bulk-defined class — three-layer gain (209), three-layer loss (92), two-layer gain (800), two-layer loss (525), the H3K27ac class (390), the ATAC class (80) and CTCF-bound elements (2,271), taken as the module enhancers carrying each label, as in Figure 7G — and in a background set of 20,382 LSK-biased regions. Cells with at least 1,000 insertions were kept (75,696) and carried the population label transferred from the matched scRNA-seq reference; populations with fewer than 300 cells were dropped, leaving 19. Counts were summed within mouse and population and the class rate divided by the background rate, r(mouse, population) = class insertions / background insertions, and the estimate is the log_2_ ratio of the mean r over the three knockout mice to the mean r over the three wild-type mice.

Confidence intervals and the trend slope along HSC/MPP, LMPP, CMP, GMP, monocyte/macrophage and neutrophil come from 2,000 resamples of the three mice of each genotype with replacement; the slope is the ordinary least-squares coefficient on population rank. Complete separation means the three knockout values lie entirely above or entirely below the three wild-type values. For the depth-matched version, cells were binned by log_2_ insertions in steps of 0.5; bins with fewer than 50 cells of either genotype, or fewer than 200 background insertions in any mouse, were dropped; ratios were formed within bin and bins averaged with equal weight.

The CTCF footprint of Figures 2F and 7I comes from the same six arrow files and is a different measurement from the GOLDILOX one. Insertions were counted per base over ±250 bp of 10,289 CTCF motif occurrences inside CTCF ChIP peaks on chromosomes 1, 2, 11, 17 and 19, oriented by motif strand and pooled per mouse. The profile is flank-normalized, with ins(d) the count at offset d divided by the mean count beyond ±200 bp, and footprint depth is the mean insertion count within ±50 bp of the motif center, compared between the three mice of each genotype by the same two-sample interval. No Tn5 sequence-bias correction is applied. Both genotypes are measured at the same sites, so the bias is common to the two sides and cancels in the comparison, but the absolute depth of the footprint means nothing on its own.

Module accessibility across populations (Figures S10D–S10G) uses wild-type cells only. Insertions were counted per cell in each of the 50,313 module enhancers: for the *Mx1*-Cre scATAC-seq from the arrow files as above, on mm10; for the GOLDILOX scATAC-seq on the enhancers lifted to mm39. The *Mx1*-Cre set is the three wild-type mice in the 19 populations (35,145 cells); the GOLDILOX set is the three reference mice in the 20 HemaScribe subtypes with at least 100 reference cells (14,049 cells), non-hematopoietic cells excluded. The share of a module in a set of cells is the number of insertions in its enhancers divided by the number in all module enhancers, summed over the cells, reported as log2 relative to the same share over all wild-type cells of the dataset (the 35,145 cells, and the 15,040 cells of the three reference mice). Shares were formed per mouse and population and the three mice averaged. Agreement between mice is the Spearman correlation across populations; no test is attached. With all insertions of the cell as the denominator, the M5 order is retained (Spearman ρ with the share-based values, 0.97 across the 19 populations and 0.94 across the 20 subtypes; ranges 4.2-fold and 5.5-fold). For the map of Figure S10D, the log2 M5 share of each cell, with a count of zero (three cells) set to 0.5, was averaged over its 30 nearest neighbors from the same mouse in the iterative latent semantic indexing space of the ArchR project (25,000 variable 500-bp tiles, 30 dimensions), without the first dimension, whose absolute correlation with log10 fragment number exceeds 0.75; the two-dimensional embedding is the project’s UMAP (30 neighbors, minimum distance 0.5, cosine distance).

Specificity of the accessibility loss at M5 (Table S5) was examined on the 26,845 module enhancers that carry a bulk accessibility change in LSK (2,695 in M5), each given the knockout − wild-type log2 fold change of Figure 5E, averaged where it overlaps more than one element. A myeloid contrast was computed for each enhancer in wild-type single cells as log2((n + 5)/(E + 5)), where n is its insertions summed over GMP-like cells and E is the number expected from its insertions in LSK cells, scaled to the same total over the module enhancers: CMP and GMP against HSC/MPP and LMPP in the three wild-type mice of the *Mx1*-Cre cohort (2,535 and 2,816 cells), and the GP and mGMP subtypes against the cells of the LSK compartment in the three GOLDILOX reference mice (2,343 and 2,204 cells, 62 in both sets); Pearson r between the two contrasts, 0.72. Within each module the slope of the bulk change on the contrast was estimated four ways: by least squares on each cohort’s contrast, and on each cohort’s contrast with the other cohort’s as instrument, which removes the attenuation from count noise in the regressor. All 20 slopes of M0–M4 are negative (−0.026 to −0.154 per log2 unit), with 95% intervals below 0. M5 enhancers were then compared with enhancers of the other modules in the same cell of a grid formed by octiles of each contrast and tertiles of log2 wild-type LSK accessibility, using the 51 cells that hold at least five of each (2,596 M5 and 8,368 other enhancers); the matched difference is the mean over cells of the M5 mean minus the other mean, weighted by the M5 count, against −0.184 unmatched. Seven other grids give −0.075 to −0.096. Within matched cells the M5 enhancers remain higher on both contrasts (by 0.38 and 0.18 log2 units), so the matched difference is an upper bound on the part specific to M5. Carrying the M0–M4 slope to the position of M5 on the contrast gives 45–81% of the unmatched difference with the instrumented slopes and 21–68% with the least-squares slopes. Intervals are the 2.5th–97.5th percentiles over 2,000 resamples of 2-Mb genomic blocks. For the single-cell comparison in Limitations of the study, the M5 share of each mouse’s HSC/MPP and LMPP cells (706–2,006 cells per mouse) was computed as above over the same 26,845 enhancers, and knockout was compared with wild type, three mice against three, with a t interval on 4 degrees of freedom (over all 50,313 module enhancers: 0.00; −0.16 to +0.17). The bulk value on the same measure is the log2 knockout/wild-type ratio of the M5 share of summed LSK accessibility over those enhancers, with the knockout signal of each enhancer taken as its wild-type signal multiplied by its fold change.

#### General statistics

Two-group comparisons of element-level or gene-level distributions use two-sided Mann–Whitney U tests; multi-group comparisons use Kruskal–Wallis tests; associations between continuous variables are Spearman’s ρ unless a panel states Pearson r. Multiple testing is controlled by Benjamini–Hochberg within the family stated per panel, or by Bonferroni where the panel says so. Intervals are 95% and come from bootstrap resampling (resample count stated per panel), from Fisher’s z for correlations, or from a t interval where the unit is a library. n is the number of elements, genes, cells, bins, pairs, libraries, mice or patients as stated per panel. Where a parametric interval or test is used the assumption behind it is checked rather than assumed: dispersion–mean behavior is inspected on the DESeq2 1.50.2 and PyDESeq2 0.5.4 fits before the Wald tests are read, normality of the library-level architecture measures is checked by quantile plot before a t interval is taken on three versus three libraries, and every element-level comparison uses rank statistics so that no distributional assumption is made. Where a null distribution could be built directly it was preferred to a parametric one: the interaction thresholds, the three-layer enrichments, the matched-control contrasts, the program scan and the gene-set enrichments are all calibrated by permutation or by size-matched random sets. Culture and colony readouts were compared across replicate cultures by ordinary least squares on the 2 × 2 of genotype and IL-1β, percentages in percentage points and cell numbers on the log₂ scale; the interaction is the IL-1β effect in *Stag2*-deficient cultures minus that in wild type, with a t interval; a genotype effect across both arms is from the same model without the interaction term. Two arms were compared by the exact two-sided rank-sum test, whose smallest attainable *P* is 0.029 for four cultures against four and 0.057 for three against four. In the GOLDILOX cohort the mouse-level tests are exact and one-sided: the two deficient mice against the other six give *P* = 0.036 in LSK under the three-mouse wild-type reference, the smallest value the design allows (1/28), and *P* = 0.071 with all four wild-type mice in the reference and in GMP; deficient against restored is two mice against two, whose smallest attainable *P* is 1/6, so that contrast is reported as per-mouse values. Analyses downstream of the pipelines were run in Python 3.14.0 with NumPy 2.3.5, pandas 2.3.3, SciPy 1.17.1, scikit-learn 1.9.0, statsmodels 0.14.6 and Matplotlib 3.11.0, and in R 4.5.2; the versions of all other software are in the key resources table.

The statistical details of each analysis — the test, the exact n and what n counts, the center, the dispersion or interval and its derivation, and the significance threshold — are reported in the legend of the panel that shows it, and the equations behind each quantity are numbered in this section. Significance was taken at a two-sided 5% level, or at the Benjamini–Hochberg threshold stated per family where many hypotheses are tested together.

No statistical method was used to predetermine sample size. Animals were assigned to groups by genotype and were not randomized, and investigators were not blinded to genotype. Data were excluded only on the pre-stated quality criteria given above — per-cell depth, transcription start site fraction and fraction of insertions in peaks for the single-cell libraries, coverage and cytosine count for methylation, and the depth filter on elements — with two exceptions: the wild-type GOLDILOX animal noted in Experimental model and study participant details, whose effect is reported both ways, and two cultures that yielded more than tenfold fewer live cells than the rest of their arm (Liquid culture and stimulation).

## Declaration of generative AI and AI-assisted technologies in the manuscript preparation process

We disclose that language editing, proofreading, and coding were supported by AI-based tools; these were not used for conceptual development or primary manuscript writing. The authors take full responsibility for the contents of this manuscript.

## KEY RESOURCES TABLE

| **REAGENT or RESOURCE** | **SOURCE** | **IDENTIFIER** |
|---|---|---|
| **Antibodies** |  |  |
| Anti-H3K27ac (CUT&RUN) | Epicypher | Cat# 13-0059; RRID: RRID:AB_3712075 |
| Anti-CTCF (ChIP) † | Cell Signaling Technology | Cat#3418S; RRID: AB_2086791 |
| Anti-mouse CD3, APC/Cy7 † | BioLegend | Cat#100221; RRID: AB_2057374 |
| Anti-mouse CD4, APC/Cy7 † | BioLegend | Cat#100413; RRID: AB_312698 |
| Anti-mouse B220, APC/Cy7 † | BioLegend | Cat#103223; RRID: AB_313006 |
| Anti-mouse CD19, APC/Cy7 † | BioLegend | Cat#115529; RRID: AB_830706 |
| Anti-mouse Gr-1, APC/Cy7 † | BioLegend | Cat#108423; RRID: AB_2137486 |
| Anti-mouse CD11b, APC/Cy7 † | BioLegend | Cat#101225; RRID: AB_830641 |
| Anti-mouse Ter-119, APC/Cy7 † | BioLegend | Cat#116223; RRID: AB_2137788 |
| Anti-mouse Sca-1 (D7), PE/Cy7 † | BioLegend | Cat#108113; RRID: AB_493597 |
| Anti-mouse c-Kit/CD117 (2B8), APC † | BioLegend | Cat#105811; RRID: AB_313220 |
| Anti-mouse CD34 (RAM34), PE † | BD Biosciences | Cat#551387; RRID: AB_394176 |
| Anti-mouse CD16/32 (2.4G2), eFluor 450 † | eBioscience | Cat#48-0161-82; RRID: AB_1272191 |
| Anti-mouse CD150 (9D1), PE † | eBioscience | Cat#12-1502-82; RRID: AB_1548765 |
| Anti-mouse CD48 (HM48-1), PerCP/Cy5.5 † | BioLegend | Cat#103421; RRID: AB_1575045 |
| **Chemicals, peptides and recombinant proteins** |  |  |
| Polyinosinic:polycytidylic acid (poly(I:C)) † | Amersham/GE Healthcare | Cat#27-4732-01 |
| Recombinant murine IL-1β | PeproTech | Cat# 211-11B |
| Recombinant murine TNF alpha | PeproTech | Cat# 315-01A |
| pAG-MNase | Epicypher | Cat# 15-1016 |
| Tn5 transposase (Tagment DNA Enzyme) † | Illumina | Cat#15027865 |
| **Critical commercial assays** |  |  |
| CUTANA ChIC/CUT&RUN Kit | Epicypher | Cat# 14-1048 |
| CUT&RUN library preparation | Epicypher | Cat# 14-1002 |
| WGBS library preparation | Swift | Cat#30024 |
| In situ Hi-C (Arima digestion, ^GATC and G^ANTC) | Arima Genomics | Cat#A510008 |
| Chromium Single Cell 3′ Gene Expression v4 (GEM-X) | 10x Genomics | Cat#PN-1000686 |
| Chromium Single Cell ATAC v2 | 10x Genomics | Cat#PN-1000406 |
| **Deposited data** |  |  |
| H3K27ac CUT&RUN, CTCF ChIP-seq, WGBS and in situ Hi-C (LSK and GMP, wild type and knockout) | This study | GEO: pending |
| ATAC-seq, LSK and GMP, wild type and knockout (the ten libraries re-processed here) |  | GEO: GSE138003 (SuperSeries GSE135031) |
| RNA-seq, LSK and GMP, wild type and knockout (the fourteen libraries re-processed here) |  | GEO: GSE138006 (SuperSeries GSE135031) |
| Stimulation RNA-seq, cultured LSK | This study | GEO: pending |
| GOLDILOX scRNA-seq and scATAC-seq, eight mice | This study | GEO: pending |
| BeatAML RNA-seq and mutation calls | cBioPortal | aml_ohsu_2022 |
| TCGA LAML | TCGA; cBioPortal | laml_tcga_pan_can_atlas_2018 |
| FANTOM5 mouse enhancer atlas |  | F5.mm10.enhancers.bed |
| **Experimental models: organisms/strains** |  |  |
| Mouse: *Stag2*<sup>fl</sup> (*Stag2*<sup>flox</sup>) | The Jackson Laboratory | JAX#030902; RRID: IMSR_JAX:030902 |
| Mouse: *Mx1*-Cre | The Jackson Laboratory | JAX#003556; RRID: IMSR_JAX:003556 |
| Mouse: C57BL/6J | The Jackson Laboratory | JAX#000664; RRID: IMSR_JAX:000664 |
| Mouse: GOLDILOX *Stag2* Dre/Cre allele | This study | N/A |
| **Software and algorithms** |  |  |
| Nextflow |  | 23.10.0; 24.04.4; 24.10.3; 25.04.8 |
| nf-core framework |  | N/A |
| nf-core/atacseq | nf-core | 2.1.2; Zenodo: 10.5281/zenodo.2634132 |
| nf-core/chipseq | nf-core | 2.0.0; Zenodo: 10.5281/zenodo.3240506 |
| nf-core/cutandrun | nf-core | 3.2.2; Zenodo: 10.5281/zenodo.5653535 |
| nf-core/methylseq | nf-core | 3.0.0; Zenodo: 10.5281/zenodo.1343417 |
| nf-core/hic | nf-core | 2.1.0; Zenodo: 10.5281/zenodo.2669512 |
| nf-core/rnaseq | nf-core | 3.17.0 (bulk), 3.21.0 (stimulation); Zenodo: 10.5281/zenodo.1400710 |
| Trim Galore / Cutadapt | Krueger | 0.6.7/3.4 (ATAC, ChIP); 0.6.6/2.10 (CUT&RUN); 0.6.10/4.9 (WGBS, RNA) |
| Bowtie2 |  | 2.4.4 |
| STAR, Salmon |  | 2.6.1d; 1.10.3 |
| tximeta / tximport |  | 1.20.1 / 1.30.0 |
| Bismark |  | 0.24.2 |
| HiC-Pro, iced (within nf-core/hic) |  | HiC-Pro scripts bundled in nf-core/hic 2.1.0; iced 0.5.10 |
| MACS2 |  | 2.2.7.1 |
| SEACR |  | 1.3 |
| featureCounts (Subread) |  | 2.0.1 (ATAC, CTCF); 2.0.2 (H3K27ac) |
| Picard | Broad Institute | 3.0.0 (ATAC); 2.27.4 (ChIP); 3.1.0 (CUT&RUN); 3.1.1 (RNA) |
| samtools, BAMTools |  | 1.15.1–1.21; 2.5.2 |
| pyDESeq2 |  | 0.5.4 |
| HOMER |  | v5.1 with genome package mm10 v7.0 and mouse v7.0 (analysis); 4.11 (within the pipelines) |
| bedtools |  | 2.31.1 (analysis); 2.30.0–2.31.1 (within the pipelines) |
| BEDOPS (peak atlases) |  | 2.4.41 |
| FastQC | Andrews | 0.11.9 (ATAC, ChIP, Hi-C); 0.12.1 (CUT&RUN, WGBS, RNA) |
| UCSC bedClip, bedGraphToBigWig, liftOver |  | 377; 377/445/469; liftOver with chain mm10ToMm39.over.chain.gz |
| ataqv, Preseq, phantompeakqualtools, RSeQC, Qualimap, dupRadar, StringTie, RSEM, fq (pipeline QC and preparation) | Bundled in the nf-core pipelines | 1.3.1; 3.1.1; 1.2.2; 5.0.2; 2.3; 1.32.0; 2.2.3; 1.3.1; 0.12.0 |
| pairix, HiCExplorer (within nf-core/hic) |  | 0.3.7; 3.7.2 |
| cooler, cooltools (analysis) |  | 0.10.4, 0.7.1 |
| cooler, cooltools (within nf-core/hic) |  | 0.8.11, 0.5.1 |
| deepTools |  | 3.5.1 |
| scanpy, anndata, harmonypy, igraph (Leiden), umap-learn |  | 1.12.3, 0.12.17, 0.0.10, 1.0.0, 0.5.12 |
| Cell Ranger (scRNA-seq) | 10x Genomics | 9.0.1; reference refdata-gex-GRCm39-2024-A |
| Cell Ranger ATAC (scATAC-seq) | 10x Genomics | 2.2.0; reference refdata-cellranger-arc-GRCm39-2024-A |
| Seurat (FindTransferAnchors, TransferData) |  | 5.4.0 (R 4.5.2) |
| ArchR (*Mx1*-Cre scATAC arrow files) |  | 1.0.2 |
| MSigDB hallmark, Reactome and GO biological process gene sets (Enrichr libraries) |  | MSigDB_Hallmark_2020; Reactome_2022; GO_Biological_Process_2025 |
| ENCODE mm10 blacklist v2 |  | mm10-blacklist.v2.bed |
| mm10 RefSeq annotation (transcription start sites) |  | UCSC mm10 refGene table (refGene.txt.gz, file dated 2026-05-25) |
| Activity-by-contact enhancer-gene model |  | N/A |
| HemaScribe | R package, https://github.com/RabadanLab/HemaScribe | 1.1.3 |
| DESeq2 (element contrasts within cell type), scuttle, SingleCellExperiment |  | 1.50.2; 1.20.0; 1.32.0 (R 4.5.2) |
| gseapy |  | 1.3.0 |
| bioframe, pyBigWig, h5py |  | 0.8.0, 0.3.25, 3.16.0 |
| Python; numpy, pandas, scipy, scikit-learn, statsmodels, matplotlib | N/A (open source) | 3.14.0; 2.3.5, 2.3.3, 1.17.1, 1.9.0, 0.14.6, 3.11.0 |
| COHERE (this study; Python package cohere-epi 0.1.0) | This study | pending |
| Analysis code | This study | pending |

† Carried over from previous work (same laboratory, same mouse alleles and, for CTCF, the same assay).

