## Supplemental Data for "STAG2-cohesin maintains enhancer coherence"

### Supplemental item titles and legends

Figures S1–S16 and their titles and legends are in the supplemental PDF. The seven supplemental tables are Excel workbooks; their titles and legends follow.

#### Table S1. The Integrated Element Set and Every Knockout Response, Related to Figure 1

All 106,059 windows of the ATAC consensus peak set, 501 bp each. This is a different row set from the 91,518-element layer matrix of Figure S1A, which is built on promoter windows and on H3K27ac enhancers. Each window carries its annotation (HOMER peak type, nearest gene, the population with the highest single-cell accessibility, whether a reproducible wild-type LSK CTCF peak overlaps) and the knockout response in every layer in which it was measured: accessibility and H3K27ac in LSK and in GMP with their adjusted *P* values, the change in CpG methylated fraction, the compartment eigenvector before and after, local contact within ±200 kb before and after, and the RNA change of the nearest gene. HOMER calls 13,965 windows promoter, 5,730 exonic, 42,413 intronic and 35,059 distal, and leaves 8,892 unannotated. Accessibility and CTCF status are present for all 106,059; H3K27ac for 44,691; CpG methylation for 32,955; the compartment eigenvector for 44,539 and local contact for 44,656; a single-cell lineage label for 97,167; a nearest-gene RNA change for 77,658. This is the table the element-level analyses start from.

#### Table S2. 3D Genome Architecture, Measurement by Measurement, Related to Figure 2

Four sheets: every architecture measurement with its basis, percentage change, 95% interval and *P* value; compartment strength per chromosome by cell type and element set, with the sign-test *P*; insulation per Hi-C library over all bins and over bins with and without a strong CTCF peak; and compartment strength before and after matching Hi-C sequencing depth between genotypes.

#### Table S3. COHERE: the Shared Response Factor at Every Element, Related to Figure 3

Posterior mean and standard error of the shared response factor for each of 65,599 elements, fitted separately in LSK and in GMP by maximum likelihood, with the number of layers measured, the module, and the flag for the 209 three-layer coordinated-gain elements.

#### Table S4. The Two Cell-State-Dependent Enhancer Classes, Related to Figure 4

Five sheets. The 619 regions at H3K27ac interaction FDR < 0.1, with in_class marking the 430 of the H3K27ac class; the 122 ATAC-class elements with their response in every other layer; the HOMER known-motif enrichment of each class against strictly matched controls; the agreement between enhancer pairs by distance bin, cell type and layer, for pairs inside a domain, pairs crossing a boundary and the replicate-noise null; and the counts and $\log_2$ observed/expected of the four corners of the decile grid.

#### Table S5. Wild-Type Enhancer Modules and the Program Scan, Related to Figure 5

Nine sheets: the 50,313 clustered enhancers with their module and the six wild-type features the clustering used, plus the knockout LSK values of the same features; where the two interaction classes fall among the modules; the unbiased scan of 2,764 programs × 6 modules, each program scored for the share of its genes’ ABC links that come from the module against gene sets matched on linked-enhancer count; the IL-1-induced genes’ link share in each module; and five sheets on whether the accessibility loss at M5 in bulk LSK is specific to the module: for each of 26,845 enhancers, the bulk change and the myeloid contrast in wild-type single cells of the two scATAC-seq cohorts; M5 against matched enhancers of the other modules; the trend within each module; that trend carried to M5; and the M5 share of LSK cells in each mouse of the scATAC-seq of Figure S7.

#### Table S6. IL-1 and TNF in Mouse LSK, and *STAG2*-Mutant Human AML, Related to Figure 6

Four sheets: all 11,873 expressed genes of the within-animal 2 × 2 × 3 stimulation experiment — wild-type and knockout induction in each arm, the blunting in each arm, the IL-1-specific term, the resting levels, and the induction of each of the four mice separately; the median blunting with its 95% bootstrap interval and Wilcoxon *P* by response class and arm; and the *STAG2*-mutation coefficient on each gene’s expression z, with its standard error and *P*, in BeatAML (7,631 genes) and in TCGA LAML (7,703).

**Table S7. GOLDILOX Restoration, Mouse by Mouse, Related to Figure 7**

Six sheets: each mouse’s position on the bulk-knockout axis within each matched cell state, with its 95% interval and cell count, computed both against the three-mouse wild-type reference used in the figures and against all four wild-type mice; enhancer-class accessibility within matched cell states, against the pooled and the same-arm wild-type reference; the agreement with the bulk knockout per mouse, compartment and layer; the split of the shift into the part within cell states and the part from a change in cell composition; the fraction of the knockout effect retained after restoration; and the fraction of each mouse’s insertions that fall in module enhancers.

All seven workbooks are built from the cached tables the figure scripts read; nothing is recomputed in the build.

### Supplemental Figures

#### Figure S1. The Data, Their Reproducibility, and the Wild-Type Atlas, Related to Figure 1

(A) Number of elements with a measured change (knockout minus wild type, LSK) in each layer, by class. The 91,518 elements comprise 25,919 promoters and 65,599 enhancers. Shading, percentage of the class. ATAC: 25,165 promoters, 64,950 enhancers. H3K27ac: 23,752 and 63,337. CTCF: 24,398 and 37,334. CpG methylation: 25,816 and 61,326. All four layers are measured at 22,635 promoters (87.3%) and 35,357 enhancers (53.9%), 57,992 elements in total (63.4%). Every layer except CTCF is measured at 659 promoters and 23,454 enhancers. CTCF covers only 37,334 enhancers (56.9%). 142 promoter windows carry two or more transcription start sites; each is counted once, not once per gene.

(B) CTCF ChIP-seq signal ±2 kb around the 2,500 transcription start sites (TSS) and 2,500 enhancers of Figures 1B and 1C, wild-type LSK beside GMP. One row per site. Rows are sorted by central LSK ATAC signal, as in Figure 1. The stored tracks are depth-normalized: each library has the same genome-wide total signal. Each track was then divided by a peak-based size factor (LSK 0.535, GMP 1.870), the median-of-ratios factor at the 2,190 reproducible LSK summits of Figure 2C (median GMP/LSK ratio of the signal within ±200 bp, 3.50). The ratio depends on the summit set, 4.19 at summits reproduced in GMP (4,767 used) and 3.66 at summits reproduced in both wild types (2,104), so comparisons between LSK and GMP hold to within about 20%. Bins without reads are counted as zero. Each element set has one color scale, set at the 2nd–98th percentile of both cell types: 0–0.83 (TSS) and 0–0.47 (enhancers). Top, mean profile: red, LSK; navy, GMP; bold, the cell type of the heatmap below. Scaled mean at the TSS center: 0.281 (LSK) and 0.287 (GMP). Flanks (outer 400 bp): 0.090 and 0.040. At enhancers the center does not rise above the flank in either cell type (LSK 0.086 against 0.092; GMP 0.034 against 0.032). The even LSK enhancer heatmap is background. The LSK wild-type CTCF library has the fewest peaks (median 15,069 per replicate, against 21,340–39,213 in the other three conditions) and the lowest reproducibility (C), so magnitudes are not read from it.

(C) Reproducibility of each condition, one plot per assay. Point, median Spearman correlation between replicates. Dashed line, range over replicate pairs; a point without a line is a condition with two replicates (one pair). Red, LSK; navy, GMP; open, wild type; filled, knockout. CTCF: LSK wild type 0.24 (0.18–0.44), LSK knockout 0.61 (0.46–0.74), GMP wild type 0.62 (0.54–0.66), GMP knockout 0.81 (0.68–0.83). ATAC-seq: 0.83–0.95. H3K27ac: 0.80–0.96. Values from the reproducibility table of the original analysis; recomputing from the read-count matrices gives 0.08–0.38 for CTCF LSK wild type depending on the window filter, the lowest condition in every case.

(D and E) Wild-type CpG methylation (fraction) against accessibility in LSK, at enhancers (D) and promoters (E). Accessibility is $\ln(1 + \text{mean ATAC signal})$ over the element. Hexagons, log density. Spearman $\rho = -0.75$ ($n = 60{,}816$ enhancers) and $-0.81$ ($n = 25{,}132$ promoters).

(F) Median wild-type CpG methylation of enhancers binned into deciles of wild-type accessibility (x) and H3K27ac (y), within each cell type. LSK, $n = 50{,}067$; GMP, $n = 50{,}263$; both drawn from the 50,313 module-assigned enhancers (Figure 5). Both panels share one color scale. In LSK, within the top H3K27ac decile, median methylation falls from 0.87 to 0.31 across accessibility deciles. Within the top accessibility decile, it ranges from 0.18 to 0.31 across H3K27ac deciles.

(G) Spearman correlation between the four wild-type layers at the 50,313 module-assigned enhancers. LSK is below the diagonal and GMP above. Elements are pairwise complete: $n$ = 38,206–50,312 (LSK) and 41,542–50,312 (GMP). ATAC × H3K27ac: +0.39 (LSK) and +0.54 (GMP). ATAC × CpG methylation: −0.77 and −0.58. H3K27ac × CpG methylation: −0.32 and −0.37. CTCF with any other layer: $|\rho| \leq 0.03$ (LSK) and $\leq 0.12$, except +0.16 with ATAC (GMP).

(H) Mean CpG methylation (fraction) by element class, from WGBS. Point, knockout minus wild type (red, LSK; navy, GMP). Right, the wild-type mean. Features per class: promoters 25,998–26,013; gene bodies 25,780–25,788; enhancers 72,889–72,966; CTCF sites 4,406–4,427. Knockout minus wild type: LSK −0.011 to −0.022; GMP −0.004 to −0.006.

(I) Cumulative share of total wild-type LSK H3K27ac held by enhancers, ranked from most to least acetylated ($n = 65{,}552$). Each curve is ranked by its own measure. Solid, signal integrated over the element (mean signal × width). Dashed, signal per base pair. The top 5% of enhancers hold 53.2% of the integrated signal, and half of it lies in the top 4.3%. They hold only 17.1% of the per-base-pair signal. The difference reflects element width (median 484 bp, maximum 64,611 bp).

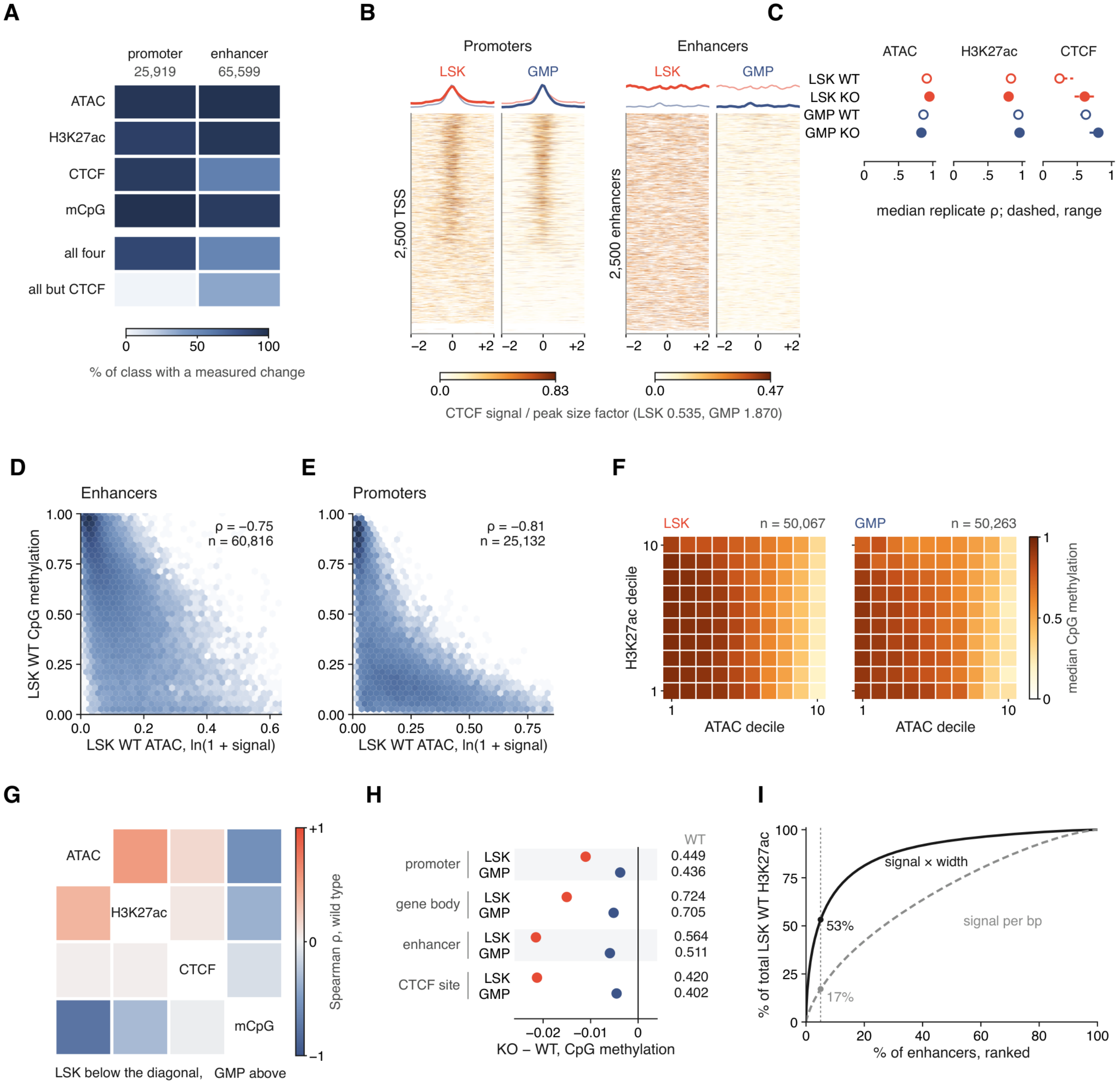



**Figure S2. *Stag2* Excision at the Floxed Exon, and Cohesin Paralog Dosage, Related to Figure 2**

The conditional allele removes one exon, so gene-level quantification still counts the exons it keeps. Measured over the whole gene, the knockout retains 40.2% of *Stag2* in LSK and 65.4% in GMP, which would make GMP the weaker knockout. These panels read the floxed exon itself.

(A) RNA coverage of each of the 22 *Stag2* exons in LSK, one line per library (four wild type, dashed; three knockout, solid), as coverage per base divided by that library’s mean over the other 21 exons. Shaded, the floxed exon, the eighth (mm10 chrX:42,223,246–42,223,450). Mean over libraries: wild type 1.29, knockout 0.020; every other exon lies between 0.88 and 1.44 in both genotypes. Per-exon resolution is available in LSK only — *Stag2* baseMean is 3,351 in LSK against 369 in GMP — and the other panels cover GMP.

(B) The same locus at 25-bp resolution, chrX:42,221,800–42,224,600, in three assays. RNA, the mean of each group’s libraries, normalized as in (A); WGBS, one point per CpG, summed coverage over the group’s libraries with each library scaled by its mean chrX coverage; ATAC, the pooled track of each condition scaled by its mean chrX coverage. Red, LSK; navy, GMP; dashed and open, wild type; solid and filled, knockout. Shaded, the floxed exon. Coverage is absent from both knockouts over an 800-bp window, chrX:42,222,800–42,223,600, and unchanged in the flanking 200-bp bins ($\log_2$ knockout/wild type 0.0). Pooled WGBS coverage in the window falls by 93% (67.8 to 4.5 in chrX-normalized units); the pooled ATAC tracks of both knockouts are at zero there against 0.49 (LSK) and 0.36 (GMP) in wild type.

(C) WGBS coverage of the deleted window, library by library, as CpG-equivalents: reads over the 10 CpGs in the window divided by the library’s mean coverage per CpG in the flanks. Wild type 6.3–10.2 (seven libraries), knockout 0.0–1.2 (eight). Red, LSK; navy, GMP; open, wild type; filled, knockout. The two sets do not overlap.

(D) Floxed-exon RNA per library, as a percentage of the wild-type mean, computed as in (A). Knockout: LSK 0.9, 1.3 and 2.7; GMP 0.9, 0.0, 0.0 and 6.6. Wild type: LSK 98.0–118.0; GMP 75.1–121.2. Bar, the pooled value over each group’s libraries: LSK 1.5%, GMP 2.6%. Markers as in (C); values below 0.35% are drawn at the axis limit.

(E) Residual *Stag2* in the knockout measured two ways. Squares, the whole gene (counts per million, knockout mean over wild-type mean): LSK 40.2%, GMP 65.4%. Circles, the floxed exon as in (D): LSK 1.5%, GMP 2.6%. GMP_KO_rep4 carries 80.8 CPM of whole-gene *Stag2*, close to wild type, and 6.6% of the floxed exon.

(F) The cohesin module in the RNA, as the DESeq2 $\log_2$ knockout/wild type of the whole gene with its 95% interval (estimate ± 1.96 × standard error); red, LSK; navy, GMP; filled, the interval excludes 0. *Stag2*: LSK −1.309 [−1.593, −1.026], adjusted $P = 5 \times 10^{-16}$; GMP −0.499 [−1.126, +0.129], adjusted $P = 0.43$ — the whole-gene estimate does not reach significance in GMP, which is the artefact of (E). *Stag1* rises in both: LSK +0.441 [+0.152, +0.730]; GMP +0.597 [+0.038, +1.157]. Of the remaining seven genes only *Pds5b* in LSK has an interval excluding 0 (+0.449 [+0.051, +0.847]).

(G) *Stag1* over *Stag2* within the same library (counts per million). Medians: LSK 0.62 (wild type) and 2.05 (knockout); GMP 0.52 and 1.26. Markers as in (C).

(H) The difference between the two cell types in the residual against the difference in the quantities the residual would have to explain. Residual *Stag2* at the floxed exon, GMP over LSK, 1.7×; the change-coupling of accessibility with H3K27ac at enhancers (Figures 3A and 3B), LSK over GMP, 11.5× ($\rho$ +0.264 against +0.023); the COHERE loading product $\lambda(\text{ATAC}) \times \lambda(\text{H3K27ac})$ (Figure 3H), 33.1× (0.265 against 0.008). Log scale.

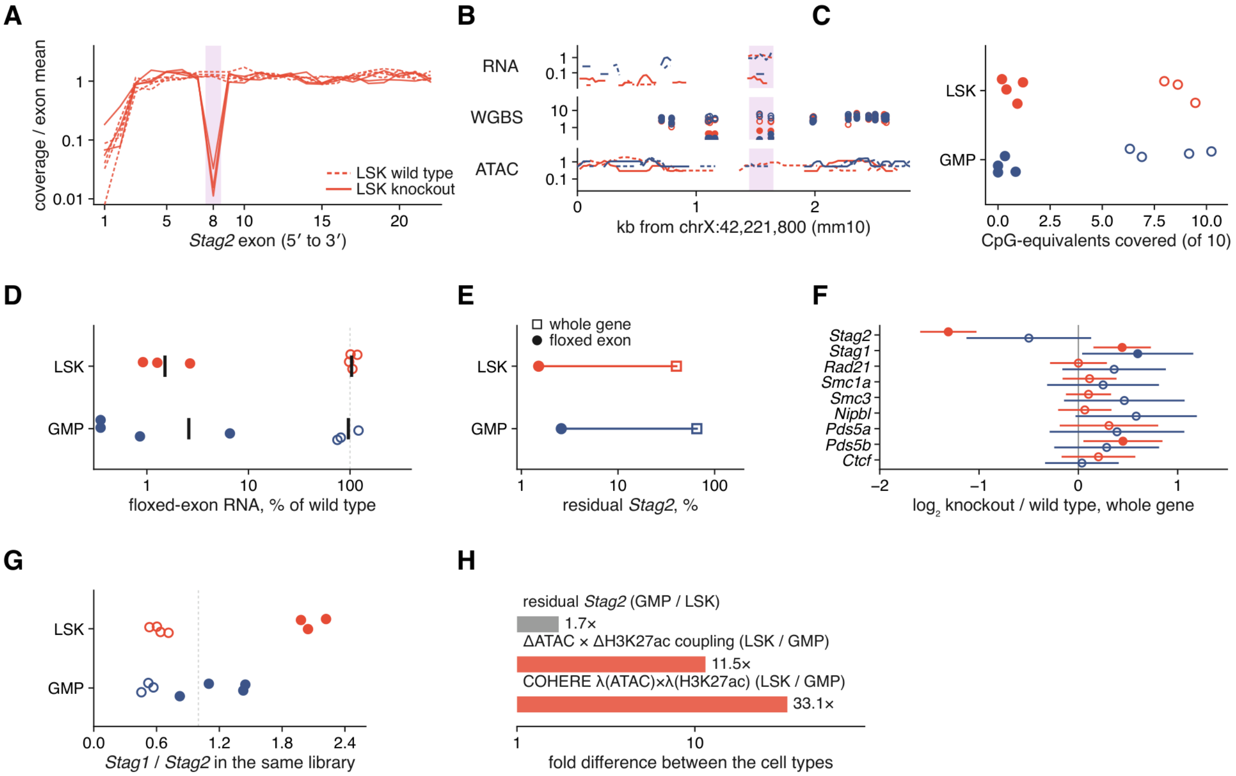


**Figure S3. The Architecture Measurements in Full, and CTCF ChIP Enrichment by Library, Related to Figure 2**

(A) Compartment saddles for the four conditions: $\log_2$ observed/expected cis contact between 160-kb bins grouped into 50 quantiles (2nd–98th percentile, plus the two outer bins) of the compartment eigenvector (E1) of one wild-type LSK replicate, in the same order in all four maps; the mean of the three replicate libraries’ saddles per condition. E1 was computed without a phasing track, so the two homotypic corners are labeled by E1 rank (low, high), not as A and B. Saddle strength, (high–high + low–low)/(2 × high–low) over the 10 outermost of the 52 bins at each end: LSK 19.1 (wild type) and 22.1 (knockout); GMP 13.6 and 16.4.

(B) Knockout minus wild type of the $\log_2$ saddles in (A). In the two 10 × 10 heterotypic corners the change is −0.199 (LSK; −12.9%) and −0.249 (GMP; −15.9%); in the homotypic corners it is +0.018 to +0.042.

(C) Compartment strength per autosome, percentage change from wild type (160-kb bins in 50 quantiles of the wild-type E1 of each cell type, 10 of the 48 inner bins at each corner), at raw depth and with the deeper library downsampled to the depth of the other (depth-matched). Right, chromosomes with the knockout higher: LSK 18/18 (two-sided sign test, $P = 7.6 \times 10^{-6}$) and 17/18 depth-matched (chr14, −7.9%; $P = 1.4 \times 10^{-4}$); GMP 19/19 at both depths ($P = 3.8 \times 10^{-6}$). ×, chr13, absent from the LSK per-chromosome table.

(D) The same change by five estimators: the replicate-averaged genome-wide saddles of (A); the pooled libraries, genome-wide, at raw depth and depth-matched; and the per-chromosome mean of (C) at raw depth and depth-matched. All ten values are positive, but the magnitude depends on the estimator: LSK +4.2% to +24.2%, GMP +18.8% to +28.2% (+4.2% to +28.2% overall). It is therefore a range over estimators, not a confidence interval. Points, each estimator (red, LSK; navy, GMP): replicate-averaged +15.4% and +20.7%; pooled, raw depth +4.2% and +28.2%; pooled, depth-matched +24.2% and +25.5%; per chromosome, raw depth +17.2% and +18.8%; per chromosome, depth-matched +14.2% and +20.8%. Dashed lines, the range over the five.

(E) LSK compartment eigenvector, wild type against knockout, 15,561 bins of 160 kb: Spearman $\rho = 0.9989$; the sign agrees in 99.0% of bins. Hexagon color, $\log_{10}$ count; dashed line, identity.

(F) Kernel densities of the insulation score per 20-kb bin (left) and of $\log_{10}$ boundary strength of the called boundaries (right); dashed line, wild type; filled, knockout; red, LSK; navy, GMP. Insulation, per-bin Spearman $\rho$ between wild type and knockout: 0.977 (LSK, n = 117,840 bins) and 0.984 (GMP, n = 118,021); interquartile range 0.549 and 0.582 (LSK), 0.543 and 0.569 (GMP). Boundaries: 17,470 and 17,807 called in LSK wild type and knockout, 17,224 and 17,040 in GMP; $\Delta$ median $\log_{10}$ strength +0.04 (LSK) and −0.01 (GMP).

(G) Change in insulation (knockout − wild type) at LSK 20-kb bins carrying CTCF (n = 29,224) and at all other bins (n = 95,948); violins are clipped to ±0.3 for display; bar, median (+0.0035 and +0.0060). The difference in medians, −0.0025, is 3% of the standard deviation of the change over all bins (0.091); two-sided Mann–Whitney U test, $P = 2.7 \times 10^{-9}$.

(H) Aggregate peak analysis (APA) score of each Hi-C library: the central 7 × 7 pixels over the mean of the four 6 × 6 corners of the observed/expected pileup (10-kb bins, ±200 kb) at the CTCF anchor pairs on chromosomes 1, 2, 11, 17 and 19 (8,151 pairs in LSK, 8,755 in GMP, of the 25,000 per cell type). This ratio differs from the uncorrected central mean printed in Figure 2D. Point, mean of the n = 3 libraries per condition; dashed line, range over the three. Red, LSK; navy, GMP; open, wild type; filled, knockout. Means: 1.120 (LSK wild type), 1.139 (LSK knockout), 1.136 (GMP wild type), 1.154 (GMP knockout). Knockout − wild type of the means: +0.019 (LSK) and +0.018 (GMP).

(I) The smallest change in APA score detectable at 80% power and two-sided $\alpha = 0.05$, $(1.96 + 0.84) \times SD \times \sqrt{(2/n)}$ as a percentage of the mean score, with the SD of the 12 library scores in (H) (0.0165; mean 1.137). At n = 3 per group, 3.3%. Dashed line, a complete loss of loop enrichment (APA score to 1.0), 12.1%; solid line and band, the measured genotype effect with cell type blocked (ordinary least squares over the 12 libraries), +1.6% (95% CI +0.3% to +3.0%, $P = 0.021$). A 3.3% change is 27% of a complete loss.

(J) CTCF ChIP enrichment of each library: color, median MACS2 fold enrichment at the reproducible summits that the library calls. Reproducible summits are replicate summits merged within 200 bp and called in ≥ 2 wild-type and ≥ 2 knockout replicates of the cell type: 2,190 in LSK and 15,436 in GMP. n = 3 wild-type and 4 knockout libraries per cell type; grey, no library. Library medians span 6.1–12.2 (LSK wild type), 10.9–29.1 (LSK knockout), 6.6–11.3 (GMP wild type) and 10.2–25.9 (GMP knockout), up to 2.7-fold within one genotype. LSK wild-type replicate 1 calls 23% of the LSK summits and GMP wild-type replicate 2 calls 48% of the GMP summits. The other 12 libraries call 82–99%. The pooled, depth-scaled knockout track is 3.87-fold the wild-type track within ±200 bp of the 2,190 LSK summits and 1.61-fold at 7–10 kb from them; at the GMP summits the ratio is 2.20. Because enrichment differs this much between libraries of one genotype, CTCF ChIP signal is not compared between genotypes in Figure 2C.

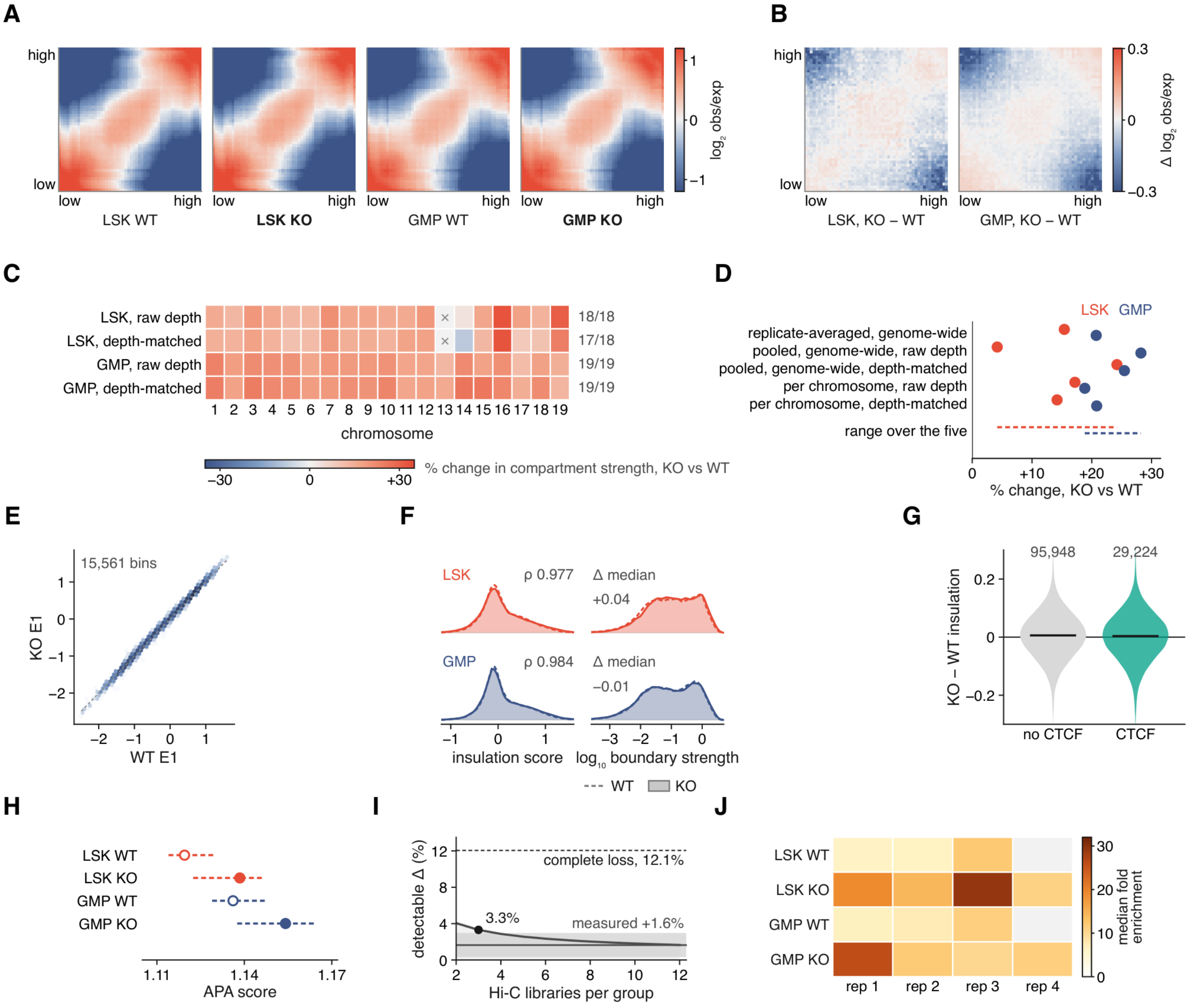



**Figure S4. The CTCF Footprint, the LSK–GMP Contrast, the Methylation Drop and Propagation under Stricter Tests, Related to Figures 2, 3, and 4**

This page repeats four comparisons from the main figures under stricter tests: the CTCF footprint of Figure 2F (A), the LSK–GMP contrast of Figures 3A and 3B (B and C), the methylation drop at the three-layer sets of Figure 3C (D), and propagation to linked genes of Figures 4G and 4H (E and F).

(A) Knockout − wild type as a percentage of wild type, three wild-type against three knockout mice, with the two-sample t interval on four degrees of freedom used in Figure 2F: the raw central count, −3.2% [−38.8, +32.5]; the central count per million insertions of that mouse, −1.5% [−10.1, +7.2]; the central count over the same mouse's flank, +1.9% [−4.3, +8.2]; the central ±10 bp over the 80–150 bp shoulder, 0.0% [−1.2, +1.2]. Grey band, the ±3% reference band of Figure 2F. Across the twelve combinations of central window (±10 to ±40 bp) and shoulder window (60–120, 80–150, 100–200 bp), the estimate runs from −0.4% to +1.6% and no half-width exceeds 3.1%. The center carries 4.7-fold more insertions than the shoulder, so this measurement reads Tn5 accessibility at CTCF motifs rather than protection of the motif itself. The raw central count follows the total insertions of each mouse (r = 0.97 over the six mice, which differ 1.47-fold), so most of its spread between mice is library size; the coefficient of variation of the three wild-type mice on the four statistics is 20.6%, 2.9%, 2.9% and 0.65%.

(B) Spearman ρ between the accessibility and acetylation changes over the 29,003 enhancers measured in both assays, with LSK ATAC brought toward GMP's conditions. ATAC has 10.8 million reads in peaks per library on average in LSK against

2.9 million in GMP, three against three libraries against two against two; H3K27ac is matched, 17.7 million against 23.3 million, three against three in both cell types. Rebuilt from the raw counts the published value is +0.253 (cached +0.264). Two against two libraries, +0.234 [+0.187, +0.272] over the nine library subsets; three against three thinned by binomial subsampling to the mean GMP depth, +0.209; two against two and thinned, +0.186 [+0.152, +0.211]. GMP on its own libraries, +0.023. The lowest of the nine subsets still exceeds GMP sixfold.

(C) A correlation between two layers' responses is invariant to the size of the response, so a partial deletion can reduce the observed value only through measurement error. The response would have to fall to 22–24% of the LSK response to produce +0.023 that way (shaded); the measured GMP response is 80% of LSK in accessibility and 59% in acetylation. Corrected for measurement error by the split-half reliabilities, LSK is +0.678 with a lower bound of +0.543, and GMP is +0.104 [+0.047, +0.191].

(D) Knockout − wild type methylation at the three-layer gain set, the two-layer gain set and background enhancers, with selection and measurement on separate bisulfite replicates (circles, mean over splits; bars, 2.5th to 97.5th percentile of 2,000 element bootstraps within each split), against the published in-sample value (open diamonds). LSK: three-layer −11.5 percentage points [−11.9, −11.0] against −17.4 in sample; two-layer −7.2 [−7.4, −7.0]; background −2.3 [−2.3, −2.3]. GMP: −5.6 [−6.3, −5.0] against −15.3; −2.8 [−3.0, −2.6]; −0.8 [−0.8, −0.7]. The accessibility and acetylation deciles stay at full power, because neither is circular for a methylation readout; the two-layer set is selected on those two alone and needs no correction. Every split that gives two of the wild-type and two of the knockout libraries to selection is enumerated, 18 in LSK and 36 in GMP, so there is no seed; the held-out value is below the in-sample value in every split (mean inflation 1.74× in LSK and 3.31× in GMP). Over 200 leave-one-out splits in LSK, the selected elements fall in the three-layer corner again at a median 118× the 0.1% expected if the layers moved independently, and on held-out data they keep ΔATAC +0.470 against −0.079 and ΔH3K27ac +0.648 against −0.032 $\log_2$ at background enhancers.

(E) The propagation test under four enhancer–gene maps: the published activity-by-contact links at a score of at least 0.02, the same links restricted to a score of at least 0.10, the nearest expressed transcription start site, and every expressed start site within ±100 kb weighted by 1/(distance + 5 kb). ATAC-class minus H3K27ac-class difference in Fisher z, with ±1.96 SE and the two-sided test defined in the Methods: +0.219 [+0.090, +0.347], $P = 0.0008$ on the published map; +0.303 [−0.014, +0.620], $P = 0.061$ at a score of at least 0.10; +0.095 [−0.253, +0.444], $P = 0.59$ for the nearest start site; +0.125 [−0.088, +0.338], $P = 0.25$ for the ±100 kb map. The difference keeps its sign on all four maps and is resolved on the published map. The stricter map leaves 53 genes in the ATAC class, and the nearest-site map collapses 384 elements into 264 genes. On the published map 39 of the 122 ATAC-class elements carry a link (37 on the links where all three proxies of Figure S8I exist), and no map improves on that.

(F) The published map split by link score, each class against an empirical null of random enhancer sets of the same size. The H3K27ac class sits −4.29 SD below its own null among links scoring 0.02 to 0.035, −2.24 SD at 0.035 to 0.05, −0.39 SD at 0.05 to 0.10 and −0.21 SD at 0.10 or more, while $\rho$ moves from −0.140 to +0.073 and the null from +0.013 to +0.088. Dashed lines, ±2 SD. The deficit reported in the Results is concentrated in the lower-scoring half of the map.

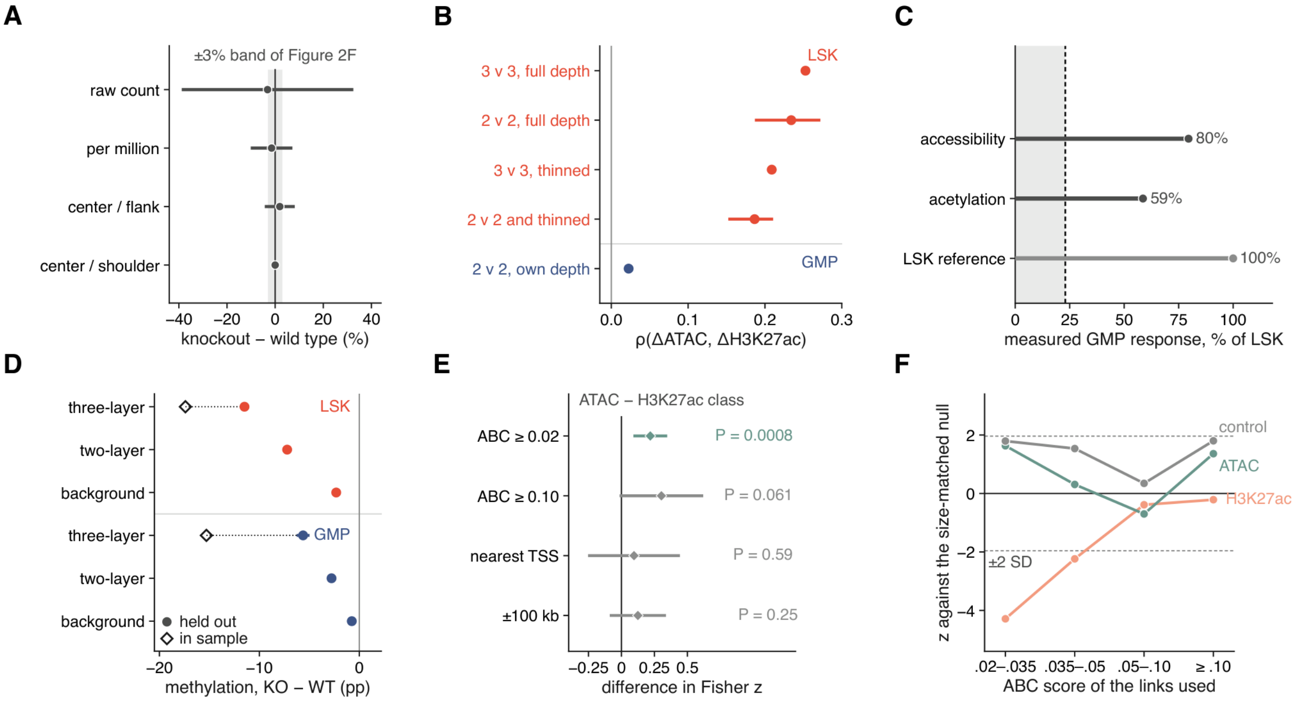



**Figure S5. The Response Assay by Assay, and What Makes the Coherence Measurable, Related to Figure 3**

(A and B) RNA-seq, knockout against wild type, in LSK (A) and GMP (B); DESeq2 Wald test, Benjamini–Hochberg adjusted. Grey hexagons, log density of genes with $q \geq 0.05$; red and navy points, genes up and down at $q < 0.05$; dashed line, $q = 0.05$. Genes beyond the axes are drawn at the edge as triangles (LSK 7, GMP 5). LSK: 72 up and 216 down at $q < 0.05$ (98 and 262 at $q < 0.10$), 15,874 genes with an adjusted *P*. GMP: 102 up and 181 down (208 and 272 at $q < 0.10$), 10,752 genes with an adjusted *P*. Genes whose adjusted *P* was not reported (independent filtering) are counted as not significant.

(C) What the 2 × 2 design can detect. Each assay was fitted with cell state + genotype + cell state × genotype (DESeq2 for counts; for WGBS, a per-enhancer linear model on logit methylation), Benjamini–Hochberg adjusted. Left two columns, the percentage of all tested features with $q < 0.05$ for the cell-state and genotype terms: ATAC 40.3% and 0.31% (n = 107,437 peaks), H3K27ac 36.0% and 5.10% (n = 75,767), RNA 66.7% and 1.50% (n = 13,632 genes), WGBS 17.5% and 0.00% (n = 53,437 enhancers). Right two columns, of the large estimates (|log2 fold change| > 1; |coefficient| > 0.10 on the logit scale for WGBS), the percentage reaching $q < 0.05$ for the genotype and interaction terms: ATAC 11.0% and 0.01%, H3K27ac 17.7% and 1.69%, RNA 19.8% and 1.94%, WGBS 0.00% and 0.00%. Outlined, below 0.1%: the ATAC and WGBS interaction tests, and the WGBS genotype test, have essentially no power and are not interpreted anywhere in this work. Color, percentage on a log scale; the values are those listed above.

(D) Bulk signal at enhancers, wild type (x) against knockout (y), LSK, for ATAC, H3K27ac and CTCF (log2 normalized reads, mean of replicates) and CpG methylation (percent methylated, mean of replicates). ATAC, H3K27ac and CTCF reads were scaled by median-of-ratios size factors computed at 5,000 randomly chosen peaks of each assay’s own peak set (peaks with reads in every LSK library); the CTCF knockout library is 3.8-fold more enriched than wild type at reproducible CTCF summits, so CTCF can be compared between genotypes only on this footing, and its replicates are the least reproducible in the set (F). Methylation per enhancer is the mean over CpGs covered by at least 5 reads, for enhancers with at least 3 such CpGs. Hexagons, log density; dashed line, identity; value, median knockout − wild type: ATAC +0.04, H3K27ac 0.00, CTCF +0.12 (log2), CpG methylation −1.60 percentage points. n = 29,003 (ATAC), 65,599 (H3K27ac), 14,865 (CTCF) and 52,758 (methylation) enhancers. Because size factors are set at peaks, a global shift in ATAC, H3K27ac or CTCF cannot be measured here (scaled by sequencing depth instead, the median H3K27ac change is −0.37 $\log_2$, with all three knockout libraries below wild type, so whether acetylation falls in bulk is not identifiable without spike-in); the response in Figure 3 is a property of individual elements, not of the bulk distribution.

(E) The size of each layer’s change on one scale. Per-enhancer change (knockout − wild type; the values of Figure 3) divided by the standard deviation of that layer’s change pooled over LSK and GMP (ATAC 0.377, H3K27ac 0.367 and CTCF 0.670 log2 units; CpG methylation 6.67 percentage points). Left half (red), LSK; right half (navy), GMP; bar, median; violins span the 0.25th to 99.75th percentiles. Standard deviations, LSK and GMP: ATAC 0.75 and 1.19, H3K27ac 1.24 and 0.67, CTCF 1.16 and 0.81, CpG methylation 1.01 and 0.97 (pooled-SD units). n = 29,003 (ATAC), 65,599 (H3K27ac), 14,865 (CTCF), 52,758 (LSK) and 53,071 (GMP) enhancers for methylation. The spread includes measurement error, which differs between layers and cell types (F).

(F) Split-half reliability of the change. Replicates of each genotype were split at random into two halves, giving two independent estimates of each enhancer’s change (x, one half; y, the other). Value above each map, the reliability: the mean Spearman correlation between halves over 40 random splits, Spearman–Brown corrected to the full sample. LSK: ATAC 0.55, H3K27ac 0.29, CTCF 0.25, CpG methylation 0.19. GMP: 0.14, 0.34, 0.20, 0.13. The split drawn is the one of the 40 whose correlation is closest to their mean. Hexagons, log density within the 2nd–98th percentiles; dashed line, identity. GMP ATAC has two replicates per genotype, so each half is a single library.

(G) Concordance against independence, ATAC × H3K27ac change. Elements binned into deciles of the ATAC change (x) and the H3K27ac change (y); color, observed/expected number of elements in each of the 100 cells (expected n/100). Outlined, the two concordant corners (top decile of both, bottom decile of both); value above, concordant elements over the n × 0.02 expected under independence: LSK enhancers 2.28× (1,325 elements; one-sided binomial $P = 1.6 \times 10^{-158}$), GMP enhancers 1.13× (654; $P = 1.2 \times 10^{-3}$), LSK promoters 1.71× (320; $P = 3.7 \times 10^{-19}$), GMP promoters 1.42× (267; $P = 2.0 \times 10^{-8}$). n = 29,003 enhancers and 9,375 promoters with both changes measured.

(H) Coupling of the change by element class. Spearman $\rho$ between the per-element changes of each pair of layers, at enhancers and promoters, in LSK and GMP. Point, $\rho$ (red, LSK; navy, GMP); bar, 95% bootstrap interval (2,000 resamples); open, the interval includes 0. ATAC × H3K27ac: enhancers +0.264 (95% interval 0.252–0.275, n = 29,003) and promoters +0.101 (0.081–0.121, n = 9,375) in LSK; +0.023 and +0.055 in GMP. n per cell, 8,267–53,071 elements measured in both layers.

(I) Per-enhancer change in accessibility (x, log2) against CpG methylation (y, percentage points), LSK. Spearman $\rho = -0.158$, n = 26,807 enhancers; GMP, $\rho = -0.057$ (n = 26,891); red, LSK; navy, GMP. Hexagons, log density; dashed lines, medians.

(J) Methylation change at the 209 enhancers in the extreme decile of all three layers in LSK (accessibility gain, H3K27ac gain, methylation loss; Figure 3C) against all enhancers with a methylation change (n = 52,758). Densities scaled to equal height; bar, median. The 209: median −16.0, mean −17.4 percentage points; all tested: median −1.6, mean −2.1. Dashed line, the selection cut: the bottom methylation decile of the 26,807 three-layer enhancers (−11.2 points), below which all 209 lie by construction. Cross-fitted across bisulfite replicates the drop is 11.5 percentage points [11.0, 11.9] (Figure S4D).

(K) Which layers call the same element, LSK. Calls: ATAC and H3K27ac, DESeq2 FDR < 0.1 and |log2 fold change| > 0.585; methylation, a fall of more than 10 percentage points. Columns, the ten largest exclusive intersections of the 4,206 elements in any set; top, bars and numbers, elements in each intersection; dots, set membership; right, set size. Single-layer classes account for most calls; 121 elements are called opening by ATAC and up by H3K27ac (78 without and 43 with a methylation fall).

(L) ATAC call against H3K27ac call, LSK, for the 44,691 elements with both an ATAC and an H3K27ac estimate. Color, log2 observed/expected under independence of the two calls; hatched, no elements. Elements, by ATAC call (opening, unchanged, closing) and H3K27ac call (up, unchanged, down): 121, 236, 0; 977, 42,836, 462; 0, 53, 6. Of 357 opening elements, 121 gain H3K27ac (13.8×; Fisher’s exact test, odds ratio 22.8, $P = 9.8 \times 10^{-103}$); of 59 closing elements, 6 lose it (9.7×).

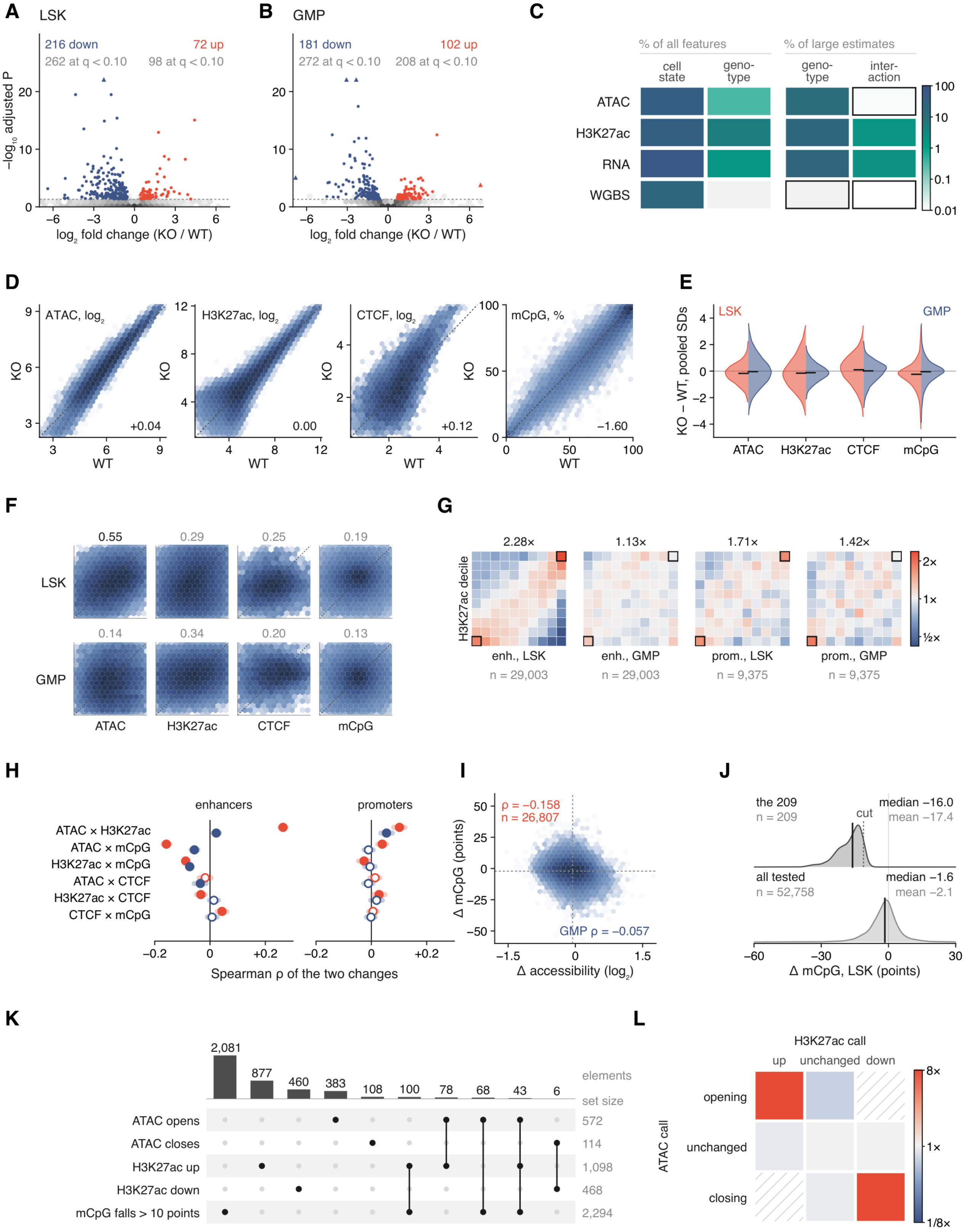


**Figure S6. COHERE: What the Model Returns, and Both Cell Types in One Fit, Related to Figure 3**

COHERE (fitted by maximum likelihood) models each enhancer’s measured change in layer l as $D(e, l) = \lambda(l)·s(e) + b(e, l) + \varepsilon(e, l)$, with $\varepsilon \sim N(0, c(l)·S(e, l)^2)$ (Figure 3F); n = 65,599 enhancers. Methylation is sign-reversed so that activation is positive in every layer. All panels are LSK unless stated.

(A) One enhancer at signal resolution: chr17:58,920,939–58,927,102 (6.2 kb, shaded), ±9 kb, in LSK. Grey, wild type: filled area (ATAC, H3K27ac, CTCF) or open circles and dashed line (CpG methylation); purple, knockout: line (ATAC, H3K27ac, CTCF) or filled circles and solid line (CpG methylation). ATAC and CTCF are single pooled tracks and H3K27ac is the mean of three replicates per genotype; every track is divided by a median-of-ratios size factor computed at 5,000 of that assay’s own peaks (CTCF: wild type 0.514, knockout 1.945). The grey range under each assay name is that track’s y scale. CpG methylation is drawn as the 341 covered CpGs (fraction methylated, 0–1) with a running mean of 9 neighboring covered CpGs; uncovered positions are left empty, not set to zero. Right, the element’s knockout − wild-type change as entered into the model: ATAC +1.00, H3K27ac +1.28 and CTCF −0.37 ($\log_2$ fold change), CpG methylation −14.6 percentage points. Posterior mean of s, $+4.00 \pm 0.62$ (posterior SD); rank 4 of the 56,415 elements measured in at least two layers; the element is one of the 209 three-layer enhancers of Figure 3C. CTCF is shown for completeness; it is the least reproducible assay and its magnitude should not be read.

(B) Each layer’s measured change split into the shared component ($\lambda^2$), the layer-only component ($\psi$) and measurement error ($c \cdot \text{mean } S^2$), as percentages of the total, LSK and GMP. Shade, percentage (white to dark grey, color bar). LSK: shared 34% (ATAC), 21% (H3K27ac), <1% (CTCF) and 2% (CpG methylation); GMP: <1%, 2%, <1% and 23%. Measurement error, LSK: 35%, 67%, 9% and 89%; GMP: 90%, 10%, 18% and 77%. $\psi$(CpG methylation) sits at its lower bound in GMP, so GMP’s 23% shared methylation is all of that layer’s non-error variance; the GMP split between layer-only change and error is weakly determined. *CTCF’s standard error is flat against read depth (Figure 3G), so its layer-only and error components are not separately identified (hatched); its loading is. n = 29,003 (ATAC), 65,599 (H3K27ac), 14,865 (CTCF) and 52,758 (LSK) or 53,071 (GMP) (CpG methylation) enhancers.

(C) Model-implied correlation between the true (error-free) changes of each pair of layers, $\lambda(p)\lambda(q)/\sqrt{((\lambda(p)^2 + \psi(p))(\lambda(q)^2 + \psi(q)))}$: LSK below the diagonal, GMP above. Color, r (±0.7). Enhancers measured in both layers: 8,693–52,758 (LSK) and 8,693–53,071 (GMP). Outlined, $|r| \geq 0.05$ with the sign of $\lambda(p)\lambda(q)$ held in all 6 half-sample fits. ATAC–H3K27ac, +0.57 (LSK) and +0.02 (GMP); H3K27ac–CpG methylation, +0.31 and +0.14; ATAC–CpG methylation, +0.28 and +0.14.

(D) Rank of every enhancer by the posterior mean of s in LSK (% of the 56,415 elements measured in at least two layers; log scale), as a cumulative distribution: the 209 three-layer enhancers (black), defined by a top-decile rule the model never saw, and all other elements (grey). Shaded, the top 5%. Median rank of the 209, 0.7%; all 209 lie in the top 5%.

(E) Spearman correlation between an enhancer’s change and the RNA change ($\log_2$ fold change, knockout − wild type) of its ABC-linked gene, LSK. Rows: the posterior mean s, and each layer’s own change (CpG methylation as loss); then two partial correlations, s given H3K27ac and H3K27ac given s (each residualized on the other by linear regression); bottom row, s fitted in GMP against GMP RNA. Point, $\rho$ (red, LSK; navy, GMP); bar, 95% interval from Fisher’s z ($n - 3$; $n - 4$ for the partial rows); filled, $P < 0.05$. Right, p. n = 22,638 enhancer–gene pairs for s, H3K27ac and the partial rows; 10,923 (ATAC), 18,005 (CpG methylation), 5,789 (CTCF) and 19,713 (GMP). s, +0.049 ($P = 1 \times 10^{-13}$); H3K27ac, +0.042 ($P = 2.3 \times 10^{-10}$); s given H3K27ac, +0.036 ($P = 6.4 \times 10^{-8}$); H3K27ac given s, +0.004 ($P = 0.58$); s in GMP, +0.011 ($P = 0.12$). Two-sided p for Spearman $\rho$.

(F) Leave one layer out. Each layer is hidden in turn, the model refitted on the others, and the posterior mean of s compared with the hidden layer. Left, Spearman r with the hidden layer for the posterior (filled), for the best single remaining layer (open; H3K27ac when ATAC is hidden, ATAC otherwise) and for the posterior with its element labels permuted (grey), all three scored on the same enhancers (measured in the hidden and the baseline layer): n = 29,003 (ATAC, H3K27ac), 8,693 (CTCF) and 26,807 (CpG methylation). Posterior against the best single remaining layer: ATAC hidden, +0.248 against +0.264; H3K27ac hidden, +0.213 against +0.264; CTCF hidden, −0.037 against −0.017; CpG methylation hidden, +0.173 against +0.158; shuffled, $|r| \leq 0.007$. Right, among the confident gains the remaining layers call (local false sign rate < 0.05, s > 0), the percentage whose hidden-layer change is positive (“called”), against all enhancers measured in the hidden layer and at least two of the others (“all”): ATAC hidden, 77% of 39 against 41% (median $\log_2$ fold change +0.170 against −0.062; $P = 2.8 \times 10^{-9}$); CpG methylation hidden, 79% of 2,592 against 65% (median loss 4.2 against 1.9 percentage points; $P = 3 \times 10^{-86}$); two-sided Mann–Whitney U test, called against the rest. —, not computed.

(G) Both cell types in one model: a shared response per cell type, s(LSK) and s(GMP), with unit-norm loadings and a 2 × 2 factor covariance (variances 0.54 and 0.17); their correlation $\rho = +0.851$. Below, the nested likelihood-ratio tests ($2\Delta\log L$ against the named null, with its degrees of freedom) and $\Delta BIC = 2\Delta\log L - df \cdot \ln n$, $n = 65,599$. Factors uncorrelated ($\rho = 0$), 3,187 on 1 df (ΔBIC +3,175); no factor in GMP, 3,582 on 5 df (+3,526); no factor in LSK, 6,956 on 5 df (+6,901). The first two nulls are nested, so GMP’s own coordination is their difference: 395 on 4 df, ΔBIC +351, identical to the separate GMP fit (Figure 3I). Grey text, no support.

(H) Loadings of the joint model in (G), scaled by each factor’s SD, one row per layer: red, LSK; navy, GMP. LSK: ATAC +0.43, H3K27ac +0.58, CTCF −0.06, CpG methylation +0.10. GMP: +0.04, +0.36, −0.04, +0.18. Because ρ ties GMP’s factor to LSK’s, the joint GMP factor is the GMP change at LSK-responsive enhancers, mostly H3K27ac; GMP fitted alone (Figure 3H) is led by CpG methylation.

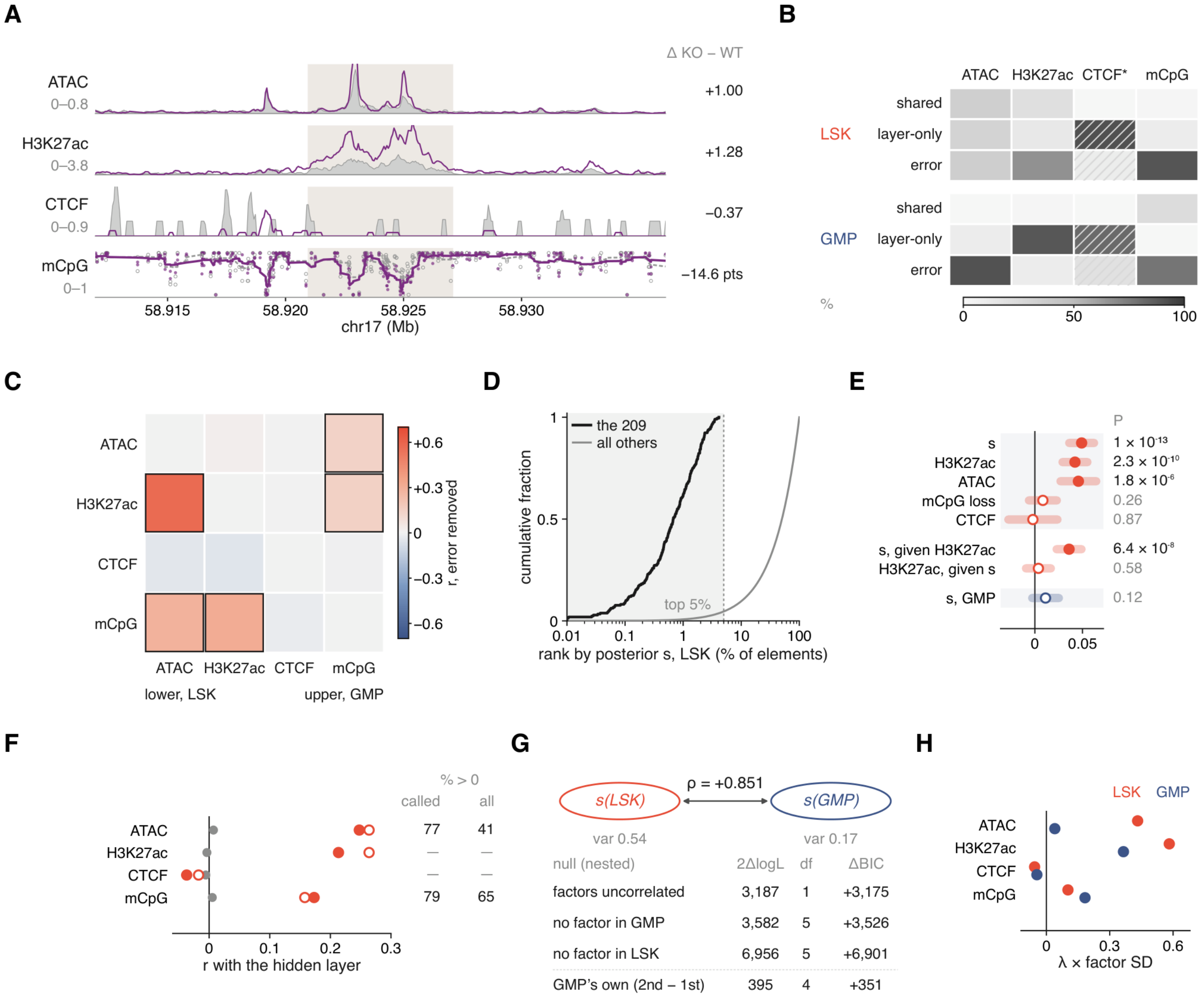



**Figure S7. The Knockout Response along Differentiation, in Single Cells, Related to Figure 3**

The bulk design sorted two populations. The *Mx1*-Cre scATAC-seq carries the same genotype comparison — three wild-type and three knockout mice, 75,696 cells with at least 1,000 insertions — in 19 annotated populations, so the two-point contrast can be read as a gradient. The classes are those of Figure 7G, taken as the module enhancers carrying each bulk label: three-layer gain (209) and three-layer loss (92), two-layer gain (800) and two-layer loss (525), the H3K27ac class (390), the ATAC class (80) and CTCF-bound elements (2,271). Per cell, insertions falling in a class are counted as a share of insertions in a background set of 20,382 LSK-biased regions, so a difference in signal-to-noise between genotypes cancels within the cell. Counts are pooled per mouse and population; the readout is $\log_2$(mean of the three knockout mice / mean of the three wild-type mice), and the 95% intervals come from 2,000 resamples of mice with replacement. Six populations along the myeloid axis are drawn, labeled HSC (HSC/MPP), LMPP, CMP, GMP, mono (monocyte/macrophage) and neut (neutrophil); 352–8,941 cells each.

(A) The two-layer gain elements, the 800 coordinated in accessibility and H3K27ac in bulk LSK. $Log_2$ knockout/wild type by population with its 95% interval; dashed, the fitted trend. HSC/MPP +0.236, LMPP +0.230, CMP +0.245, GMP +0.117, monocyte +0.033, neutrophil +0.044; slope −0.0480 per step [−0.0619, −0.0341]. In every one of the six populations the three knockout mice separate completely from the three wild-type mice.

(B) The three-layer gain elements, the 209 that also lose methylation (Figure 3C), as in (A): +0.316, +0.325, +0.220, +0.121, +0.051 and +0.016; slope −0.0691 [−0.0894, −0.0451]. The effect is gone by the neutrophil.

(C) The loss side: two-layer loss (525) and three-layer loss (92). Two-layer loss −0.212, −0.089, −0.095, −0.076, −0.214 and −0.113, slope +0.0040 [−0.0324, +0.0387]; three-layer loss −0.245, −0.236, +0.087, −0.091, −0.240 and −0.111, slope +0.0136 [−0.0265, +0.0539]. The loss is present in every population and does not change along the axis.

(D) Every class in every population. Area, |$log_2$ knockout/wild type|; color, its sign; ring, the three knockout mice separate completely from the three wild-type mice. Rows, the seven classes; columns, the six populations.

(E) The trend for each class: the slope of $log_2$ knockout/wild type per step along the six populations, with the 95% interval over 2,000 resamples of mice; filled, the interval excludes 0. Rows as in (D). Three-layer gain −0.0691 [−0.0894, −0.0451]; two-layer gain −0.0480 [−0.0619, −0.0341]; H3K27ac class −0.0302 [−0.0584, −0.0025]; ATAC class −0.0240 [−0.0334, −0.0115]; CTCF-bound −0.0178 [−0.0305, −0.0035]; two-layer loss +0.0040 [−0.0324, +0.0387]; three-layer loss +0.0136 [−0.0265, +0.0539].

(F) The gradient recomputed within strata of sequencing depth, because depth falls along the axis (median insertions per cell, median over mice, wild type and knockout: HSC/MPP 8,714 and 6,832; CMP 13,240 and 6,708; neutrophil 4,173 and 3,838). Cells are binned by $log_2$ insertions in steps of 0.5; only bins holding at least 50 cells of each genotype are used and each bin is weighted equally; CMP has no such bin and is left out. Filled circles and solid lines, all cells (as in A and B); open squares and dashed lines, depth-matched. Two-layer gain +0.243, +0.239, —, +0.096, +0.052 and +0.057; three-layer gain +0.329, +0.313, —, +0.061, +0.057 and +0.056. Black, two-layer gain; grey, three-layer gain. Y axis as in (A).

(G) Wild-type level of three classes along the axis, as the class insertion rate over the background rate (the label above the panel carries the unit). The gain classes are not less accessible in mature cells: two-layer gain 4.5, 4.2, 4.9, 6.2, 5.7 and 7.4; three-layer gain 1.0, 1.0, 1.1, 1.4, 1.1 and 1.4. Both are highest in GMP and neutrophils, where the knockout effect is smallest, so the gradient in (A) and (B) is not a floor effect. Black, two-layer gain; grey, three-layer gain; pale grey, two-layer loss.

(H) Every annotated population with at least 300 cells, at the two-layer gain elements, sorted by effect; bars, 95% intervals; filled, the three knockout mice separate completely from the three wild-type mice. Pro B +0.317 (interval 0.049–0.539, 462 cells), CMP +0.245, HSC/MPP +0.236 and LMPP +0.230 lead; basophil/mast +0.030, monocyte +0.033 and neutrophil +0.044 are last.

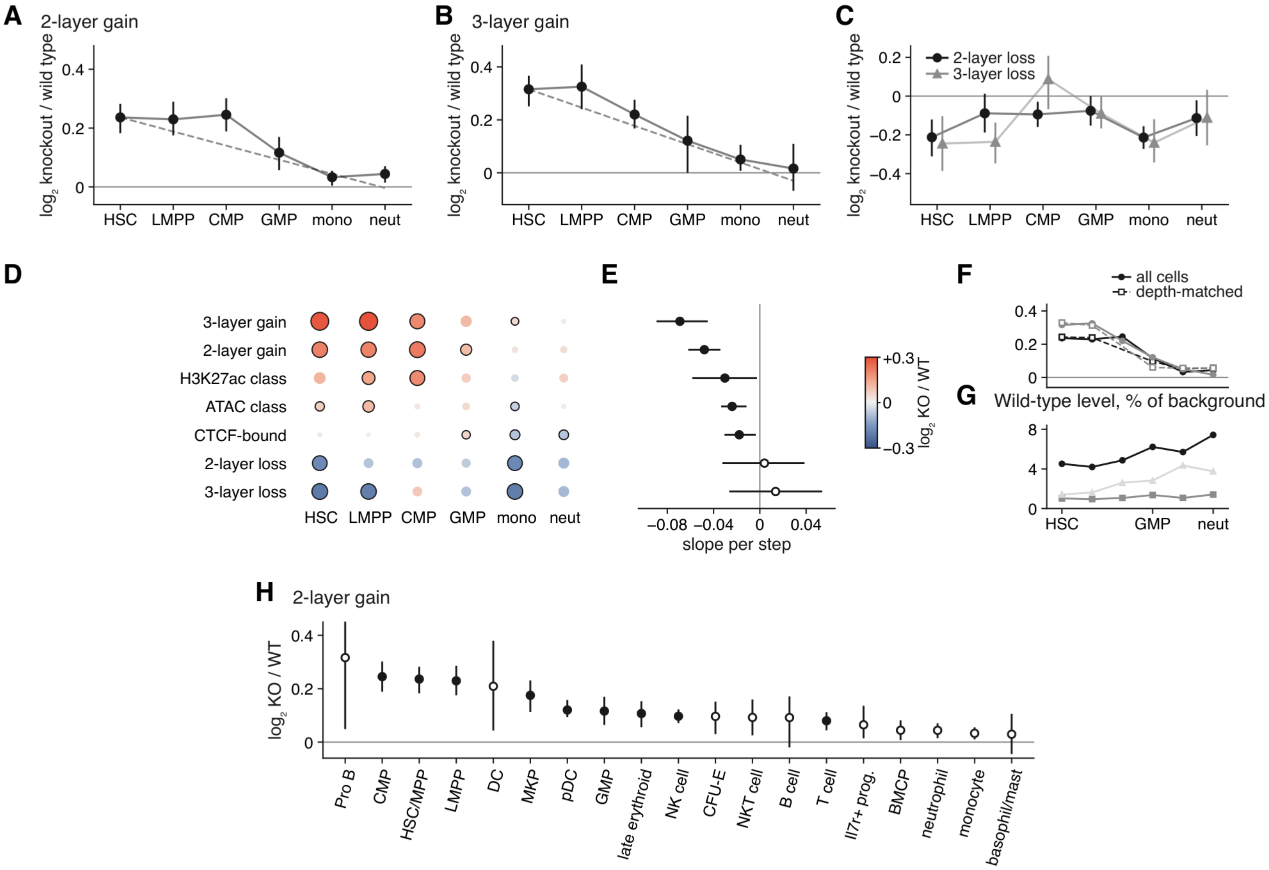


**Figure S8. The Responding Elements at Signal Resolution, by Genomic Distance, at One Locus, and under Three Proxies, Related to Figure 4**

(A) Mean signal ±2 kb (50-bp bins) at the 430 enhancers whose H3K27ac response to STAG2 loss depends on cell state (the H3K27ac class, first shown in Figure 2G; interaction FDR < 0.1, $\log_2$ fold change < −0.585; red, LSK; navy, GMP) and at 1,200 matched controls (genotype-responsive at FDR < 0.1 and $|\log_2 \text{ fold change}| > 0.585$ without a cell-state interaction, randomly subsampled; grey). Solid, knockout; dashed, wild type. Read midpoints from the alignments, scaled by the DESeq2 median-of-ratios size factors of each assay’s differential count matrix and averaged over replicates. Below each plot, knockout/wild-type ratio of the mean signal over the central 400 bp, the 430 against the controls: ATAC, LSK 1.38 versus 1.16 and GMP 1.02 versus 0.97; H3K27ac, LSK 2.21 versus 1.66 and GMP 1.16 versus 1.33.

(B) The same 430 elements, knockout minus wild type, one row per element, sorted once by the mean LSK ATAC change over the 4-kb window and held in that order across the four maps. Color limits ±5 (ATAC) and ±10 (H3K27ac), shared by LSK and GMP; larger values are clipped. ρ, Spearman correlation across the 430 between the central-400-bp changes in ATAC and H3K27ac: LSK +0.50 ($P = 3 \times 10^{-28}$), GMP +0.06 ($P = 0.23$).

(C) CTCF ChIP-seq at the same elements: $\log_2$ knockout/wild-type ratio of the mean signal over the central 400 bp under three scalings, library size (bigWig as supplied), DESeq2 size factors of the CTCF peak count matrix (as in A), and median-of-ratios factors at CTCF’s own reproducible summits (summits found in ≥2 replicates of each genotype; LSK, all 2,190; GMP, 5,000 of 15,436; knockout/wild-type factor ratio 3.78 in LSK and 2.15 in GMP). No reproducible LSK CTCF summit lies within 500 bp of any of the 430 (GMP, 2 of 430; controls, 5 and 34 of 1,200), so the signal here is background, and its knockout/wild-type ratio at the 430 in LSK runs from +0.39 to −1.53 depending only on the scaling (library size, count matrix, CTCF peaks: LSK 430 +0.39, −0.39, −1.53; LSK controls +0.98, −0.05, −0.94; GMP 430 +0.08, −0.26, −1.03; GMP controls +0.52, −0.02, −0.59). Color, $\log_2$ ratio. CTCF difference maps are therefore not shown.

(D) Agreement of the per-enhancer change between pairs of enhancers on the same chromosome (Pearson r), by the distance between them (bins 0–25, 25–50, 50–100, 100–200 and 200–400 kb, labeled by upper edge), for the knockout-minus-wild-type response (KO − WT) and for a difference that contains only noise, wild-type replicate 1 minus replicate 2 (WT1 − WT2), computed over the same pairs. Color, r. The response exceeds its null in all 20 cells, by 1.5- to 3.3-fold for ATAC and 2.9- to 24.2-fold for H3K27ac. Pairs per bin: ATAC, 24,976–114,797; H3K27ac, 153,191–607,429 (correlations on up to 150,000 sampled pairs).

(E) Every spatial contrast as the difference in agreement (r) between two groups of enhancer pairs at the same distance: KO − WT minus the WT1 − WT2 null (from D); pairs in the same wild-type enhancer module minus pairs in different modules (accessibility change); pairs within one domain minus pairs that cross a domain boundary. Color, the gap in r. Hatched, the two groups’ pair counts differ more than 5-fold (up to 95-fold within 25 kb), so the gap compares different populations; blank, not estimated. Beyond 100 kb, the ATAC module gaps are −0.00 to +0.04 and the count-matched ATAC domain gaps −0.002 to +0.007; the count-matched H3K27ac domain gaps are +0.013 to +0.073.

(F) Balanced Hi-C contacts in LSK (10-kb bins; merged libraries) over chr13:95.55–95.77 Mb, wild type above the diagonal and knockout below; triangle, the element in (G). Spearman $\rho$ between wild-type and knockout contacts over the 231 off-diagonal bin pairs, 0.82. Measured against the chr13 median $\log_2$ knockout/wild-type ratio at each distance, the window’s bin pairs sit at a median of +0.13.

(G) chr13:95,558,998–95,769,547, LSK (top four tracks) and GMP (bottom four). Red, LSK; navy, GMP. Coverage tracks: pale fill, wild type; full-color line, knockout (CpG methylation: pale points, wild type; full-color points, knockout); each wild-type/knockout pair scaled by median-of-ratios size factors at 5,000 of that assay’s own peaks (CTCF, the reproducible summits in C); H3K27ac, mean of three replicates per genotype. Number at right, the track’s range. CpG methylation, mean fraction methylated over the covered CpGs in each 500-bp bin; bins without a covered CpG are left empty (4,832–4,842 covered CpGs in view). Band, the element (chr13:95,654,606–95,655,794, 1,188 bp, wild-type module M1); dashed line, the *F2r* transcription start site. Below, each of the 41 enhancers in the 194.5-kb window, in genomic order and connected to its position, with its change in ATAC and H3K27ac ($\log_2$ fold change) and CpG methylation (percentage points) in LSK and GMP; outlined, the element; grey, not measured (ATAC was tested at 12 of the 41). 32 of 41 gain H3K27ac in LSK (78%, against 44.8% of 65,599 enhancers genome-wide) and 22 of 41 in GMP (54%, against 42.7%).

(H) The element and its gene in LSK and GMP: change at the element in ATAC, H3K27ac ($\log_2$ fold change) and CpG methylation (percentage points); percentage of the window’s 41 enhancers, and of all enhancers, that gain H3K27ac; and *F2r* RNA-seq (DESeq2 $\log_2$ knockout/wild-type, Wald p, mean normalized reads). *F2r* is the element’s only ABC-linked gene, 36 kb from the element. LSK: +1.25, +1.08 and −21.3; *F2r* +0.74, $P = 0.002$ (adjusted $P = 0.097$). GMP: +0.12, +0.35 and −13.1; *F2r* is barely expressed in GMP (3.7 mean reads; grey text, fewer than 10 reads).

(I) Propagation to transcription under three proxies for the enhancer response, on the links where all three exist (79,133 ABC links at 13,636 enhancer midpoints, 15,705 genes, of 194,642 links in all). ΔATAC and ΔH3K27ac are the within-LSK DESeq2 $\log_2$ fold changes at the element; COHERE is the posterior coherence score s_LSK. Per gene, the ABC-weighted mean of the proxy over its links, against the gene’s ΔRNA, as in Figure 4G. Rows, the sets of Figure 4E (ATAC class, 37 of its 122 elements carry a link, 276 links, 276 genes; H3K27ac class, 152 midpoints, 782 links, 712 genes; matched controls, 731 midpoints, 3,794 links, 3,214 genes); marker, the proxy. Line, 2.5th–97.5th percentile of 1,200 gene bootstraps; grey bar, mean ±1 SD of 400 size-matched draws of midpoints from the three sets pooled; grey tick, that mean. Spearman $\rho$ with ΔATAC, ΔH3K27ac and COHERE: ATAC class +0.154, +0.148, +0.197; H3K27ac class −0.004, −0.034, −0.013; controls +0.073, +0.078, +0.094. Against its own null the H3K27ac class sits below with all three proxies (−1.9, −2.3, −2.5 SD; $P$ = 0.028, 0.010, 0.005) and the ATAC class above with all three without clearing it (+1.0, +1.2, +1.4 SD; $P$ = 0.15, 0.11, 0.08). Within a set, no proxy carries the gene better than another on the same genes (Steiger’s test for dependent correlations, $P$ = 0.17–0.93; the exception is COHERE over ΔATAC in the controls, $P = 0.021$). The proxies are correlated over these links (ΔATAC with ΔH3K27ac $\rho$ = +0.32, COHERE with ΔATAC +0.81, COHERE with ΔH3K27ac +0.69), so the three rows of a set are not independent tests.

(J) Difference between the two interaction classes in Fisher-transformed $\rho$ (ATAC class minus H3K27ac class), by proxy; line, 95% interval; filled, the interval excludes zero. ΔATAC +0.160 ($P = 0.025$), ΔH3K27ac +0.183 ($P = 0.010$), COHERE +0.213 ($P = 0.0028$). Figure 4H’s +0.22 ($P = 8.3 \times 10^{-4}$) is the same contrast over all links rather than the complete-case subset, and uses the signal difference carried in the ABC link table rather than the DESeq2 fold change (the two agree at $\rho = +0.75$). The H3K27ac class also sits below the matched controls with the two proxies that separate them (ΔH3K27ac −0.112, $P = 0.0068$; COHERE −0.108, $P = 0.0092$; ΔATAC −0.078, $P = 0.060$), and the ATAC class is never significantly above them ($P = 0.10$–$0.26$).

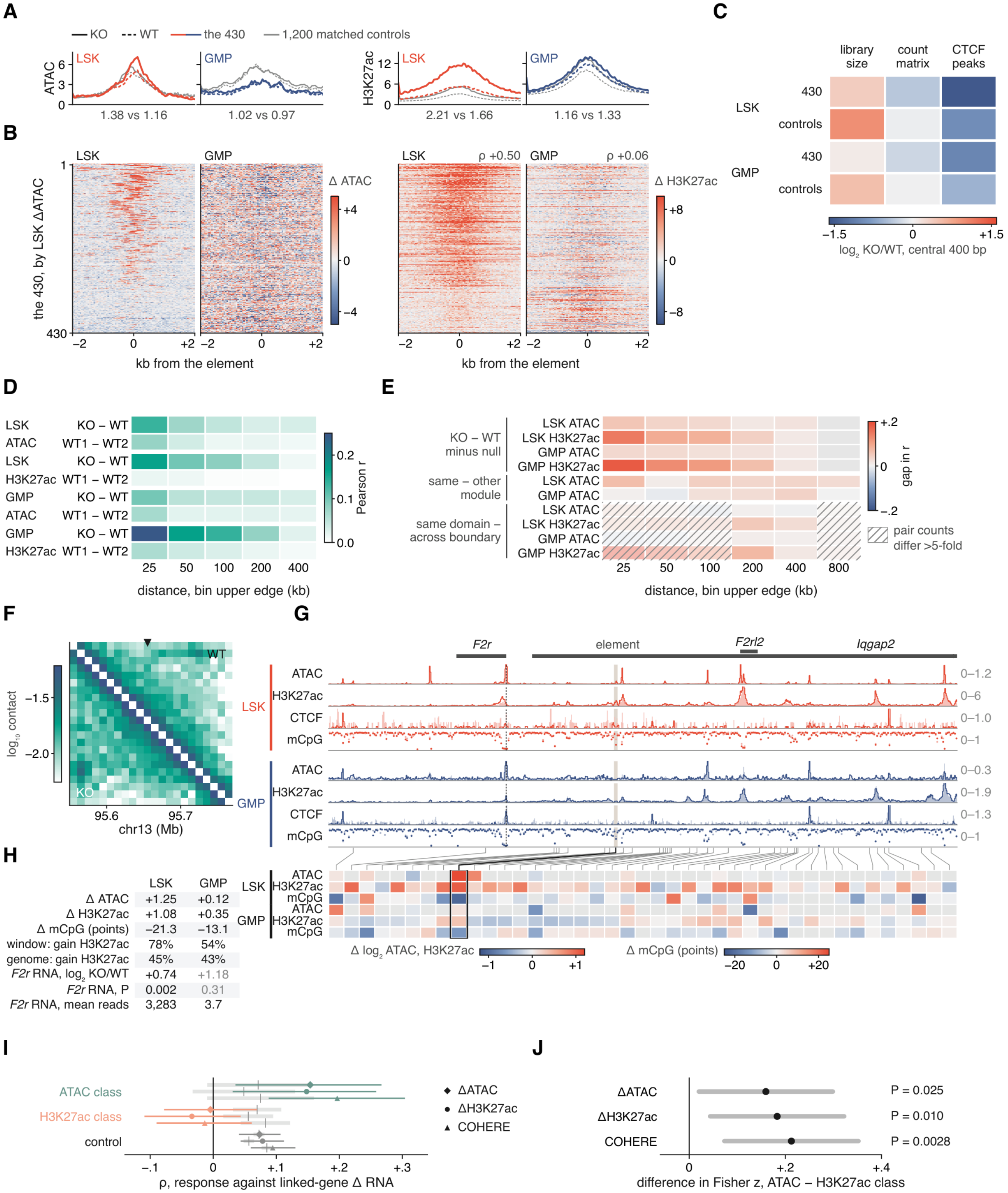


| | LSK | GMP |
| --- | --- | --- |
| Δ ATAC | +1.25 | +0.12 |
| Δ H3K27ac | +1.08 | +0.35 |
| Δ mCpG (points) | −21.3 | −13.1 |
| window: gain H3K27ac | 78% | 54% |
| genome: gain H3K27ac | 45% | 43% |
| *F2r* RNA, $log_2$ KO/WT | +0.74 | +1.18 |
| *F2r* RNA, P | 0.002 | 0.31 |
| *F2r* RNA, mean reads | 3,283 | 3.7 |



**Figure S9. How the Modules Were Chosen, What Each Carries, and the Modules across the Full 2 × 2, Related to Figure 5**

(A) Choice of k. k-means on the six z-scored wild-type features (H3K27ac, ATAC and CpG methylation in LSK and GMP) of the 50,313 assigned enhancers; a fresh fit at k = 6 reproduces the module labels exactly (adjusted Rand index 1.000). Top block: mean silhouette (5,000 sampled enhancers), percentage drop in within-cluster sum of squares from k − 1 to k, and the median adjusted Rand index between the full-data fit and fits to 20 random 80% subsamples at the same k. Silhouette is highest at k = 2 (0.408), 0.396 at k = 5 and 0.327 at k = 6; the drop in inertia is 10.8% at k = 5, 11.2% at k = 6 and 7.1% at k = 7; resampled adjusted Rand index 0.988 at k = 6 (medians 0.970–0.994 across k = 2–12). Bottom block: for each k = 6 module, the largest share of its enhancers that falls in a single cluster when k-means is run at k (k = 6 is the reference, so these shares are 1 by construction); right column, median Jaccard index between each module and its best-matching cluster across the 20 subsamples at k = 6 (0.979–0.997). Outlined, k = 6. Top block: shade scaled within each row, with the row’s range at right (silhouette 0.25–0.41, inertia drop 4–19%, adjusted Rand index 0.97–0.99). Bottom block and right column: one scale from 0.3 to 1 (color bar).

(B) Enhancer state transitions on STAG2 loss. Each enhancer is placed in the top (+) or bottom (−) decile of its knockout − wild-type change in accessibility and in H3K27ac (deciles over the 29,003 enhancers with both changes measured in that cell type); columns, co-activated (+ +), co-repressed (− −), opened with H3K27ac lost (+ −) and closed with H3K27ac gained (− +). Shade, $\log_2$ of the count over n/100, the count expected if the two changes were independent (color bar, −2 to +2). n = 24,917 module enhancers (M0, 3,667; M1, 8,139; M2, 6,050; M3, 2,920; M4, 1,603; M5, 2,538). LSK, all modules: 463 (1.86×), 495 (1.99×), 67 (0.27×) and 115 (0.46×); M5, 89 enhancers closed with H3K27ac gained (3.51×). GMP, all modules: 207, 334, 317 and 154. The LSK co-activated and co-repressed enhancers are the coordinated gain and loss sets in (D).

(C) HOMER known-motif enrichment in each module, −log P as reported by HOMER, for 25 motifs grouped into the ETS family (19), RUNX1 and C/EBP and bZIP factors (5). Largest value per module: M0, Etv2 19.5; M1, ERG 74.6; M2, ERG 197.4; M4, SpiB 21.0; M5, CEBP 150.7. M3 returns 0 for 24 of 25 motifs (Atf4, 0.0003).

(D) Where defined element sets fall among the modules, as fold over each module’s share of the relevant background. LSK coordinated gain and loss (the co-activated and co-repressed enhancers of B; background, 24,917 module enhancers with both changes). The two interaction classes of Figure 4 (H3K27ac class, 334 module enhancers; ATAC class, 71; background, 50,313 module enhancers). Six response types from k-means on the standardized eight-layer knockout response (ATAC and H3K27ac in LSK and GMP, CpG methylation, compartment, local contact and linked-gene RNA; 15,845 elements, 14,610 in a module), numbered by decreasing LSK H3K27ac change and named by their largest mean z scores: type 1, ATAC LSK +0.61, H3K27ac LSK +0.81 and GMP +0.70, methylation −0.59; type 2, linked-gene RNA −2.90; type 3, local contact +1.03; type 4, compartment +1.45; type 5, ATAC LSK −1.59; type 6, H3K27ac LSK −0.68 and GMP −0.76. Bubble area and shade, $\log_2$ fold (color bar and size key at right); ring, Benjamini–Hochberg $q < 0.05$ across the 60 cells (two-sided Fisher’s exact test). Every type × module cell holds at least 20 elements. Coordinated loss: M3, 1.91×; M4, 0.16×. H3K27ac class: M5, 3.36× and M0, 2.93× (odds ratios 4.09 and 3.64). ATAC class: M4, 6.58× (odds ratio 8.48).

(E) Spearman ρ, within each module, between the per-enhancer change in CpG methylation and the change in ATAC or H3K27ac, LSK and GMP. Point, ρ; bar, 95% interval from 2,000 bootstrap resamples; filled, interval excludes 0; open, includes 0. Rows, modules M0–M5 and all enhancers (bottom). n = 1,588–7,880 enhancers per module in LSK (23,943 in all) and 1,589–7,882 in GMP (24,002). All 24 module estimates are negative; intervals exclude 0 in 12 of 12 (LSK) and 9 of 12 (GMP). All enhancers, LSK: ATAC × methylation −0.15, H3K27ac × methylation −0.13.

(F) Change per module in each contrast of the 2 × 2: genotype (knockout − wild type) in LSK and in GMP, and cell state (GMP − LSK) in wild type and in knockout; ATAC and H3K27ac as $\log_2$ fold change, CpG methylation as the difference in fraction methylated. n = 1,657–8,372 enhancers per module. Shade is scaled to each layer’s largest absolute value (color bars under each layer: ATAC ±1.5, H3K27ac ±1.8, CpG methylation ±0.19). Outlined, M5: cell state in wild type, ATAC +1.47, H3K27ac +1.77, methylation −0.194.

(G) Absolute cell-state effect (wild type) over absolute genotype effect (LSK) for each module and layer, from (F). Shade, log scale from 1× to 100× (color bar). All 18 ratios exceed 1, from 1.25× (M3, methylation) to 83× (M1, ATAC).

(H) Genotype effect in LSK (x) against GMP (y) for each module and layer, from (F). Dashed line, identity. Spearman ρ across the six modules: ATAC −0.54 (exact permutation $P = 0.30$), H3K27ac +0.94 ($P = 0.017$), CpG methylation +0.60 ($P = 0.24$); all 18 points, +0.14 ($P = 0.58$).

(I) Median knockout − wild-type RNA change in LSK ($\log_2$ fold change) of each enhancer’s strongest ABC-linked gene, by octile of the enhancer’s H3K27ac change (columns) and by quartile of that link’s ABC score (rows; bottom row, all links); shade, color bar from −0.05 to +0.05. n = 40,074 enhancers (10,495 genes), 10,018–10,019 per quartile. Right, Spearman $\rho$ between the enhancer’s H3K27ac change and the gene’s RNA change: all, +0.051 ($P = 3 \times 10^{-24}$); quartiles 1–4, +0.057, +0.051, +0.042 and +0.040 (each $P < 10^{-4}$).

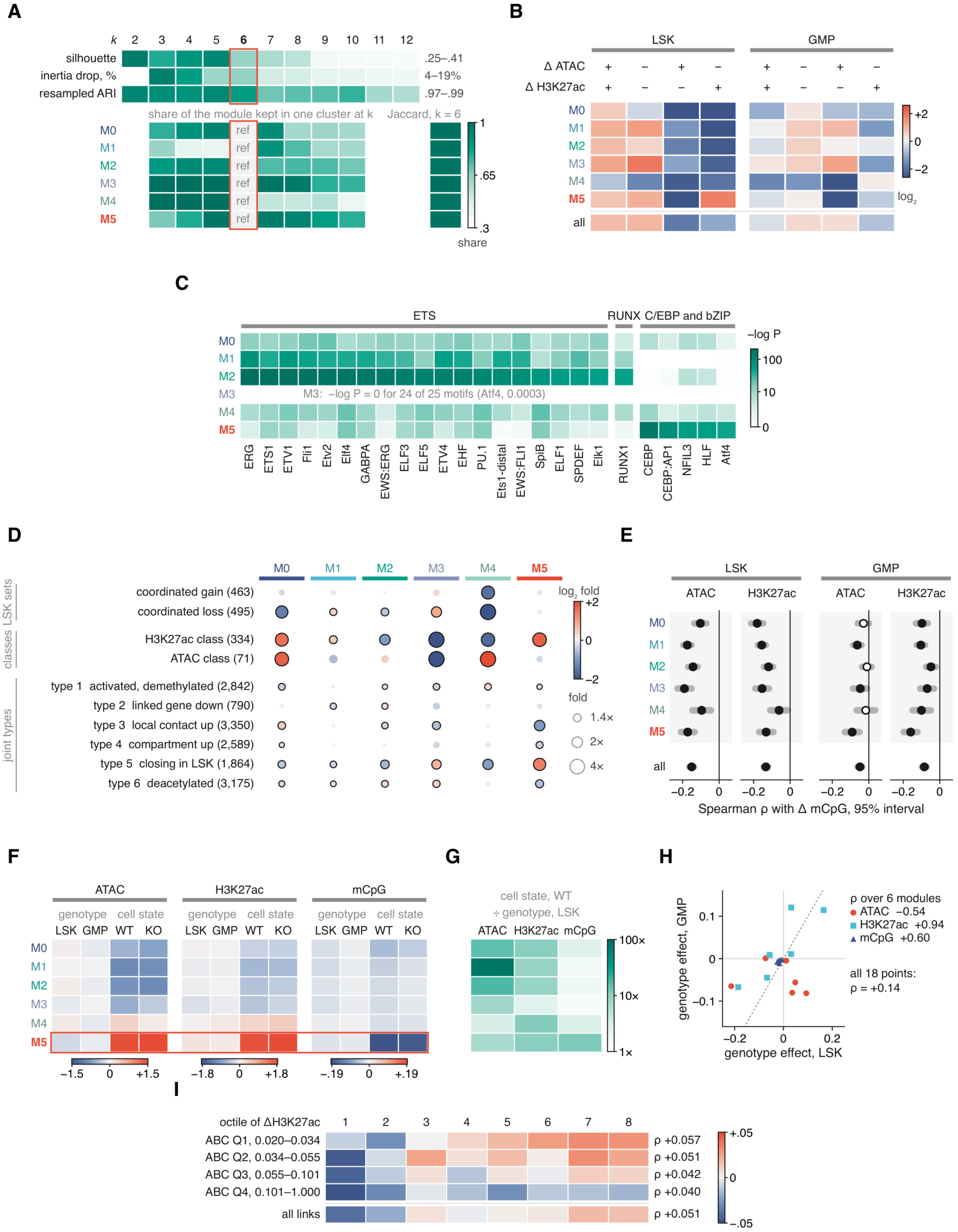


**Figure S10. The Programs M5 Serves, the TNF Control, and M5 Accessibility across Hematopoietic Populations, Related to Figure 5**

(A) The 25 programs with the highest M5 z in the scan of Figure 5G (2,764 programs × 6 modules; same unit, null and correction). Point, z of the program’s M5 share of ABC links; filled, $q < 0.05$; dashed line, the z at $q = 0.05$; color, the collection; right column, M5 fold (the program’s M5 share over that of all linked expressed genes). Six programs pass $q < 0.05$: IL-1β-induced genes (z = 5.38, $q = 0.0006$), neutrophil degranulation (4.44, 0.019), regulation of postsynapse organization (4.29, 0.024), recruitment of NuMA to mitotic centrosomes (4.27, 0.024), genes up in wild-type GMP (4.26, 0.024) and centrosome maturation (4.21, 0.027). Ranks 7–25 have $q$ = 0.065–0.080; they include TLR7/8/9 and MyD88 cascades and TNF production, and also centrosome, cilium and mitotic sets. Truncated names: Reactome “Regulation Of PLK1 Activity At G2/M Transition” and “TRAF6 Mediated Induction Of NFkB And MAP Kinases Upon TLR7/8 Or 9 Activation”; GO “Regulation of Tumor Necrosis Factor Production”.

(B and C) Gene set enrichment analysis of the 179 M5 target genes, as in Figure 5H, on the TNF ranking (B; DESeq2 Wald statistic for TNF against control in wild-type LSK, two mice, design mouse + stimulus) and on the TNF ranking with the IL-1β statistic regressed out (C). B, NES 1.68, FDR = 0.0001; C, NES 0.89, FDR = 0.89 (10,000 gene-set permutations). The IL-1β and TNF statistics correlate (Spearman $\rho = 0.49$), so the enrichment in B is carried by the response the two stimuli share. NES for every module on all five rankings is in Figure 5I.

(D) Accessibility of the M5 enhancers in single wild-type cells of the *Mx1*-Cre scATAC-seq (the dataset of Figure S7; three wild-type mice, 35,191 cells, of which 35,145 fall in its 19 populations). The modules were defined on bulk LSK and GMP profiles (Figure 5A); single cells place them in populations the bulk design did not sort. Left, cells colored by population group, the groups named beneath. Right, the M5 share of each cell: its insertions in the 3,492 M5 enhancers as a fraction of its insertions in all 50,313 module enhancers, as $\log_2$ relative to that fraction over all wild-type cells of the 19 populations (0.092), averaged over the cell’s 30 nearest neighbors from the same mouse; color bar from −1.5 to +1. A cell carries a median of 144 insertions in M5 enhancers and 1,799 in module enhancers.

(E) M5 share by population in the *Mx1*-Cre cohort, from insertions pooled over each mouse’s cells of the population; $\log_2$ relative to all wild-type cells. Dot, one mouse (20–3,025 cells); tick, the mean of the three mice; line, their range; label colors, the groups of (D). Means, lowest to highest: MkP −1.09, T cell −0.96, CFU-E −0.93, late erythroid −0.80, NK cell −0.78, B cell −0.75, $Il7r^{+}$ lymphoid progenitor (prog.) −0.73, pro-B −0.70, HSC/MPP −0.66, LMPP −0.45, DC +0.06, pDC +0.15, CMP +0.20, NKT cell +0.23, basophil/mast cell +0.23, BMCP +0.35, GMP +0.50, monocyte/macrophage +0.53 and neutrophil +0.75, a 3.6-fold range (1.77–1.94 $\log_2$ units within single mice). Spearman $\rho$ between mice across the 19 populations, 0.91–0.97. In each mouse HSC/MPP < LMPP < CMP < GMP, and the neutrophil is highest.

(F) As (E) in the GOLDILOX cohort: the three wild-type reference mice (WT Dre 2, WT D+C 1 and WT D+C 2; 15,040 cells, a median of 595 insertions in M5 enhancers per cell), by HemaScribe subtype, for the 20 subtypes with at least 100 reference cells (14,049 cells; 10–1,467 per mouse and subtype); label colors as in (D), by the compartment family of the subtype. Means, lowest to highest: MkP −1.29, HSC −1.20, megakaryocyte −1.19, NK cell −1.15, T cell −1.11, EryP −1.01, RBC −0.96, MPP2 −0.89, B cell −0.77, MPP4 −0.37, CLP −0.33, $Fc\gamma R^{-}$ MPP3 −0.18, pDC −0.10, $Fc\gamma R^{+}$ MPP3 +0.01, cMoP +0.14, basophil +0.23, GP +0.37, mGMP +0.39, cDC +0.62 and monocyte +0.65, a 3.9-fold range (1.87–1.99 $\log_2$ units within single mice). Spearman $\rho$ between mice, 0.98–0.99. In each mouse HSC < MPP2 < MPP4 < $Fc\gamma R^{-}$ MPP3 < $Fc\gamma R^{+}$ MPP3 < GP, and the monocyte is highest. WT Dre 1, which is not in the reference (Figure 7C), gives the same picture (9,396 cells; $\rho = 0.99$ with the mean of the three; range 1.94).

(G) Every module by population in the *Mx1*-Cre cohort: share of each module (rows) in each population (columns, in the order of (E)), mean of the three wild-type mice, as $\log_2$ relative to all wild-type cells; shade, color bar from −1.2 to +1.2. Outlined, M5. Range across the 19 populations: M0, 0.25; M1, 0.84; M2, 0.70; M3, 1.60; M4, 0.54; M5, 1.85 $\log_2$ units. M3 is highest in late erythroid cells (+1.10) and CFU-E (+0.53); M0, M1, M2 and M4 stay within ±0.53. In the GOLDILOX cohort the ranges across the 20 subtypes are 0.35, 0.90, 0.78, 2.66, 0.53 and 1.95, with M3 highest in RBC (+1.89) and EryP (+1.33).

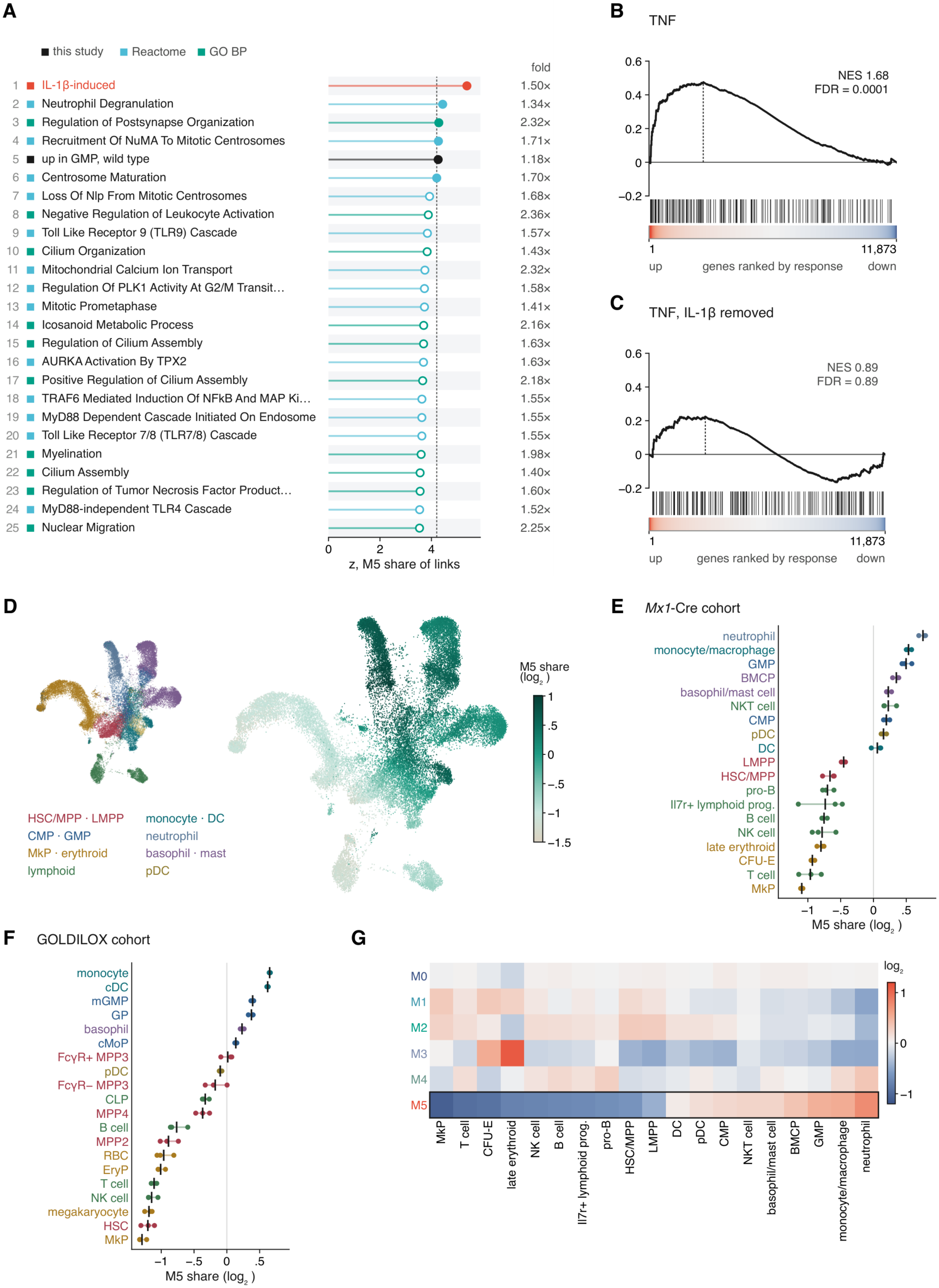


**Figure S11. The Transcriptome as a Two-by-Two Design, and the IL-1 Arm in Mouse, Related to Figure 6**

(A, B and D) RNA-seq of freshly sorted LSK and GMP cells (LSK WT 4, LSK KO 3, GMP WT 3, GMP KO 4 mice). 13,632 genes were fitted in DESeq2 with ~celltype + genotype + celltype:genotype, with LSK and wild type as reference levels, so the genotype term is KO − WT in LSK and KO − WT in GMP is the genotype plus the interaction term. A gene is called when its Benjamini–Hochberg-adjusted $P$ (q) is < 0.05; genes that DESeq2 filtered (padj NaN: 9 for cell state and genotype, 1,591 for the interaction) are counted as not called. The cell-state term calls 9,097 genes, the genotype term 204 and the interaction 48. The LSK and GMP RNA samples come from different animals of different sex, so the cell-state axis also carries sex; the genotype and interaction terms are within-cell-type contrasts and do not.

(A) Genotype effect (KO − WT in LSK) against cell-state effect (GMP − LSK), $\log_2$. Hexagons, gene density (log scale) over the central 0.4th–99.6th percentile of each axis (13,418 genes); margins, the density of each effect. Open circles, the 204 genes called by genotype; triangles, the 51 of them that fall beyond the axes, drawn on the frame. Median absolute effect, 1.33 for cell state against 0.17 for genotype (7.9-fold); interquartile range, 2.69 against 0.34.

(B) Volcano plot of the genotype term (13,623 genes with an adjusted $P$). Color, called genes, down (172) or up (32) in the knockout; dashed line, $q = 0.05$.

(C) Induction by IL-1 or TNF in cultured LSK (n = 2 mice per genotype; each mouse sequenced at rest and after each stimulus, so induction, $\log_2(\text{CPM} + 1)$ stimulated minus rest, is a within-mouse difference). Gene sets: induced by > 1 $\log_2$ and expressed above 5 $\log_2$ CPM after stimulation in wild type (WT-defined), in knockout (KO-defined) or in the genotype average (both-defined); IFN control, expressed Interferon α and γ hallmark genes outside the WT-defined set (170 genes). Tiles: median induction in wild type and knockout (color bar, $\log_2$). KO − WT, forest plot: point, the median of the per-gene paired difference; bar, its 95% interval; filled, two-sided Wilcoxon signed-rank $P < 0.05$ (P at right). KO − WT (95% bootstrap interval over genes, 4,000 resamples): IL-1, WT-defined −0.394 [−0.443, −0.358], KO-defined −0.158 [−0.291, −0.073], both-defined −0.350 [−0.399, −0.242], IFN control +0.087 [+0.030, +0.148]; TNF, WT-defined −0.276 [−0.422, −0.122], KO-defined −0.002 [−0.107, +0.092] ($P = 0.92$), both-defined −0.111 [−0.227, −0.036], IFN control +0.071 [+0.023, +0.120]. Knockout induction as a percentage of wild type (ratio of medians): IL-1 84%, 82% and 81%; TNF 90%, 97% and 96%. The intervals are over genes, with two mice per genotype. Both stimuli signal through NF-κB; the two arms are compared gene by gene in Figure S13.

(D) The 28 genotype-called genes with the largest |KO − WT| in LSK. Each gene’s KO − WT in LSK (genotype term) and in GMP (genotype + interaction term), $\log_2$ (color bar, −5 to +5). Outlined, the sign flips in GMP (8 genes); dot, interaction $q < 0.05$ (*3830403N18Rik*). 20 of the 28 keep their sign in GMP, as do 156 of all 204 called genes.

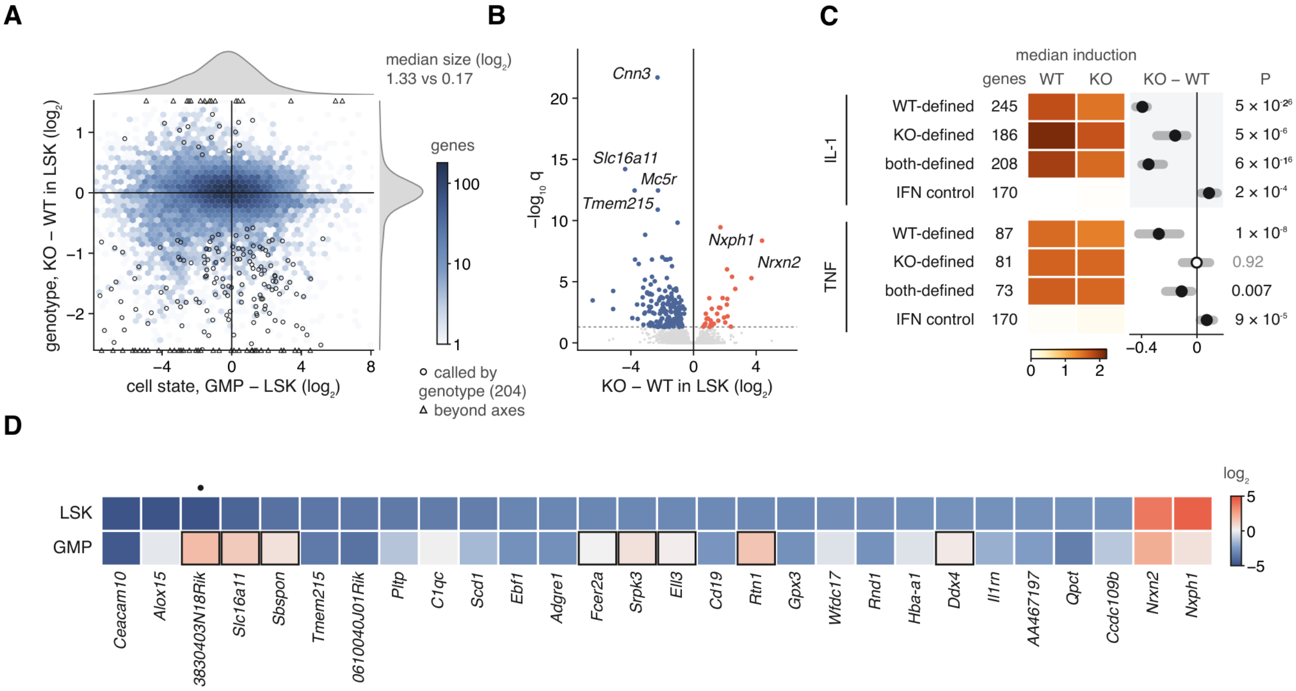


**Figure S12. IL-1β in Culture: GMP, Colony Formation and an Earlier Experiment with Interferon, Related to Figure 6**

(A) GMP (1,000 cells per culture) sorted and cultured in the same experiment as the HSC of Figures 6E and 6F, with or without IL-1β. % $FcγR^+$ $CD11b^+$ (myeloid) of live cells and live cells per culture at days 4 and 8. Symbols as in Figure 6E: points, cultures (n = 4 per arm); open grey, wild type; filled purple, *Stag2*-deficient; bars, means; lines join the means of one genotype. One wild-type IL-1β culture at day 8 yielded 9,266 live events (the other three, 114,943–154,190) and is omitted. % myeloid, without and with IL-1β: day 4, wild type 96.3 and 94.0, *Stag2*-deficient 89.6 and 93.5; day 8, 71.2 and 63.7 against 73.7 and 89.0. Live cells: day 4, $7.5 \times 10^4$ and $7.5 \times 10^4$ against $9.7 \times 10^4$ and $1.1 \times 10^5$; day 8, $1.3 \times 10^5$ and $2.0 \times 10^5$ against $1.7 \times 10^5$ and $3.0 \times 10^5$. Genotype × IL-1β interaction (ordinary least squares, t interval) on % myeloid: day 4, +6.2 percentage points [+2.4, +9.9], $P = 0.004$, opposite in sign to that of the HSC in Figure 6E; day 8, +22.8 [−5.8, +51.3], $P = 0.11$. On live cells ($log_2$): day 4, +0.18 [−0.24, +0.61], $P = 0.36$; day 8, +0.16 [−0.62, +0.95], $P = 0.66$.

(B) Colony assay of the same experiment: HSC in methylcellulose with or without IL-1β, four dishes per arm, day 10. Left to right: colonies per dish; cells per colony (the cells of the dish, counted by flow cytometry, divided by its colonies); % of colonies scored as GM; and the mean composition by colony type (GM, M, G, and E with GEMM). Colonies per dish, without and with IL-1β: wild type 43.0 and 50.3, *Stag2*-deficient 44.5 and 48.8. Cells per colony: 2,845 and 3,057 against 1,806 and 2,256 (genotype effect across both arms on $log_2$, −0.56 [−0.81, −0.30], $P = 0.0004$; ordinary least squares with IL-1β as a covariate). % GM: 56.0 and 79.1 against 39.0 and 45.2; every *Stag2*-deficient dish lies below every wild-type dish in both arms (exact rank-sum $P = 0.029$ each, the smallest value four against four allows). % G: 9.6 and 4.0 against 15.6 and 26.7 (genotype × IL-1β interaction, +16.7 percentage points [+7.1, +26.4], $P = 0.003$). n counts dishes.

(C) The earlier culture experiment. LT-HSC from wild-type and *Stag2*-deficient mice in liquid culture with or without IL-1β for 8 days. Total cells, % HSC, % LSK and % myeloid cells at days 0, 4 and 8, by flow cytometry. Grey open circles, wild type; purple filled circles, *Stag2*-deficient; dashed lines, control; solid lines, IL-1β. Points, means; n = 3. % myeloid on IL-1β at day 4, 45 (wild type) and 22 (*Stag2*-deficient), the lag of Figure 6E. Cell output on IL-1β at day 4 was $1.1 \times 10^5$ (wild type) and $2.6 \times 10^4$ (*Stag2*-deficient) in this experiment; the experiment of Figure 6F did not reproduce that difference.

(D) As in (C), with interferon in place of IL-1β (solid lines). The control arms are those of (C).

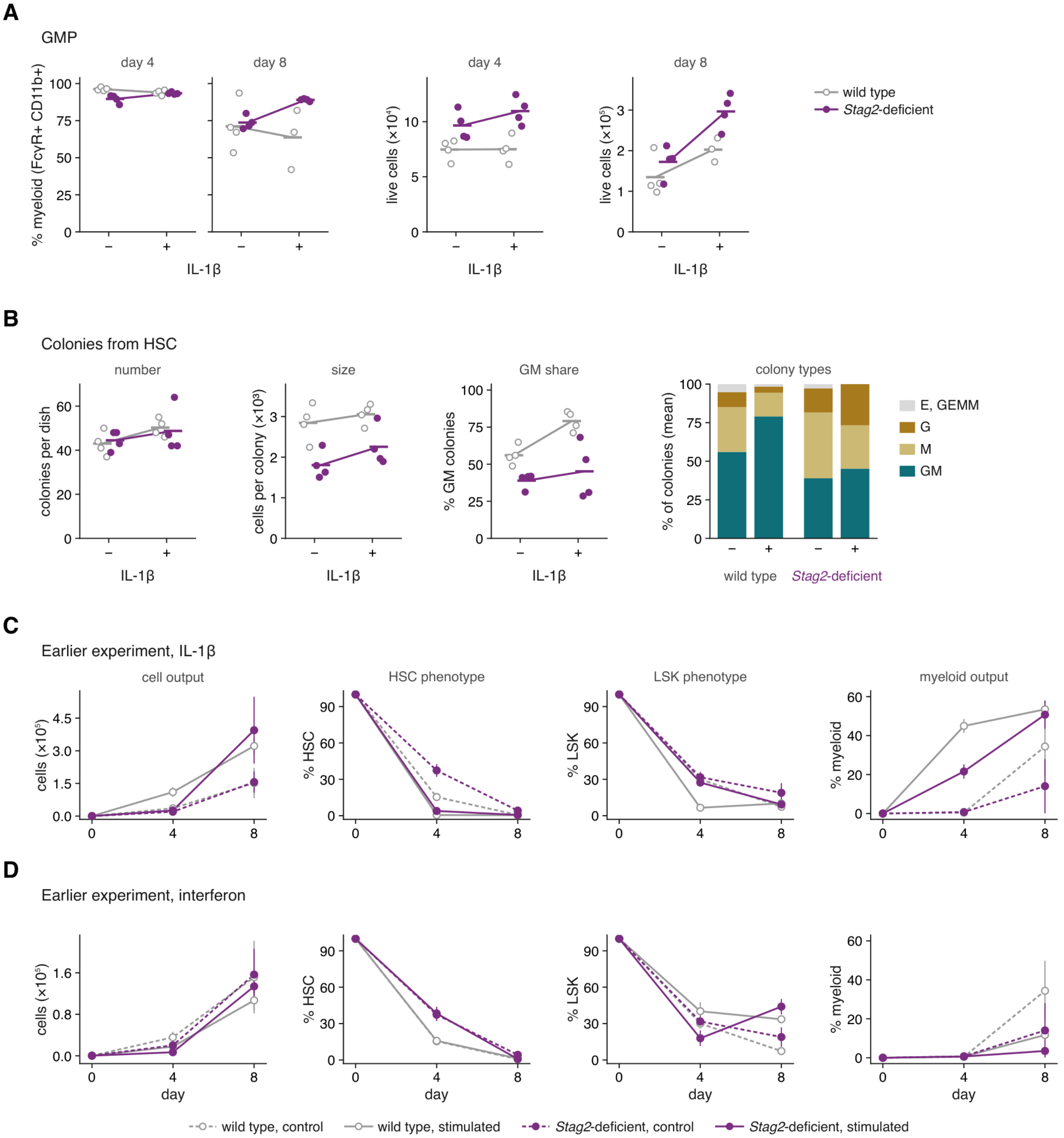


**Figure S13. The Blunting Is Specific to IL-1β, and the Defect Is Not in the Receptor, Related to Figure 6**

A blunted cytokine response is not by itself an IL-1 result: anything that lowers inflammatory tone looks the same. The stimulation RNA-seq addresses it because it is a within-animal $2 \times 2 \times 3$ design — wild type and knockout, two mice each, every mouse given vehicle, IL-1β and TNF. TNF is the matched control cytokine: the same mice, the same sorted LSK, the same NF-κB output, a different receptor. A difference of differences therefore cancels anything that moves both responses. Twelve libraries, 11,873 genes with mean $\log_2$ CPM > 1. Induction is each mouse’s cytokine library minus its own vehicle library; blunting is the knockout induction minus the wild-type induction; the IL-1-specific term is the IL-1β blunting minus the TNF blunting of the same genes. Medians carry 95% intervals from 20,000 bootstrap resamples of genes, and *P* values are Wilcoxon signed-rank tests over genes.

(A) The design. Rows, the four mice (grey, wild type; purple, knockout); columns, the three treatments. Open boxes, vehicle. The three quantities the figure uses are defined beneath.

(B) The wild-type response classes, from the two wild-type mice only, so the classes are defined without reference to genotype. Each point is a gene: wild-type IL-1β induction against wild-type TNF induction. **IL-1 only** (orange, 100 genes), IL-1β induction > 1 $\log_2$, TNF induction < 0.5 and an induced level above 5 $\log_2$ CPM; **shared** (teal, 147), both inductions > 1; **TNF only** (blue, 14), TNF induction > 1, IL-1β induction < 0.5 and an induced level above 5 $\log_2$ CPM. Grey, the remaining expressed genes.

(C) The same classes read in each mouse, so that $n = 2$ per genotype is visible rather than hidden inside a gene-level interval. Each point is the median induction of one mouse over the genes of that class; bars, the mean of the two mice. IL-1-only genes in the IL-1β arm: wild type 1.479 and 1.438, knockout 1.076 and 1.111 — the two genotypes do not overlap. TNF-only genes in the TNF arm: wild type 1.099 and 1.150, knockout 1.160 and 1.056 — they overlap completely. Shared genes, IL-1β arm: 2.367 and 2.391 against 2.196 and 2.093; TNF arm: 1.680 and 1.645 against 1.542 and 1.505.

(D) Blunting by class and by arm. Filled circles, the IL-1β arm; open diamonds, the TNF arm; bars, 95% intervals. IL-1-only genes: IL-1β −0.415 [−0.500, −0.375], $P = 2 \times 10^{-14}$; TNF −0.054 [−0.084, +0.023], $P = 0.67$; difference −0.405 [−0.546, −0.313], $P = 4 \times 10^{-14}$. Shared genes: IL-1β −0.274 [−0.407, −0.145]; TNF −0.255 [−0.400, −0.112]; difference +0.118 [−0.009, +0.208], $P = 0.22$ — the shared class is blunted in both arms. TNF-only genes: TNF −0.151 [−0.472, +0.092], $P = 0.12$; IL-1β +0.849 [+0.681, +1.023]; difference +0.936. The IL-1β blunting of the IL-1-only genes against the TNF blunting of the TNF-only genes, Mann–Whitney $P = 0.027$.

(E) The blunting is not a consequence of a higher starting point. Each point is one IL-1-only gene: its resting level in the knockout minus wild type against its IL-1β blunting. The class sits only +0.103 [+0.048, +0.185] higher at rest, but the two quantities are correlated (Spearman $\rho = -0.62$, $P = 6 \times 10^{-12}$). Shaded, the 47 genes whose resting level is unchanged (|knockout − wild type| < 0.2); the bar is their median blunting, −0.41.

(F) The test of (D) repeated inside those 47 genes. IL-1β −0.407 [−0.475, −0.314], $P = 6 \times 10^{-10}$; TNF −0.059 [−0.083, +0.029], $P = 0.78$; difference −0.373, $P = 3 \times 10^{-11}$. Markers as in (D). Restricting to genes that start at the same level leaves the effect unchanged, so it is not a ceiling artefact.

(G) The defect is not receptor dosage. Resting level, knockout minus wild type, for three receptor and proximal-signaling modules: IL-1 (*Il1r1*, *Il1rap*, *Il1r2*, *Myd88*, *Irak1–Irak4*, *Tollip*, *Tifab*, *Sigirr*; 11 of 12 above the expression floor) −0.074 [−0.362, +0.166]; TNF (*Tnfrsf1a*, *Tnfrsf1b*, *Tradd*, *Traf2*, *Traf5*, *Ripk1*, *Tnfaip3*, *Cflar*) +0.077 [−0.048, +0.168]; IFN (*Ifngr1*, *Ifngr2*, *Ifnar1*, *Ifnar2*, *Jak1*, *Jak2*, *Tyk2*, *Stat1*, *Stat2*, *Irf9*) +0.009 [−0.109, +0.288]. Grey, one point per gene; black, the module median with its 95% interval. Single genes move in both directions — *Il1rap* −0.41 and *Irak2* −0.40 against *Irak4* +0.43 and *Tifab* +0.52 (dark points) — and no module falls as a unit. The lesion is therefore downstream of the receptor, at the transcriptional layer the rest of the paper measures.

(H) Blunting by the M5 share of a gene’s enhancer links. The 238 IL-1-induced genes of Figures 5G and 6B, binned by the share of their enhancer links that fall in M5: no M5 link (113 genes), up to 0.2 (90) and above 0.2 (35). Filled circles and solid line, the IL-1β arm (−0.314, −0.407, −0.586); open diamonds and dashed line, the TNF arm (−0.111, −0.127, −0.291); bars, 95% intervals. M5 wiring tracks the **size** of the blunting in both arms ($\rho = -0.219$, $P = 7 \times 10^{-4}$ for IL-1β; $\rho = -0.152$, $P = 0.019$ for TNF) but not the difference between them ($\rho = -0.095$, $P = 0.14$). M5 marks which genes are most blunted; the specificity comes from the response class, not from the wiring.

(I) The fourteen leading genes of the resting-matched set of (F), ranked by IL-1β blunting minus TNF blunting. Filled circles, the IL-1β arm; open diamonds, the TNF arm; the connector is the IL-1-specific term.

(J) Median blunting of the 238 genes in each knockout–wild-type mouse pairing, IL-1β against TNF, the two joined within pairing. IL-1β is blunted more in four of four pairings.

(K) Distribution of the per-gene difference, IL-1β minus TNF. Median −0.22 $\log_2$; paired Wilcoxon over the same genes $P = 6 \times 10^{-9}$.

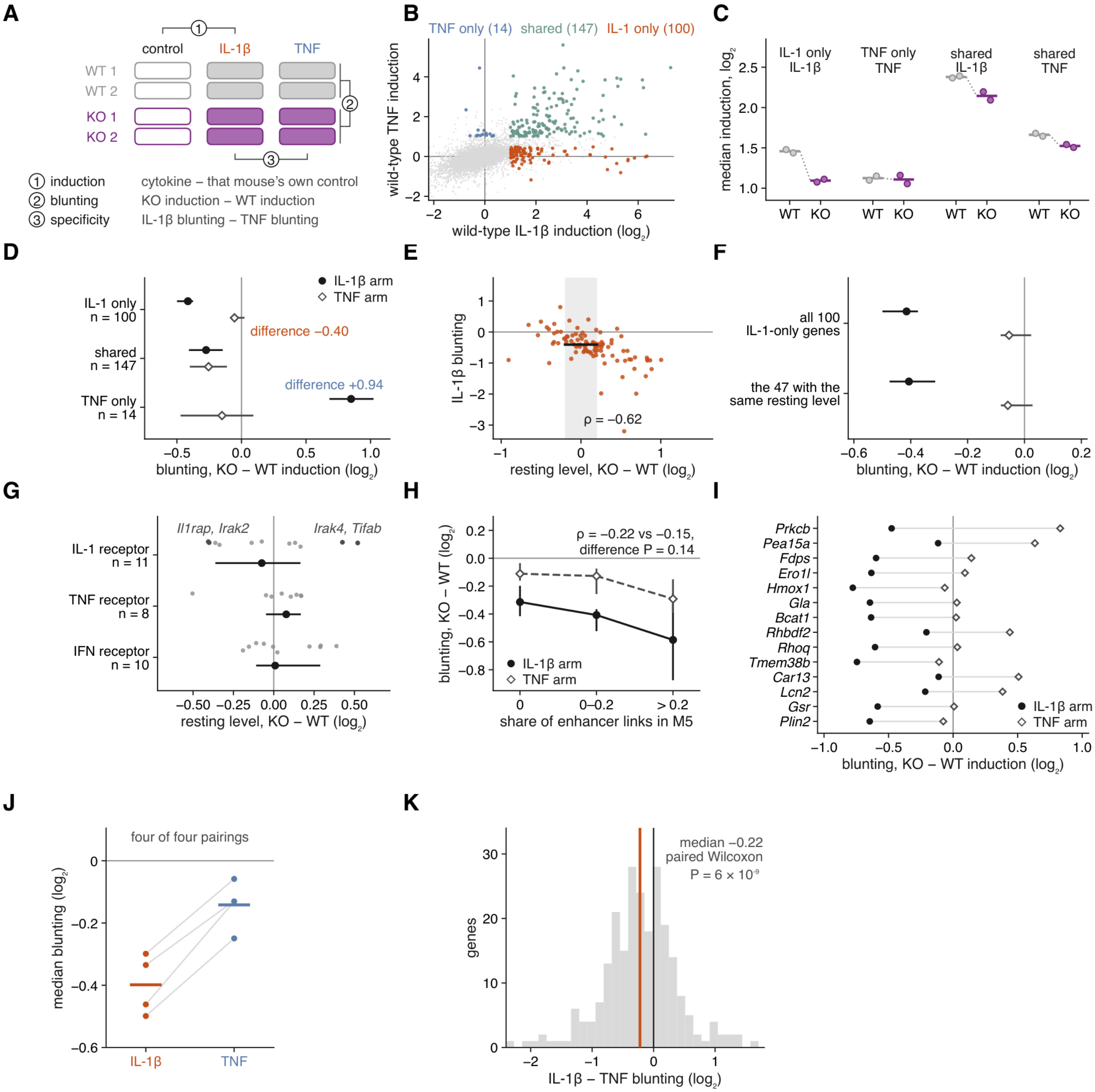


**Figure S14. *STAG2*-Mutant AML, Case by Case, Related to Figure 6**

BeatAML (aml_ohsu_2022): 671 cases with RNA-seq, 43 carrying a protein-altering *STAG2* mutation and 628 *STAG2* wild type. TCGA (laml_tcga_pan_can_atlas_2018): 173 cases, 5 mutant and 168 wild type. Expression is the cBioPortal median-referenced z score. Throughout, grey, *STAG2* wild type; purple, *STAG2* mutant (light purple where an area is filled). Cohen’s d is mutant minus wild type over the square root of the mean of the two group variances (unweighted; with 43 against 628 cases this differs from the sample-size-weighted pooled SD, which for *STAG2* itself gives −2.47 against −1.47 by this convention). Tests are two-sided Mann–Whitney U. Where d is drawn as color (I), the scale is fixed at ±1; elsewhere d is given as text or as a point.

(A) Every BeatAML case on the 26 IL-1/NF-κB genes in the hallmark matrix, z scored within the cohort and clipped at ±2.5. Genes are clustered on correlation (average linkage; dendrogram at left). Cases are clustered within each genotype; the top bar marks genotype. Right column: Cohen’s d per gene (mutant − wild type); bold, Benjamini–Hochberg $q < 0.05$ over the 26 genes: *IRAK2*, −0.68; *TNF*, −0.64; *TLR2*, −0.57; *IL18R1*, −0.49; *MYD88*, −0.49; *IL1A*, −0.46. No gene is higher in mutant cases at $q < 0.05$. *IL1RAP* and *IRAK3* are not in this matrix.

(B) Spearman correlation between the 26 genes across the 671 cases. Rows and columns are in the order of (A). Median off-diagonal $\rho = 0.29$; 87.7% of the 325 pairs are positive.

(C) Five-gene receptor score (mean z of *IL1RAP*, *IL18R1*, *IL1R1*, *IRAK3* and *NLRP3*), one point per case (open grey, wild type; filled purple, mutant). The violin shows the distribution, the horizontal bar the median and the vertical bar the interquartile range. Wild type, median −0.05 (IQR −0.44 to 0.30); mutant, −0.34 (−0.65 to −0.06); $d = -0.61$, $P = 2 \times 10^{-4}$.

(D) Leave-one-out analysis of the score in (C). Circles, Cohen’s d of the score without each gene (filled, $P < 0.05$); diamonds, d of that gene alone. Right, P of the score without the gene (grey, $P \geq 0.05$) and the gene’s median Spearman $\rho$ with the other four. Top row, all five genes ($d = -0.61$); bottom row, *IL1RAP* and *IL18R1* both removed: $d = -0.17$, $P = 0.41$. The five genes barely co-vary (median pairwise $\rho = 0.125$; *IL1RAP* with *IL18R1*, $\rho = -0.05$).

(E) Cohen’s d for the 850 genes of seven hallmark sets measured in BeatAML (Interferon α and γ response, Inflammatory response, TNF-α signaling via NF-κB, IL-6/JAK/STAT3, E2F targets, G2-M checkpoint; *STAG2* itself is excluded and marked). Dark, the 33 genes (3.9%) whose d is below *IL18R1*’s (−0.49). *IL1RAP* (dashed; $d = -0.84$) is not in this matrix. Its d comes from the receptor panel and is marked for position only.

(F) Cumulative fraction of the 43 mutant cases (purple) against each case’s percentile in the whole cohort, for *IL1RAP*, *IL18R1* and *STAG2*. Dashed, the curve expected if every mutant case were shifted by the mean mutant − wild-type difference (wild-type values plus the shift, ranked within the cohort). Dotted, no effect. Kolmogorov–Smirnov test of observed against shifted: *IL1RAP*, $P = 0.81$; *IL18R1*, $P = 0.67$; *STAG2*, $P = 1 \times 10^{-3}$. Against no effect: $P = 9 \times 10^{-5}$, 0.009 and $1 \times 10^{-12}$. For *IL1RAP*, 51% of mutant cases fall in the cohort’s bottom fifth, against 47% expected from the shift.

(G) Hallmark set scores per case in BeatAML, where the score is the mean z of the set’s genes. Grey, wild-type density (upper half); purple, mutant density (lower half); ticks, medians. Right: Cohen’s d and Bonferroni-adjusted *P* ($q = \mathrm{P} \times 7$) for BeatAML and for TCGA. Bold, $q < 0.05$. The lowest BeatAML q is 0.67 (Inflammatory response). In TCGA, IL-6/JAK/STAT3 reaches $q = 0.04$ ($d = -1.24$) on 5 mutant cases.

(H) Per-gene Cohen’s d in BeatAML (43 vs 628) against TCGA (5 vs 168), for the 848 hallmark genes measured in both cohorts. Hexagons show gene density on a log scale. Spearman $\rho = 0.28$. Dashed line, TCGA median d (−0.18); 60% of genes have $d < 0$ in TCGA. Filled points, *STAG2* and *IL18R1*. Open point, *IL1RAP* (from the receptor-panel tables, not in the matrix).

(I) Cohen’s d of the 14 receptor-panel genes in BeatAML and TCGA (color bar, ±1), sorted by the BeatAML value. Boxed, Bonferroni-adjusted *P* ($\mathrm{P} \times 14$) < 0.05: *IL1RAP*, *IL18R1* and *STAG2* in BeatAML; none in TCGA (lowest 0.09). In TCGA, *IL1RAP* has $d = -0.80$ ($P = 0.017$, adjusted 0.24) and *IL18R1* has $d = -0.59$ ($P = 0.25$). The sign agrees between cohorts for 8 of 14 genes; 11 of 14 are negative in TCGA.

(J) The 5 TCGA mutant cases, one row each, as percentiles within the 173-case cohort (color bar) for *STAG2*, *IL18R1*, *NLRP3* and the seven hallmark set scores. Rows are sorted by *STAG2*. One case (AB-2913) keeps *STAG2* expression (88th percentile). Three cases (AB-2964, AB-2972, AB-2913) lie at or below the 10.4th percentile on all three of the Inflammatory, TNF-α/NF-κB and IL-6/JAK/STAT3 sets. The other two lie at the 20th–61st percentiles.

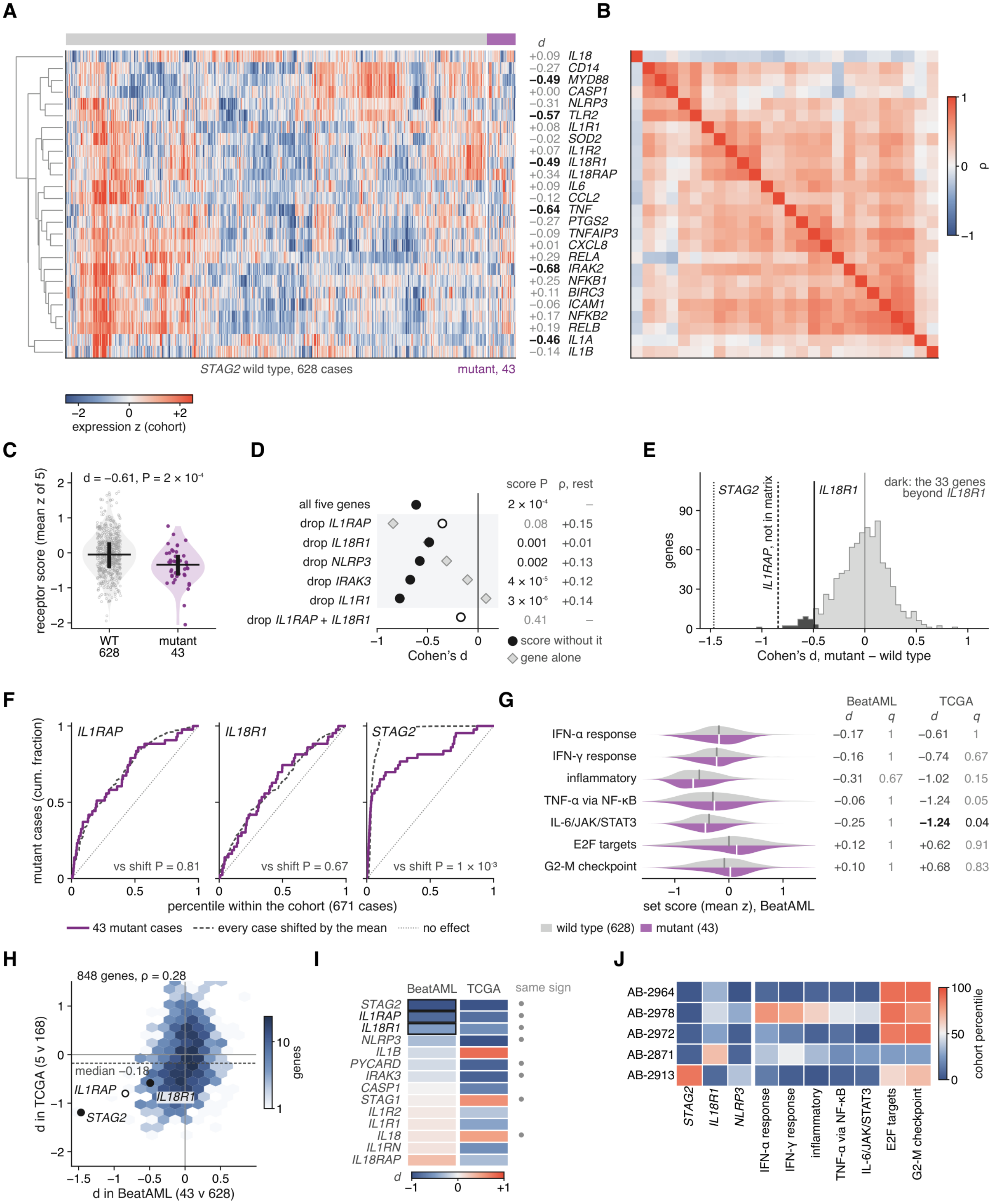


**Figure S15. GOLDILOX Data Quality and Agreement with the Bulk Knockout, Related to Figure 7**

GOLDILOX: eight male mice, two per group (WT Dre, WT Dre + Cre [WT D+C], GL Dre [*Stag2* deficient], GL Dre + Cre [GL D+C, restored]); scRNA-seq and scATAC-seq of lineage-depleted marrow. Mouse colors as in Figure 7; 1 and 2 under a colored group bar are the two mice of that group. The wild-type (WT) reference is WT Dre 2, WT D+C 1 and WT D+C 2 for chromatin and WT Dre 2 and WT D+C 2 for RNA (WT D+C 1 yielded 68 LSK and 120 GMP cells in scRNA-seq, D); WT Dre 1 lies on the knockout side in LSK (Figure 7C) and is not used as a reference. Enhancers are module enhancers carrying a bulk accessibility measurement.

(A and B) scRNA-seq (A, n = 97,427 cells) and scATAC-seq (B, n = 58,783 cells) embeddings colored by HemaScribe compartment (red, LSK; navy, GMP); chromatin labels were transferred from RNA by canonical correlation anchors. Grey, uncertain or non-hematopoietic. Cells per compartment, RNA and chromatin: LSK 13,021 and 10,956; GMP 15,966 and 9,108; MegE 13,743 and 5,286; baso/mast 21,977 and 7,328; mono/DC 11,487 and 4,069; lymphoid 14,080 and 6,220; pDC 5,873 and 2,743.

(C) Chromatin gene activity of 16 lineage markers in each transferred compartment. Color, mean gene activity as a z score across compartments; dot area, fraction of cells with any insertion in the gene. n = 2,743–10,956 cells per compartment.

(D) Cells per mouse in each assay, in total and in the LSK and GMP compartments (color bar, log scale). Totals 97,427 (scRNA) and 58,783 (scATAC) cells; WT D+C 1 gave 3,094 and 2,281, including 68 and 321 LSK cells; the other mice gave 11,673–16,320 and 5,423–9,847.

(E) *Stag2* RNA in LSK and GMP pseudobulk (counts per million) as a percentage of the WT RNA reference, WT Dre 2 and WT D+C 2 (color bar, log scale). Dre lowers it to 31%–64%; Dre followed by Cre returns it to 80%–83%.

(F) Chromatin library quality per mouse: insertions per cell, fraction of insertions in peaks and fraction at transcription start sites. Violins span the 1st–99th percentile of cells; line, median (insertions per cell 32,746–50,516; fraction in peaks 0.82–0.85; fraction at TSS 0.43–0.49). Cells per mouse as in (D).

(G) Per-enhancer accessibility change on *Stag2* deficiency (mean of GL Dre 1 and 2 minus the WT reference, LSK pseudobulk, $\log_2$) against the bulk *Mx1*-Cre knockout change in LSK ($\log_2$ fold change). Hexagons, log density; line, means of 12 equal-count bins of the bulk change; axes clipped at the 0.5th and 99.5th percentiles. Spearman $\rho = +0.26$, $P = 2.5 \times 10^{-228}$, n = 15,057 enhancers.

(H) As in (G) for genes, LSK: the 145 bulk knockout genes (adjusted $P < 0.05$) expressed in the WT reference ($\log_2$ CPM > 2). Red, raised by the bulk knockout (n = 40); blue, lowered (n = 105). Spearman $\rho = +0.80$, $P = 6.2 \times 10^{-33}$.

(I) Chromatin KO-axis position (Spearman $\rho$ between the mouse’s accessibility change from the WT reference and the bulk knockout change, as in Figure 7C) against the mouse’s *Stag2* deficit (1 − *Stag2* RNA as a fraction of WT, from E). Filled, LSK; open, GMP; bars, 95% confidence intervals from 200 bootstrap resamples of enhancers. Lines, least-squares fits through the origin to the two deficient mice (LSK, slope 0.42, dashed; GMP, 0.19, dotted). The restored mice sit at −0.074 and −0.070 in LSK, against 0.074 and 0.085 predicted by their deficit.

(J) Accessibility change of the deficient mice (mean of GL Dre 1 and 2) and the restored mice (mean of GL D+C 1 and 2), each against the WT reference, correlated with the bulk knockout change in each compartment (bulk LSK for LSK and MegE; bulk GMP for GMP, baso/mast and mono/DC). Point, Spearman $\rho$; bar, 95% confidence interval from 1,000 bootstrap resamples of enhancers; filled, interval excludes 0. Deficient (red) above, restored (amber) below in each row. n = 15,057 (LSK), 14,701 (MegE), 8,437 (GMP), 8,256 (baso/mast) and 8,366 (mono/DC) enhancers.

(K) Chromatin against transcriptome KO-axis position, one point per mouse and compartment (n = 16; filled, LSK; open, GMP). Spearman $\rho = +0.84$, $P = 4.4 \times 10^{-5}$.

(L) Bulk-responsive enhancers in 40 equal-count bins ordered by the bulk knockout accessibility change (top, most opened); color, each mouse’s $\log_2$ change from the WT reference mice other than itself, after median-centring each mouse so that a library-wide offset cannot shift it. LSK, n = 12,170; GMP, n = 6,776 enhancers above the 20th percentile of WT accessibility. In LSK the deficient mice change by +0.14 and +0.18 in the four most-opened bins and by −0.20 and −0.33 in the four most-closed bins.

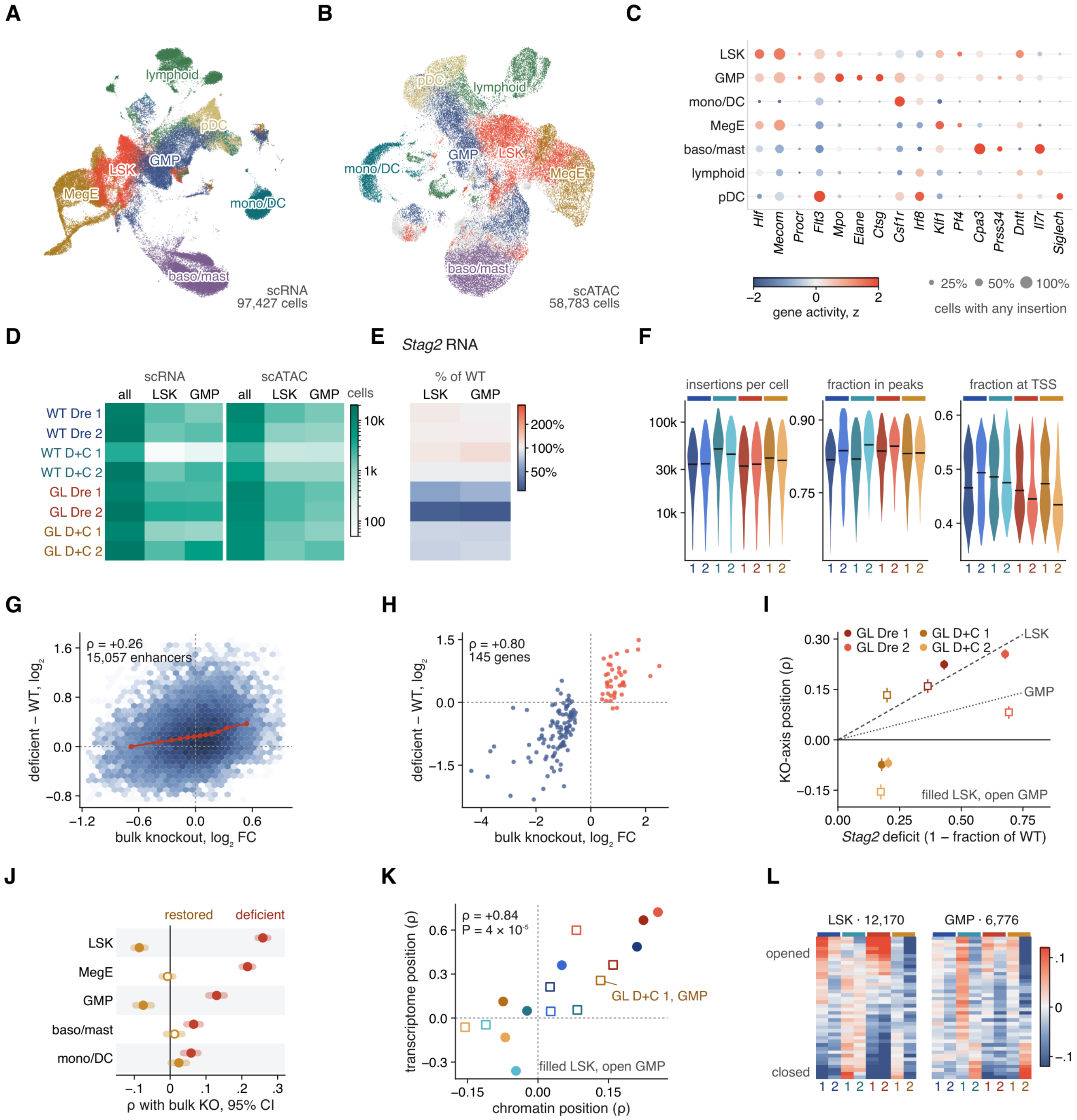


**Figure S16. Restoration within Matched Cell States, Every Bulk Layer and the Controls, Related to Figure 7**

Conventions as in Figure S15: mouse colors as in Figure 7; 1 and 2 under a group bar are the two mice of the group; the WT reference is WT Dre 2, WT D+C 1 and WT D+C 2 (chromatin) and WT Dre 2 and WT D+C 2 (RNA). WT Dre 1 enters only where a column or row says so. In every bubble matrix, bubble area gives magnitude and color gives sign, and a grey circle gives the spread of the three WT reference mice in that row; a bubble larger than its circle exceeds WT variation (a descriptive reference, not a test).

(A) Fraction of the deficiency kept by each restored mouse within matched cell states, (restored − WT)/(deficient − WT), computed from the within-state components for chromatin (Figure 7F) and, in the same way, for the transcriptome, under the pooled WT reference, each single WT reference mouse, and the same recombinase arm (restored against WT D+C, deficient against WT Dre 1 and 2; the only column that uses WT Dre 1). Color bar, −1 to 1 (0, reset; 1, kept). Dash, WT

D+C 1 is not an RNA reference. GL D+C 1 GMP keeps 0.72 of its chromatin shift (0.65–0.77 across single WT mice; 0.79 same arm) and 0.24 of its RNA shift (0.18–0.29; 0.37).

(B) Per-cell transcriptome KO score of GMP cells, each cell referenced to the WT mean of its own HemaScribe subtype, in WT standard deviations (kernel densities). Grey, WT reference (n = 4,024 cells); red, deficient (GL Dre 1 and 2, n = 5,178); GL D+C 1 (n = 802) and GL D+C 2 (n = 4,633). Dashed and dotted, maximum-likelihood fits to GL D+C 1 of a WT-plus-deficient mixture ($\pi = 0.29$) and of a uniformly shifted WT ($\Delta = +0.175$).

(C) Difference in log-likelihood between the mixture and the uniform-shift model (positive favors a mixture), per view (LSK and GMP, subtype-adjusted; mGMP, cMoP and GP subtypes) and mouse (top to bottom in each row: GL Dre 1, GL D+C 1, GL D+C 2), on a symmetric-log axis (linear between −10 and +10). Point, the difference; bar, 95% confidence interval from 200 bootstrap resamples of cells; filled, the interval excludes 0. GL D+C 1: GMP +13.2 (95% CI +3.1 to +27.3; n = 802 cells), cMoP +18.8 (+7.3 to +34.2; n = 315). GL Dre 1, which carries a partial deletion, is the positive control; GL D+C 2 is fitted far better by a shift (GMP −1,640). The test identifies a differing minority of cells, not its origin.

(D) Chromatin KO-axis position in every compartment of every mouse, each mouse against the WT reference mice other than itself (compartment pseudobulk). Color scale as in Figure 7D; grey circle, WT spread. GL D+C 1 is highest in GMP (+0.11; WT reference −0.06 to +0.05) and sits at −0.07 in LSK.

(E) Tn5 insertions around 10,289 CTCF motif occurrences within CTCF ChIP peaks, GOLDILOX LSK and GMP, strand-oriented, 10-bp bins smoothed over three bins and divided by the mean beyond ±300 bp. Grey, range of the WT reference mice; lines, the four GL mice. Insertions within ±20 bp relative to the flanks: GL mice 11.9–12.5 (LSK) and 11.7–12.1 (GMP); WT reference 10.1–11.8 and 10.3–11.3. Deficient and restored mice do not differ.

(F) Insertions at 33,541 CTCF peaks relative to insertions at enhancers, $\log_2$, each mouse against the WT reference mice other than itself (color bar, ±0.3). Seven of eight GL values lie within the WT reference range; GL Dre 2 GMP is −0.075 against −0.051 to +0.073.

(G) The two WT recombinase arms against the deficiency, for eight readouts: KO-axis position from enhancer accessibility (n = 28,719 LSK and 28,526 GMP enhancers) and from RNA (n = 108 LSK and 327 GMP bulk knockout genes), and the within-state shift of the 3-layer and 2-layer gain classes (Figure 7G). Columns: the deficiency against its own arm (GL Dre − WT Dre), the difference between the WT arms (WT Dre − WT D+C), and their ratio, with WT Dre 2 as the Dre-arm wild type; last column, the ratio with WT Dre 1 and 2 as the Dre arm. Color, value scaled to ±0.5 (first two columns; upper color bar) or ±1.5 (ratios; lower color bar). Every arm difference points in the knockout direction; for the gain classes it is 0.82–1.46 times the deficiency, for the LSK RNA axis 0.52 times.

(H) Chromatin KO-axis position of each GL mouse (color bar, ±0.3) under four references: pooled WT, WT Dre 2 alone, WT D+C 1 and 2, and WT Dre 1 and 2 (the only reference containing WT Dre 1). n as in (G). The deficient mice stay at $\rho \geq +0.07$ under every reference.

(I) Spearman $\rho$ between each mouse’s accessibility change and the bulk knockout change, against its partial correlation given WT accessibility and GC content; one point per mouse and compartment (n = 16; filled, LSK; open, GMP); dashed line, identity. Shuffling the bulk values within accessibility (10) × GC (5) bins, 200 permutations, gives a null standard deviation of 0.0045–0.0063. Spearman correlation between $\rho$ and partial $\rho$, 0.93.

(J) Deficiency (mean of GL Dre 1 and 2, LSK, $\log_2$) at all 595 2-layer-only gain enhancers, at the 2-layer-only enhancers matched one-to-one to the 209 3-layer gain enhancers on bulk accessibility and H3K27ac change (bulk accessibility 0.560 against 0.548; H3K27ac 0.852 against 0.850), and at the 209 (left: open circle, all 2-layer-only; grey circle, matched 2-layer; diamond, 3-layer). Right, 3-layer minus matched 2-layer (point) with the 95% confidence interval from 2,000 bootstrap resamples of pairs (bar; open, the interval includes 0). Against the pooled WT reference, +0.033 (−0.069 to +0.141); against WT Dre 1 and 2, −0.036 (−0.098 to +0.026). The three-layer elements of Figure 7G therefore move with the deficiency as much as two-layer elements of the same bulk effect size.

(K) An intronic *Arap1* enhancer (mm10 chr7:101,389,316–101,390,102), the 3-layer activation element with the largest GOLDILOX deficiency effect, shown for illustration only. Bulk LSK accessibility and H3K27ac (mean of three replicates), grey fill, wild type; purple line, knockout; CpG methylation as points at covered CpGs only (open grey, wild type; filled purple, knockout). Below, GOLDILOX LSK pseudobulk insertions per million LSK insertions in 50-bp bins for every mouse, on one scale. In the shaded window: bulk accessibility knockout/WT 2.88, H3K27ac 1.51, CpG methylation 0.83 to 0.48 (18 covered CpGs); GOLDILOX insertions relative to the WT reference mean, GL Dre 1 and 2, 2.59 and 3.36; WT Dre 1 and 2, 2.21 and 1.80; WT D+C 1 and 2, 0.43 and 0.76; GL D+C 1 and 2, 0.70 and 0.49. The two recombinase arms differ at this element as in (G).

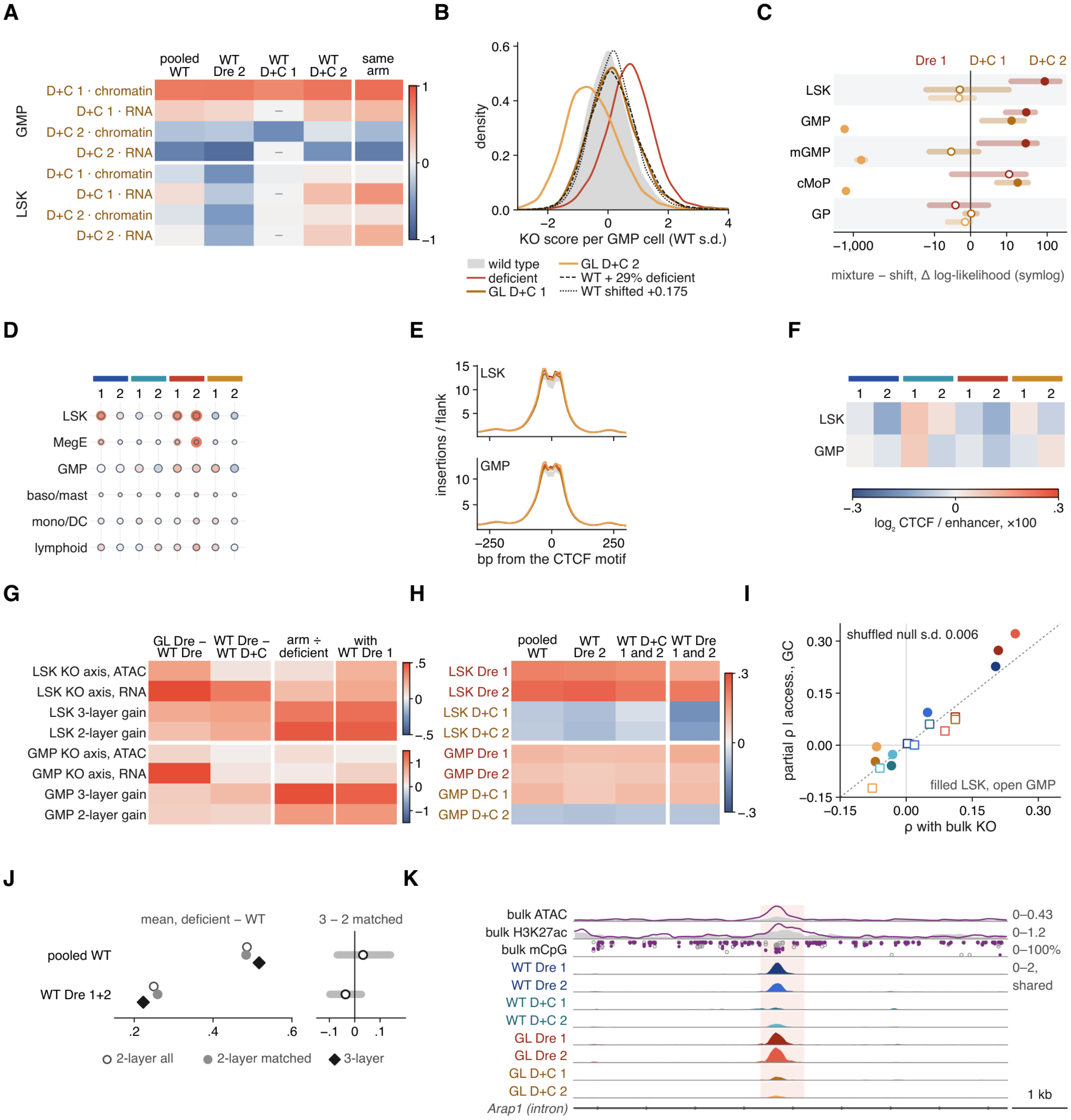
